# Beyond firing rate: stable and flexible organization of neuronal communities across the mouse brain

**DOI:** 10.64898/2026.12.22.775879

**Authors:** Caroline L. Alves, Joeri Bordes, Amirali Kalbasi, Njiva Andrianarivelo, Camilla Bellone

**Author notes:** Contributing authors. These authors jointly supervised this work (Njiva Andrianarivelo, Camilla Bellone).

## Abstract

How the brain keeps a stable functional organization while staying flexible to behavioural demands is unclear. Beyond what neurons are and encode, they can be grouped by the partners they fire with. We introduce temporal multiplex tracking to follow these functional communities over time, separately from firing-rate changes, in 942 electrophysiology sessions, mainly from mice. Communities were distinct from response tuning and shaped, but not defined, by anatomy, synaptic wiring and cell type. They partly persisted but drifted over tens of minutes. Communities reorganized reproducibly with running across brain regions, beyond changes in firing rate. Neurons differed in how firmly they kept their partners, and the most stable neurons carried the strongest behaviour-related signals. Within sessions, neurons that switched communities shifted their responses specifically towards their new community. Neuronal populations thus combine a stable core with a flexible periphery, which may let them stay organized while regrouping with behaviour.

---

Adaptive behaviour requires the brain to flexibly adjust its neural activity to changing behavioural states while maintaining stable representations of the world. Arousal, locomotion and task engagement change activity throughout the brain [1–6], and the responses of single neurons drift over minutes to days [7, 8]. Brain function, however, also depends on how neurons coordinate their activity. Groups of strongly coupled neurons, called assemblies or functional ensembles, are a long-standing candidate unit of neural computation [9, 10]. How such ensembles remain stable enough to support reliable computation, yet flexible enough to adapt to behavioural demands, remains to be fully understood.

To address this problem, four questions need to be answered. The first question concerns the temporal stability of neuronal ensembles. Although individual neurons exhibit stable coupling to the surrounding population in sensory cortex [11] and ensembles retain a stable core over weeks [12], how ensemble membership evolves over minutes within a single session remains unclear. Understanding these shorter-term dynamics may reveal how long-term stability is maintained despite ongoing changes in neuronal activity. Second, do neuronal ensembles reorganize in response to changes in behavioural state independently of changes in neuronal firing rate? Previous work has shown that locomotion alters the functional association of individual cortical neurons with distributed networks [13]. However, whether this reorganization is reproducible and represents a general property of neuronal ensembles across brain regions remains unclear. The third question concerns the contribution of individual neurons to ensemble stability and flexibility. Are these properties uniformly distributed across neurons, or does ensemble organization rely on a stable core of neurons surrounded by a more dynamic population? Finally, a fundamental question is how changes in ensemble composition relate to the information encoded by neuronal populations. Although assembly flexibility has been associated with memory in humans [14], it remains unclear whether ensembles preserve their functional properties despite changes in neuronal composition, and whether individual neurons alter their coding properties as they become functionally associated with different ensembles.

Answering these questions requires grouping neurons by their relationships. Neurons are usually grouped by their individual properties, so two neurons with similar average responses to the same stimulus can share a cluster even if their trial-to-trial fluctuations are independent. Complex networks [15–19] instead describe neurons as nodes whose links reflect correlated trial-to-trial fluctuations in spike counts beyond the neurons’ average responses [10], and community detection finds groups of neurons that are more strongly coupled within the group than across groups [20–22], as in studies of brain networks [23–26]. We refer to the functional ensembles found in this way as communities. Following communities over time [27] raises three difficulties: nearby neurons are more correlated, so the fixed positions of neurons along a probe can inflate apparent stability unless spatial organization is separated from functional relationships [28]; some algorithms reproduce their own groups poorly [22]; and changes in firing rate alter spike-count correlations even when input correlations are constant [29].

Here we address these questions in large-scale recordings, using running as the behavioural variable. We introduce temporal multiplex tracking, a framework for following neuronal communities over time. It fits communities independently in each recording window with the multiplex Leiden method [27, 30], controls for recording geometry and firing-rate changes, and validates partner changes in held-out spikes. To track communities when recordings are short or contain few neurons, we also developed a learned detector, a self-supervised graph encoder pretrained across mice without behavioural information, which transfers to unseen animals. We analysed 942 electrophysiology sessions from 14 public datasets, mostly from mice but also from macaques and humans (330 mice, two macaques and 21 human participants in two cohorts; Extended Data Table 1). The discovery dataset, in which the analyses were developed before being repeated in held-out mice and other datasets, comprised 99 sessions from 52 head-fixed mice that were free to run on a wheel while performing a visual change-detection task (Allen Brain Observatory Visual Behavior Neuropixels [33]). We show that communities form a level of organization distinct from response tuning, partly anchored in anatomy, synaptic wiring and cell type, and that they drift over tens of minutes. Running regroups neurons across the mouse brain beyond changes in firing rate, into a pattern that recurs within a session. Neurons differ reliably in the stability of their partnerships, the most stable carrying the strongest behaviour-related signals, and neurons that change communities shift their task responses towards those of the community they join.

## Results

### Experimental design

In the discovery dataset (Allen Visual Behavior Neuropixels [33]; Allen task in the figures), head-fixed mice free to run on a wheel performed a visual change-detection task: natural images were flashed (250 ms on, 500 ms grey) and mice licked for a water reward when the image changed. The same image sequence was then replayed passively, without rewards (Extended Data Fig. 2a). Consecutive task windows contain different image sequences, and each task window has a replay window with the identical sequence (task window 1 and replay window 1, and so on). Neuropixels probes recorded simultaneously from visual cortex, hippocampus, thalamus and midbrain, and running speed was measured throughout task and replay. We divided the task and the replay each into nine consecutive windows of 480 image presentations (about 6 min) and analysed every window separately; task and replay were never pooled, and analyses used both unless stated otherwise. Within a window, we used the spike counts after each image presentation (seven 100-ms bins) and, for every pair of simultaneously recorded neurons, measured how their counts fluctuate together across all presentations of the window, beyond their responses to the image and the activity shared by the whole population (Methods). We then found communities, groups of neurons more strongly coupled to each other than to the rest, with multiplex Leiden [27, 30, 31] (Extended Data Fig. 1a). Coupling was measured separately in three consecutive thirds of each window, giving three layers, and multiplex Leiden found one partition per window across these layers. Communities were identified across all recorded neurons together, not within each region separately; brain region was not an input, so neurons from different regions could share a community. Doing this in consecutive windows shows which neurons keep their partners and which change them. We measured community agreement between two windows as excess adjusted mutual information (AMI) [32], the AMI beyond what the position of the neurons on the probes predicts (Extended Data Fig. 1b). To test the effect of running, we related the difference in running speed between two windows to their community agreement, accounting for the time between them, for task versus replay and for firing-rate changes; a second analysis, in mice passively viewing natural images (Allen Visual Coding), compared presentations during running with still presentations just before and after it. We then applied the same approach, temporal multiplex tracking, to 13 further electrophysiology datasets and four calcium-imaging datasets, each chosen to test a specific question (Extended Data Table 1).

### Functional communities are distinct from neuronal tuning and are shaped, but not defined, by cell type

We first asked whether communities differ from groups of neurons with similar responses. In each window, we clustered the same neurons by their response profiles with *k*-means, with as many clusters as communities (Fig. 1b,c). Communities agreed far more with the communities of an adjacent window than with the response clusters of the same window (excess AMI 0.33 versus 0.06; all 52 mice; P *<* 0.001; Fig. 1e), and 66% of neuron pairs that shared a response cluster belonged to different communities (Fig. 1d,i). Communities changed with running about twice as much as response clusters (2.1% versus 0.9% of mean agreement per standard deviation of running; 40 of 52 mice; P *<* 0.001; Fig. 1f), and they were aligned with brain area and depth, whereas response clusters were aligned with the preferred image (Fig. 1g).

**Fig. 1.**
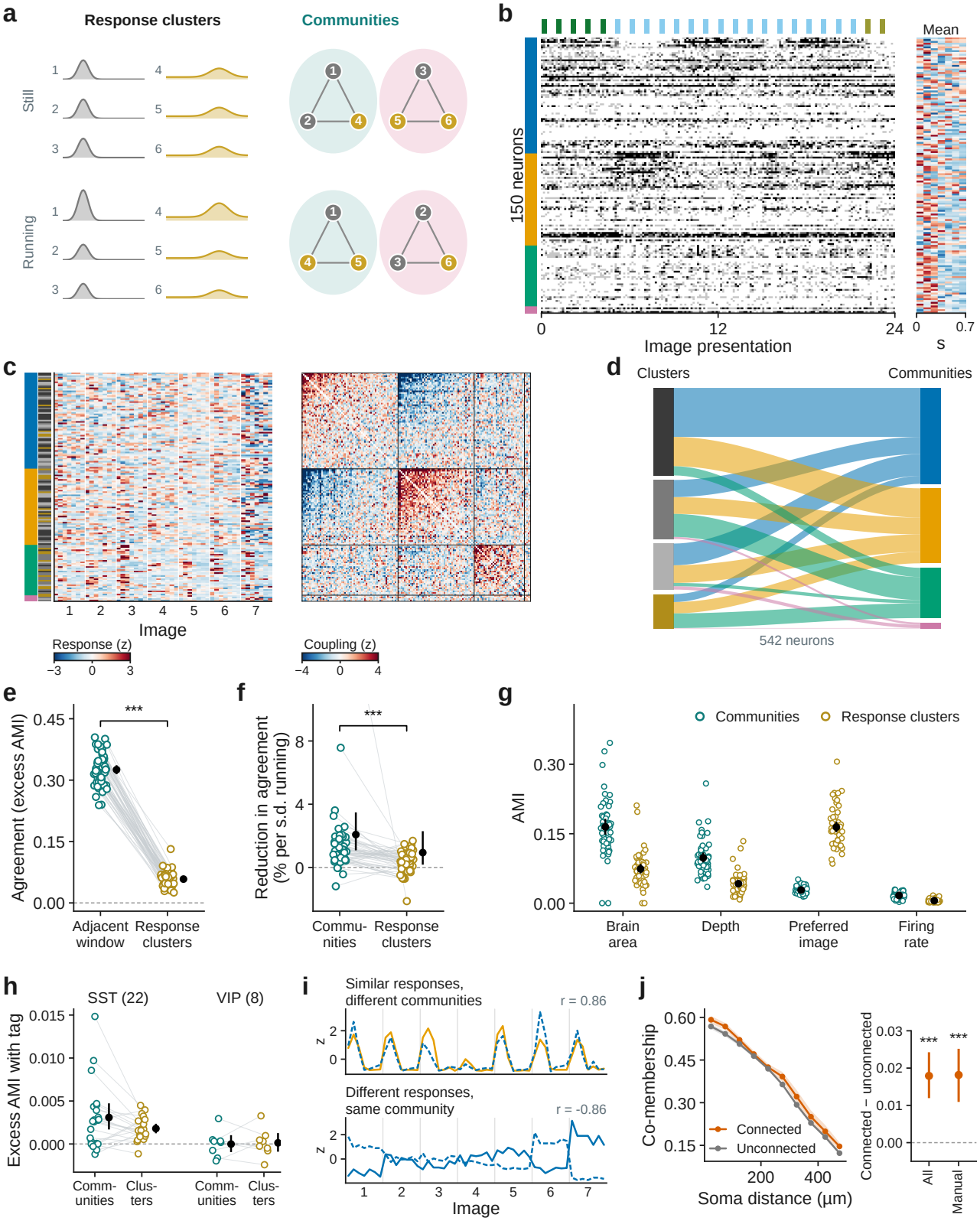
Functional communities are distinct from neuronal tuning and are shaped, but not defined, by cell type. **a,** Response clusters group neurons whose responses look alike (grey, early; gold, late); communities group neurons that fire together (shaded). Running can leave response-cluster membership unchanged but change which neurons fire together. **b,** Representative recording from one session of one mouse (also used in **c**, **d** and **i**): spike rasters, image presentations and mean responses of the same neurons. **c,** Response profiles and coupling of the same neurons, ordered by community. **d,** Overlap of response clusters and communities in one window. **e,** Agreement (excess AMI) of each window’s communities with those of the adjacent window and with the response clusters of the same window. **f,** Reduction in agreement per standard deviation of running difference, relative to each grouping’s mean agreement (four mice outside the axis). **g,** AMI between each grouping and brain area, cortical depth, preferred image and firing rate. **h,** Excess AMI between each grouping and the optotag of SST (22 mice) and VIP neurons (8 mice). **i,** Example neurons with similar responses in different communities, and with different responses in the same community. **j,** MICrONS (one mouse; 30,542 connected among 2.5 million pairs): fraction of windows in which connected and unconnected pairs share a community, by soma distance (left), and the excess for connected pairs beyond distance and tuning similarity, for all pairs and manually coregistered pairs (right). Error bars, 95% bootstrap CIs over presynaptic neurons; ***, bootstrap *P* < 0.001 within this mouse. **b–i,** 99 sessions from 52 mice. In **e**–**h**, points, mice; lines, pairs from the same mouse; black, means and 95% mouse-bootstrap CIs; two-sided sign-flip tests: \*\*\**P* < 0.001. AMI, adjusted mutual information; CI, confidence interval.

We next asked whether communities simply reflect cell types. We used three kinds of recordings in which cell type was known, and found that cell type shaped communities without defining them. First, in discovery mice in which SST or VIP interneurons could be identified by light (optotagging), communities did not isolate single cell types: no grouping method separated a single tagged interneuron type from all other neurons (Fig. 1h). Within this mixture, neurons of the same type preferred each other as partners: two tagged SST neurons shared a community more often than a tagged neuron and an untagged neighbour at the same depth (16 of 21 mice; Holm-adjusted P = 0.006), and, in an exploratory analysis, narrow-spiking (putative fast-spiking) units shared communities with each other and acted as hubs within them (43–52 of 52 mice; P *<* 0.001; Extended Data Fig. 3 and Supplementary Note 11). Second, because optotagging labels only one interneuron type per mouse, we used two-photon recordings of mouse visual cortex in which every interneuron was assigned a transcriptomic subclass [34]. There, interneurons of the same subclass shared communities more often than expected from their depth and position (pooled over subclasses, all four mice; individually significant for Pvalb; Extended Data Fig. 3f). Cell type was related more consistently to the role of a neuron within its community: Pvalb, Sst, Lamp5 and Sncg neurons, but not Vip neurons, were hubs (Extended Data Fig. 3g and Supplementary Notes 13, 14 and 30). Third, in two further imaging datasets with cell identity, the alignment with subclass was not detected in barrel cortex, where few neurons had a decoded type [35], and communities did not follow the morphological type of neurons in the MICrONS dataset (Supplementary Note 30). Alignment with cell type was therefore clearest where many neurons had a known transcriptomic subclass.

We then asked whether neurons that are synaptically connected also tend to fire together as a community. We used the MICrONS dataset, in which cortical neurons were imaged in vivo and then reconstructed by electron microscopy, so that their direct synaptic connections are known [36, 37]. For each presynaptic neuron, we compared the neurons it contacted with those it did not, accounting for distance and similarity of tuning [38]. Connected pairs shared a community more often than unconnected pairs (fraction of windows in which both neurons were in the same community, +0.018, 95% confidence interval (CI) 0.012–0.024; P *<* 0.001; Fig. 1j). Because unconnected pairs can still interact through indirect connections or shared input, this comparison is conservative. Together, these findings suggest that neuronal communities are shaped by both cell identity and synaptic connectivity, while retaining a functional organization that extends beyond these properties.

### Neuronal communities maintain part of their organization while progressively reorganizing over time

We next asked whether the composition of communities is stable over time. In the discovery dataset, we compared communities in an early and a later task block of 480 image presentations, and in the passive replay of the later block’s images in the same order (Fig. 2a). Communities during replay agreed with those of the task block whose images were replayed in all 52 mice (excess AMI 0.121, 95% CI 0.112–0.130), but less than the two task blocks agreed with each other (Fig. 2b–d; Extended Data Fig. 2). To separate the change of context from elapsed time, we divided task and replay into nine windows each, matched in images (Fig. 2e). The last task window and the first replay window, 36 min apart, agreed more than the first and last task windows, 50 min apart (difference 0.062, 0.042–0.082; Fig. 2e), although they also crossed the change of context; because the intervals were not matched, this comparison is conservative. Agreement declined with temporal separation (−0.063 per log-minute; all 52 mice), and the transition to replay added a smaller reduction (−0.021; Fig. 2f). Showing the same images in the same order contributed little to agreement: a task window agreed with the replay of its own image sequence only 0.001–0.004 more than with neighbouring replay windows, whereas the transition to replay lowered agreement by 0.023 even with identical images (in held-out mice −0.020, not significant; Supplementary Fig. 16 and Supplementary Note 36). This drift exceeded estimation noise: interleaved halves of one window agreed at 0.350, and halves of different windows at 0.227 (Fig. 2g).

**Fig. 2.**
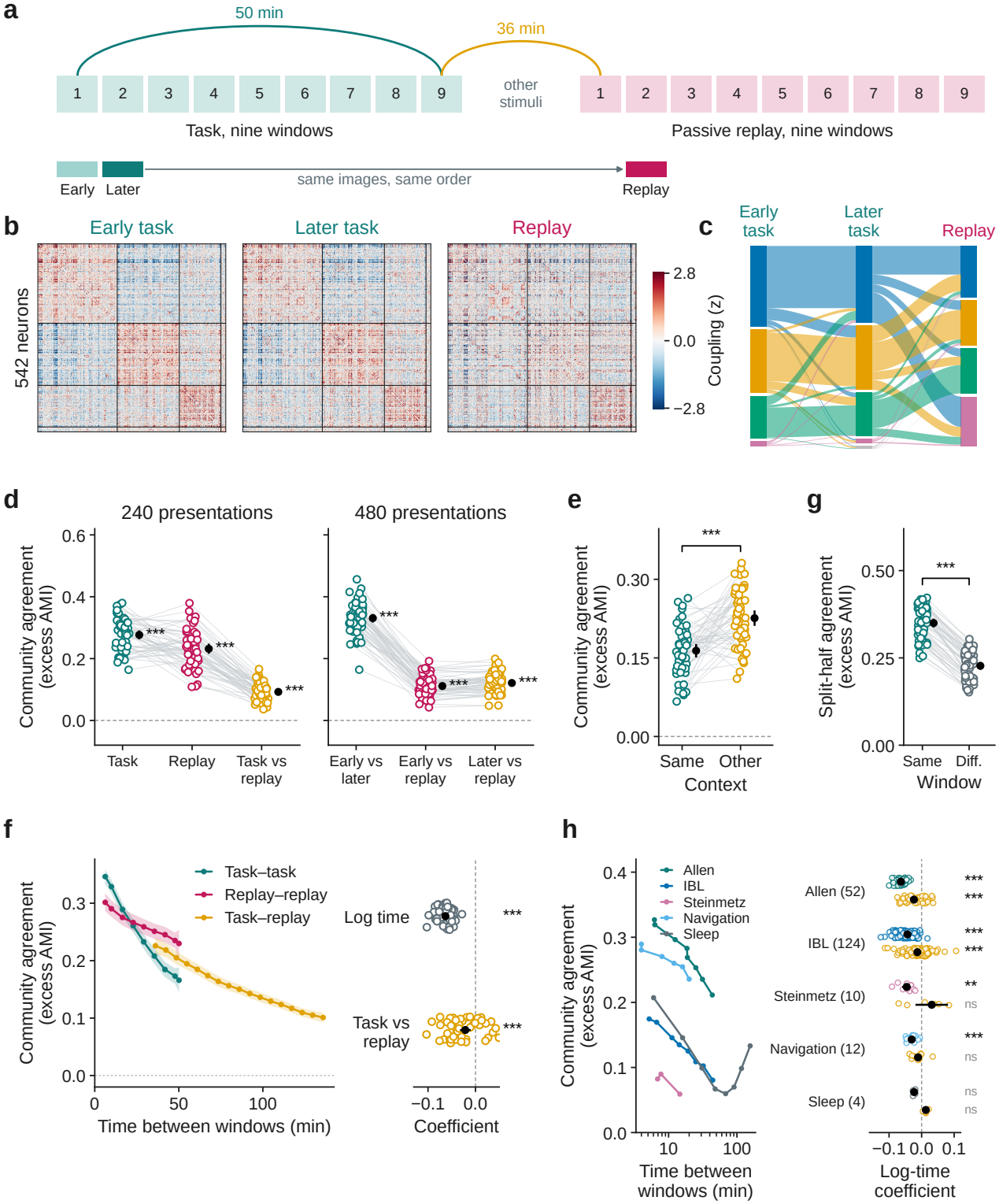
Neuronal communities maintain part of their organization while progressively reorganizing over time. **a,** Allen Visual Behavior design: an early and a later task block of 480 image presentations, and passive replay of the later block’s images in the same order. **b,** Image-adjusted coupling in the early task, later task and passive replay of one session, with neurons in a fixed order (communities of the early task). **c,** Community membership of individual neurons in the three blocks of the same session. **d,** Community agreement (excess AMI) within the later task block, within replay, across task and replay, and between the early block and the later block or replay. **e,** Agreement between the first and last task windows (same context, median 50 min apart) and between the last task and first replay windows (different context, median 36 min apart). **f,** Agreement against temporal separation for task–task, replay–replay and task–replay pairs of windows (bands, 95% CIs), and coefficients of log time and of the task–replay transition. **g,** Agreement between interleaved halves of one window (noise ceiling) and halves of different windows. **h,** Agreement against temporal separation in five mouse datasets, and coefficients of log time before (dataset colour) and after (gold) adjustment for rate-tertile agreement; numbers, mice. **a–g,** 99 sessions from 52 mice (**e**, 98 sessions). Points, mice; black, means and 95% mouse-bootstrap CIs. Two-sided sign-flip tests (uncorrected): \**P* < 0.05, \*\**P* < 0.01, \*\*\**P* < 0.001; ns, not significant. AMI, adjusted mutual information; CI, confidence interval; IBL, International Brain Laboratory.

To ask whether this drift was specific to the discovery dataset, we measured it in four further mouse datasets that differ in behaviour and in the regions recorded: a visual decision task recorded across the brain (International Brain Laboratory, 124 mice [39]), a second visual decision task (10 mice [6]), spatial navigation (12 mice) and wakefulness and sleep (4 mice; Extended Data Table 1). Agreement declined with time in all five mouse datasets, significantly in four (not in the sleep dataset), including 123 of 124 International Brain Laboratory mice, and in the two largest datasets the decline remained after accounting for firing-rate drift (Fig. 2h). To ask whether drift extends beyond mice, we used recordings from macaque premotor cortex and the human medial temporal lobe: drift was weaker in the macaque and not detected in two small human datasets (Supplementary Fig. 11f).

### Running reorganizes neuronal communities beyond firing-rate changes

We then asked whether behavioural state changes which neurons are grouped together, using running as the behavioural variable. To compare running (*>*10 cm s*^−^*^1^) and stillness (*<*2 cm s*^−^*^1^) directly, we first used the Allen Visual Coding recordings, in which mice passively viewed natural images while free to run, so that the same images were shown during running and during still periods (Extended Data Table 1). For each running presentation, we took the nearest still presentations before and after it in the same stimulus block and fitted communities separately in the three sets (rest before, running, rest after). Still periods before and after running shared a similar community structure, and a running pattern recurred across the session. In an example session, the same neurons formed clear coupling blocks at rest, regrouped during running and formed similar blocks again at rest afterwards, although the two rest periods were furthest apart in time (Fig. 3a,b). Across mice, communities at rest before and after running agreed with each other more than with communities during running (excess AMI 0.195 versus 0.081 and 0.092; all 19 mice; *P* < 0.001; Fig. 3c), and running periods in different halves of a session agreed with each other more than with still periods (0.164 versus 0.104; 14 of 15 mice; *P* < 0.001; Fig. 3d). Over these intervals, behavioural state shaped communities more than elapsed time did. Both results held in rate-stable neurons and after spike thinning (Supplementary Note 15), and some neurons kept their firing rate while changing partners (Fig. 3e). At intermediate speeds (2–10 cm s*^−^*^1^), communities lay between those of stillness and running: they were close to still communities at 2–5 cm s*^−^*^1^ and equally close to both at 5–10 cm s*^−^*^1^, in Visual Coding and in the discovery dataset and after firing-rate control (Supplementary Fig. 17 and Supplementary Note 37), so reorganization is graded with running speed.

**Fig. 3.**
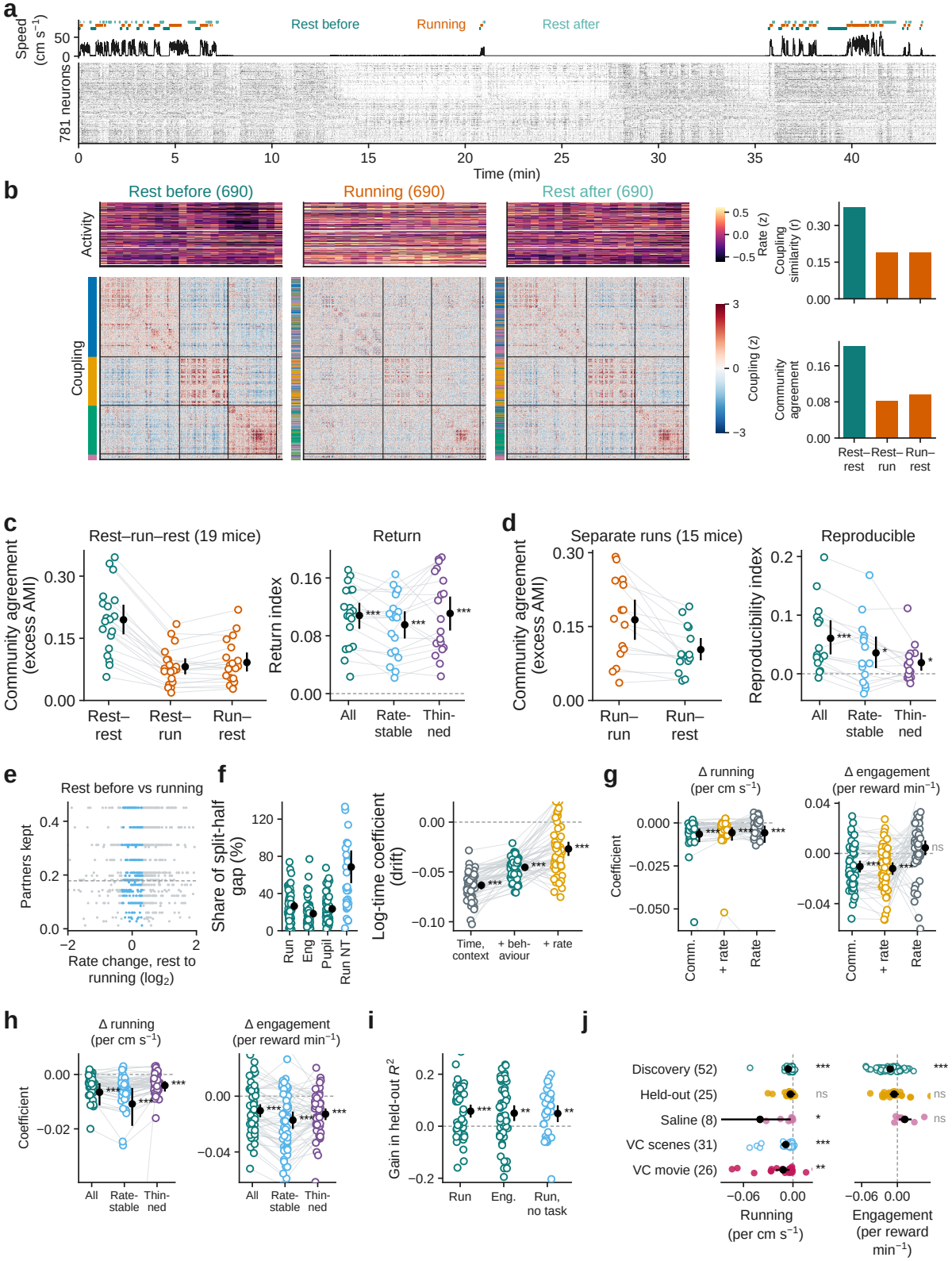
Running reorganizes neuronal communities, which return at rest and recur with running. a, Running speed and z-scored activity of 781 neurons in one Visual Coding session. Ticks, running presentations and the nearest still presentations before and after them (sets in b). **b,** The same neurons in the three sets (690 presentations each): activity and image-adjusted coupling, ordered by community at rest before. Strips, community membership matched to rest before (grey, unmatched). Right, coupling similarity (Pearson r) and community agreement between sets. **c,** Agreement between rest periods before and after running (rest–rest) and between rest and running (rest–run), and the return index (rest–rest minus mean rest–run) for all neurons, the rate-stable third and after spike thinning (19 mice). **d,** Agreement between running periods in different session halves (run–run) and between running and still periods (run–rest), and the reproducibility index (run–run minus run–rest; 15 mice). **e,** Rate change against partners kept, rest before running (session in a); blue, rate-stable third; dashed, chance. **f,** Share of the split-half gap (Fig. 2g) explained by a two-s.d. difference in running (Run), engagement (Eng) or pupil area, or in running without a task (Run NT; Visual Coding natural scenes, 31 mice); right, drift coefficient alone, with behaviour and with rate-tertile agreement. **g,** Running and engagement coefficients for communities (teal), communities adjusted for rate-tertile agreement (gold) and rate-tertile partitions (grey). **h,** The same for all neurons, the rate-stable third and after thinning. **i,** Gain in held-out R^2^ for predicting running and engagement differences in left-out mice, and running without a task (Visual Coding natural scenes, 31 mice), from community agreement beyond time and rate. Pupil differences (not shown): +0.038 (0.014–0.060; 34 of 52 mice; P = 0.003). **j,** Rate-adjusted coefficients per sample (n, mice). Filled, prespecified confirmatory tests; held-out running and engagement tests Holm-adjusted (both ns). Further confirmatory tests in Supplementary Fig. 3. **a–e,** Visual Coding; f–i, discovery dataset (99 sessions, 52 mice) unless stated. Points, mice; black, means and 95% mouse-bootstrap CIs. Two-sided sign-flip tests, uncorrected unless stated: *P *<* 0.05, **P *<* 0.01, ***P *<* 0.001; ns, not significant. AMI, adjusted mutual information; VC, Visual Coding.

We next asked whether changes in behaviour explain part of the drift. In the discovery dataset, running varied across the 6-min windows of the task and replay. Windows that differed more in running speed had less similar communities than expected from their separation in time (−0.007 per cm s−1, 95% CI −0.013 to −0.003; 48 of 52 mice), as did windows that differed in engagement, the rate of earned rewards (−0.009 per reward min−1; Fig. 3g). With running, engagement and pupil size in one model, the slope of the decline with time was 28% smaller and remained negative in all 52 mice (−0.045 versus −0.063 per unit of natural-log minutes, unstandardized; P *<* 0.001; Fig. 3f and Supplementary Note 31). Drift is therefore a robust property of communities: part of it reflects changes in behaviour during the session, but most of it remains after behaviour is accounted for. Pupil-linked arousal had a separate, slower effect (Supplementary Fig. 1 and Supplementary Note 1).

Because neurons fire more or less during running, we asked whether these effects simply reflect changes in firing rate. They did not: they remained with the agreement of firing-rate partitions as a covariate (running −0.006, −0.010 to −0.003; Fig. 3g), were larger among the third of neurons whose rate changed least, and survived spike thinning that equalized rates [29] (Fig. 3h) and other community methods (Supplementary Note 2). A generative model that kept each neuron’s responses in each window but held the latent covariance fixed across the session did not reproduce the state effects (observed minus simulated, Holm-adjusted *P* < 0.001; Supplementary Fig. 2) and produced about a quarter of the observed decline with time, so most of the drift reflects changes in partnerships and not in firing rates. Community agreement also improved the prediction of within-session differences in running in left-out mice (out-of-sample *R*^2^ +0.058; Fig. 3i).

We then asked whether this reorganization is a general property of the brain, across stimuli, brain regions, behaviours and recording methods. We fixed hypotheses and decision rules in advance (Supplementary Table 1 and Supplementary Fig. 3) and tested them in independent datasets, each varying one aspect of the experiment (Extended Data Table 1). With a different stimulus, a repeated natural movie, the running effect was confirmed in a second Visual Coding dataset, in mice free to run (−0.012; 24 of 26 mice; P = 0.006; Fig. 3j). In the Vision2Hippocampus recordings, with hippocampus and visual cortex recorded together, it was confirmed in all 25 mice (−0.021; P *<* 0.001). In freely moving mice running in a maze, it was also confirmed (−0.0032; 9 of 12 mice; P = 0.019; Supplementary Fig. 3a and Supplementary Note 3). It was also present in another sensory area, the auditory cortex, in eight new mice performing the same task (the saline sessions of a psilocybin study; Fig. 3j) and in two-photon recordings from the MICrONS mouse (Supplementary Notes 3 and 6). In 25 Allen mice set aside for abnormal histology (held-out mice), it had the predicted sign but was not significant. The engagement effect did not replicate (Fig. 3j). We also asked whether a drug or a neuromodulatory manipulation reorganizes communities: neither psilocybin nor optogenetic stimulation of dorsal raphe serotonin neurons [40] detectably did (Supplementary Fig. 4 and Supplementary Note 4). Finally, because the probe can move during a recording, we checked probe motion: it did not explain the effect, since adjusting for it reduced the running coefficient by 6%, and the return after running and the running pattern persisted in the recordings with least motion (Extended Data Fig. 4 and Supplementary Note 29).

Running changed which neurons were grouped and which acted as hubs without a detectable change in modularity (+0.0001 per standard deviation of running, 95% CI −0.0024 to 0.0024, excluding changes larger than about 1% of mean modularity and smaller than the effect of engagement, +0.0056; Supplementary Note 16). It also reduced slow (1–4 Hz) population synchrony [1, 2], which was a separate correlate of community change (Supplementary Fig. 11b) and did not account for the running effect (Supplementary Note 17).

### Running-related reorganization of neuronal communities differs across brain regions

We next asked whether all brain regions are equally flexible. Following single neurons across brain structures in the discovery dataset and in Visual Coding mice viewing images without a task (Fig. 4a), most lost group-mates relative to chance as running speed diverged (62% of neurons in the task and 77% without a task), in visual cortex, hippocampus, thalamus and midbrain (Fig. 4b). Partner loss was unrelated to running modulation of the neuron’s own rate (r = 0.005; Fig. 4d). To compare hippocampus and visual cortex in the same animals, we used the Vision2Hippocampus recordings, which sampled both: partner loss was larger in the hippocampus (−0.011; 20 of 24 mice; P = 0.003; Fig. 4c). In the task, the visual cortex had the smallest estimated loss, significantly smaller than in thalamus after Holm correction (Fig. 4b,k). To test whether these partner changes reflect real changes in coordination and not fitting noise, we split the presentations of each window of the same recordings into two halves: pairs that communities brought together in faster windows became more correlated in held-out presentations of the same stimuli, and pairs that they separated became less correlated (gain +0.008, loss −0.007, index +0.015; all 25 mice; P *<* 0.001; Fig. 4e and Supplementary Note 5).

**Fig. 4.**
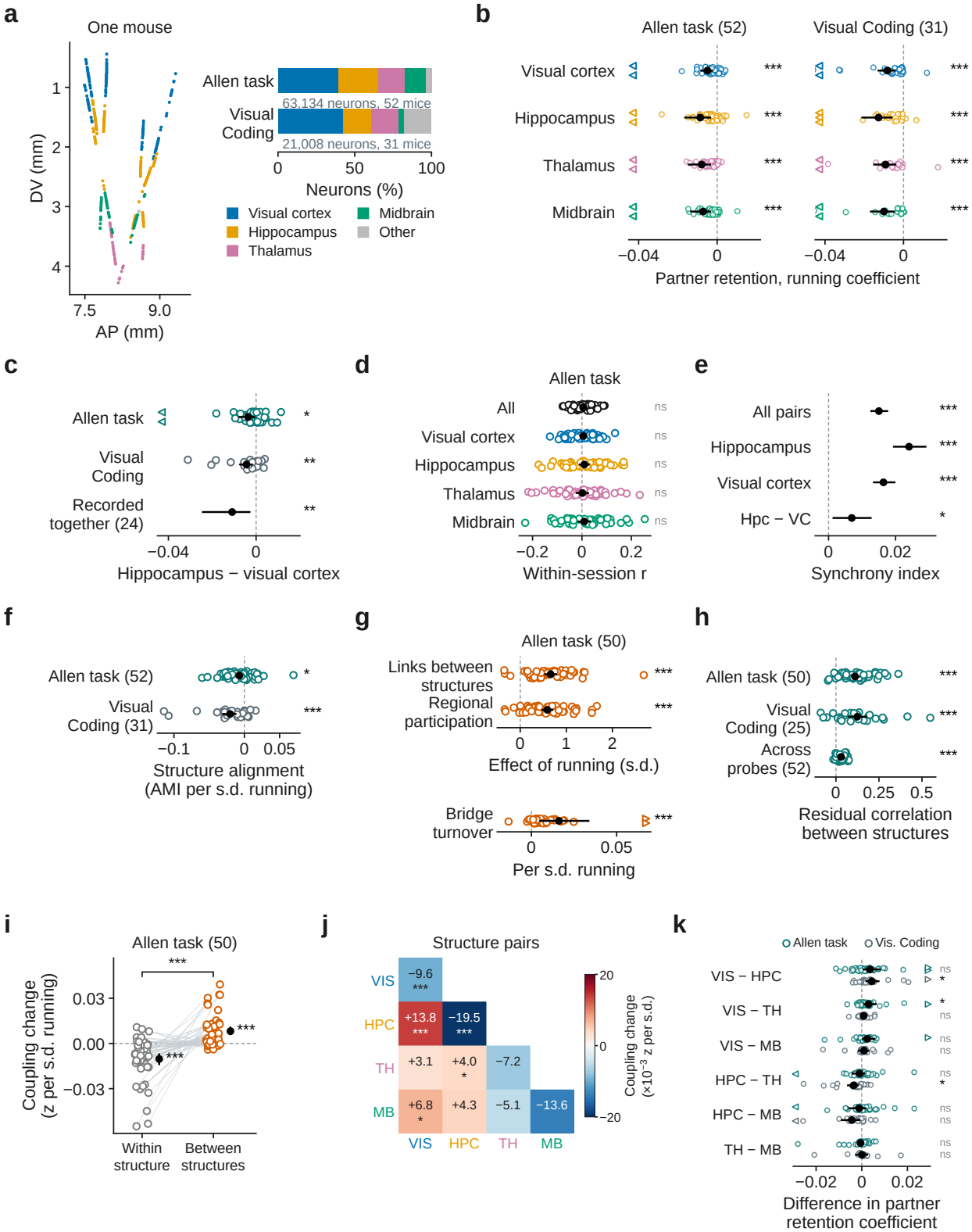
Running-related reorganization of neuronal communities differs across brain regions and changes interregional coupling. **a,** Brain structures sampled in one example mouse and neurons per structure in the discovery dataset and Visual Coding. **b,** Running coefficient of single-neuron partner retention (overlap of a neuron’s group-mates between two windows, relative to chance), by structure (discovery dataset, 52 mice; Visual Coding, 31 mice). **c,** Hippocampus minus visual cortex in the same mice, by dataset; recorded together, passive viewing of bars and movies with hippocampus and visual cortex recorded (OpenScope Vision2Hippocampus; 24 of 25 mice, one mouse having no visual cortical units). **d,** Within-session correlation, across neurons, between the running coefficient of partner retention and the running modulation of firing rate (slope of log rate on running speed), by structure. **e,** Synchrony index in held-out spikes (same dataset as in c): change in spike-count correlation, from a slower to a faster window, of pairs that communities brought together (relative to pairs never grouped) minus that of pairs that they separated (relative to pairs kept together); all pairs, 25 mice; structure rows, 24 mice with units in that structure. **f,** Change in the alignment of communities with brain structures per standard deviation of running. **g,** Effect of running on the fraction of the strongest links that connect different structures and on regional participation, and turnover of neurons that bridge structures (discovery dataset, 50 mice). **h,** Correlation between structures of the reorganization of communities fitted within each structure, beyond time and behaviour. **i,** Change in mean coupling per standard deviation of running for all within-structure and all between-structure pairs (discovery dataset, 50 mice; Holm correction over the two); bracket, between minus within. **j,** The same coefficient for each pair of structures (*×*10*^−^*^3^; Holm correction over the 10 cells). **k,** Within-mouse differences in the running coefficient of partner retention between pairs of structures (positive, the first structure loses fewer partners); Holm correction over six pairs per dataset. Triangles, mice beyond the axis range. Points, mice; lines, pairs from the same mouse; black, means and 95% mouse-bootstrap CIs. Two-sided sign-flip tests across mice (uncorrected unless stated): \**P* < 0.05, \*\**P* < 0.01, \*\*\**P* < 0.001; ns, not significant. Allen task, discovery dataset; CI, confidence interval; HPC, hippocampus; MB, midbrain; TH, thalamus; VIS, visual cortex.

We then asked how running changes coordination within and between brain structures. Running loosened the anatomical organization of communities (Fig. 4f), and in the discovery dataset, in faster windows a larger fraction of the strongest links connected different structures (47 of 50 mice; *P* < 0.001), each neuron’s links were spread over more structures and different neurons acted as bridges between structures (46 of 50 mice each; Fig. 4g and Supplementary Note 18). Across all pairs, running weakened coupling beyond shared rate fluctuations within structures (−0.010 per standard deviation; 39 of 50 mice) and strengthened it between structures (+0.008; 38 of 50 mice; both *P* < 0.001), most between hippocampus and visual cortex (Fig. 4i,j). In plain spike-count correlations, which include shared rate fluctuations, running decorrelated pairs within a structure about 4.5 times more than pairs in different structures (45 of 50 mice; Supplementary Note 28). Running therefore redistributes coordination towards pairs in different structures, without an overall increase in synchrony. Structures also reorganized together beyond time and behaviour (residual correlation +0.111; 46 of 50 mice; Fig. 4h).

### The cortical running association persists after accounting for measured subcortical community changes and shared interneuron activity

We then asked whether the running effect in the cortex simply reflects reorganization in subcortical structures or the activity of local interneurons. In the discovery dataset and in Visual Coding mice, adding the agreement of thalamic or hippocampal communities in the same windows to the model of cortical agreement did not reduce the cortical running coefficient (thalamus: change −6%, −19% to +4%; 47 mice; Extended Data Fig. 5a). Removing the activity shared with optotagged SST or VIP interneurons weakened the running effect no more than removing matched untagged neurons (SST *P* = 0.74; VIP *P* = 0.62; Extended Data Fig. 5b and Supplementary Note 20), and optogenetic activation of these neurons changed communities no more than the accompanying change in firing rates predicted (Supplementary Note 21). In a stabilized supralinear network [41] with measured interneuron connectivity [42], input to any cell class failed to reproduce the reorganization, and a uniform gain change mimicked it only before spike thinning, which the recorded effect survived (Extended Data Fig. 5c and Supplementary Note 22).

### Neuronal communities have a stable core and a flexible periphery

The third question concerns organization: are all neurons equally flexible? In the discovery dataset, we measured for each neuron how many of its community partners it kept between task windows, relative to chance (partner retention). Neurons differed consistently in how firmly they kept their partners (Fig. 5a), and this stability was a reproducible property of each neuron: partner retention in odd task windows predicted retention in even windows, whose communities were fitted independently, beyond firing rate, area and depth (partial Spearman *r* = 0.62; all 52 mice; Fig. 5c). Stability varied along a continuum (Fig. 5b); as a summary, we call the most stable third of neurons the core and the least stable third the flexible periphery. Apparent peaks in the distribution came from blocks of neurons that moved between communities together, and the differences between core and periphery described below held whether the top and bottom 20, 25, 33 or 50% of neurons were compared, in discovery and held-out mice (Supplementary Fig. 14 and Supplementary Note 34). The core was also present in the worst-isolated half of units, so it is not explained by recording quality.

**Fig. 5.**
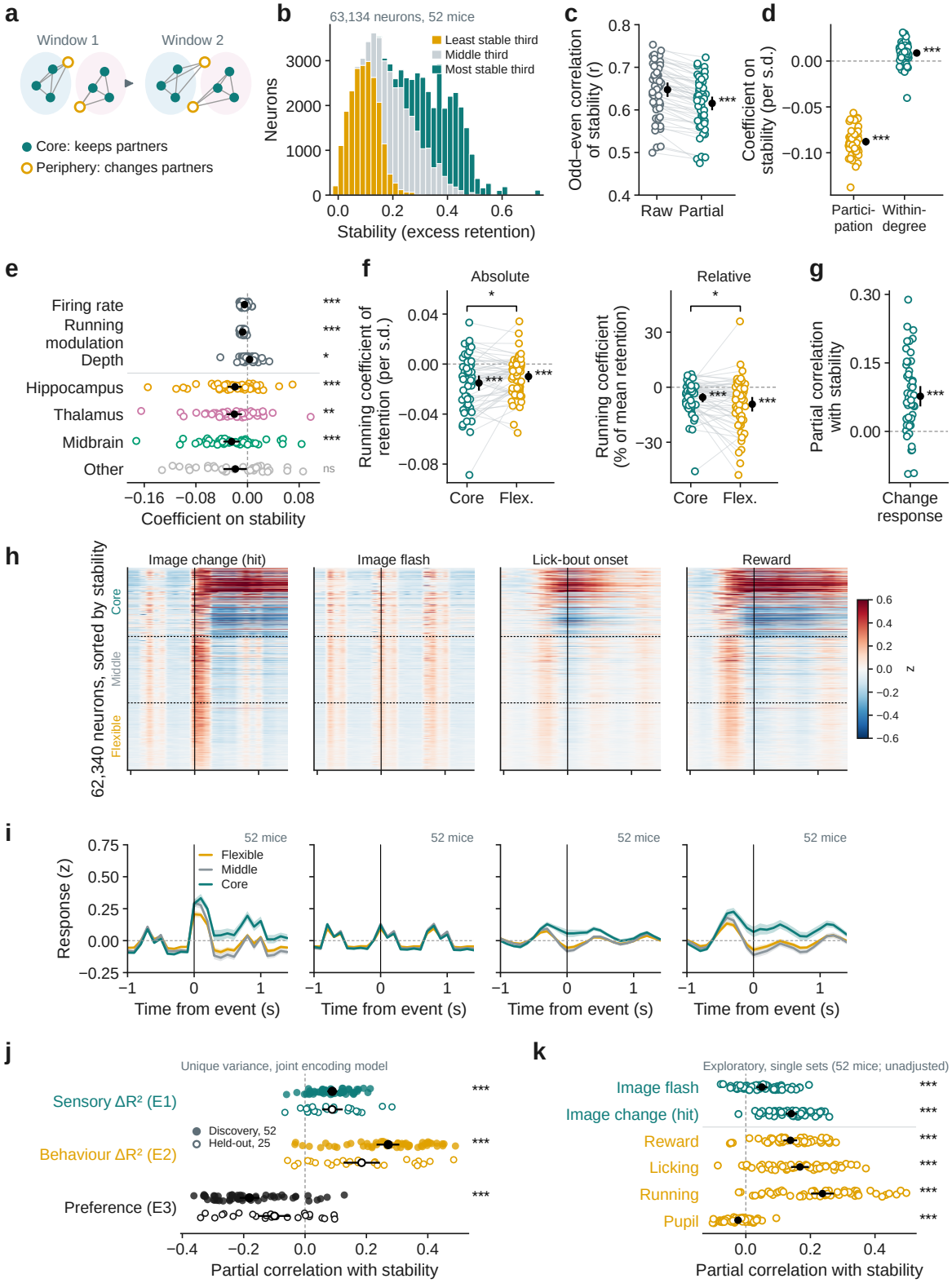
Neuronal communities have a stable core and a flexible periphery. **a,** Core neurons keep their community partners across windows; peripheral neurons exchange them. **b,** Distribution of neuronal stability (mean excess partner retention over all window pairs), with the most and least stable thirds marked. **c,** Stability of the same neurons in odd and even windows, whose communities were fitted independently (raw and partial Spearman correlation beyond firing rate, area and depth). **d,** Within-session coefficients of stability on participation coefficient and within-community degree. **e,** Coefficients of firing rate, running modulation of firing rate, depth and brain structure (relative to visual cortex) in the same model. **f,** Running coefficient of partner retention in the most stable (core) and least stable (flexible) thirds, defined in the other half of the windows, in absolute terms and relative to each group’s mean retention. **g,** Partial Spearman correlation between stability and the response to image changes (log ratio of the mean response to change and to repeated images, all task windows), beyond firing rate, depth and brain structure (52 mice; Holm-adjusted over four response measures, Supplementary Note 19). This measure differs from that in Fig. 6g. **h,** Responses aligned to image change on hit trials, image flash, lick-bout onset and earned reward (z-scored 100-ms bins). Rows, neurons sorted by stability (most stable at top): 63,134 for flash and licks, and 62,340 for image change and reward, because responses required at least 10 events and one session (794 neurons; its mouse contributed another session) had 7 hits and 7 rewards. Dashed lines separate the core, middle and flexible thirds, defined within each session from stability over all neurons before this exclusion. **j,** Prespecified tests: partial Spearman correlation between stability and the unique variance explained by the sensory set (image flash, image change and hit; E1) and by the behaviour set (licking, running and pupil; E2) in a joint encoding model, and the sensory-minus-behaviour preference (E3). Filled, discovery mice (52); open, held-out mice (25). The prediction was E1 *>* 0, E2 *<* 0 and E3 *>* 0; E2 and E3 had the opposite sign. **k,** Exploratory: the same correlation for single predictor sets (discovery mice; unadjusted). 99 sessions from 52 mice unless stated. Points, mice; lines, pairs from the same mouse; black, means and 95% mouse-bootstrap CIs. Two-sided sign-flip tests across mice (Holm-adjusted in **d, e, g** and **j**): \**P* < 0.05, \*\**P* < 0.01, \*\*\**P* < 0.001; ns, not significant. Stability and responses were measured over the same task windows, so **h**–**k** are descriptive. Raw-response correlations are in Supplementary Fig. 13d,e. CI, confidence interval.

We next asked what distinguishes stable from flexible neurons. Core neurons were hubs within their community, whereas neurons whose links were spread across communities were the most flexible (Fig. 5d), an association partly expected by construction. Stability depended only weakly on firing rate and its modulation by running (Fig. 5e), and, in the two-photon recordings with transcriptomic subclass, inhibitory neurons were more stable than excitatory neurons (4 of 4 mice; Supplementary Fig. 13 and Supplementary Note 32). The core was not a fixed scaffold, because running reorganized it too: core neurons lost more partners per standard deviation of running than flexible neurons (*P* = 0.035), although a smaller fraction of their mean retention (4.6% versus 8.1%; Fig. 5f and Supplementary Note 12).

What do core neurons signal? They carried the event that the mouse had to report: beyond firing rate, depth and area, stable neurons responded more strongly to image changes (partial Spearman +0.077; 44 of 52 mice; Holm-adjusted *P* < 0.001; Fig. 5g), without being more image-selective (Supplementary Note 19). We had predicted that stable neurons would encode sensory cues and flexible neurons behaviour. The data showed otherwise. In a joint encoding model, stability correlated weakly with the unique sensory variance (partial Spearman correlation +0.089) and more strongly with the unique behaviour-related variance, mainly from running and licking (+0.27; 49 of 52 mice each; Holm-adjusted *P* < 0.001), also in held-out mice (+0.088 and +0.18; Fig. 5h–k). The most stable part of the network is therefore the part most closely tied to what the animal is doing. Stability and encoding were measured over the same task windows, so this association is descriptive.

### Communities carry task events and track task performance

We then asked what this organization means for function, starting with whether communities carry task-relevant signals. In the discovery dataset, we defined communities on the first task block only and measured responses to image changes, licks and reward in the rest of the task (Fig. 6a,b). Responses to each event were concentrated in particular communities far more than in random groups matched in size, probe and depth (concentration *z* = 9.1, 8.1 and 8.2; all 52 mice; *P* < 0.001), reproducibly across occurrences and in held-out mice (Fig. 6c,f), as were response clusters with the same number of groups (Supplementary Note 24). In an encoding model fitted to all task events jointly, licking and reward beyond licking were each concentrated in communities and carried by partly different communities (47 of 52 mice; held-out 24 of 25; *P* < 0.001; Fig. 6d,e and Supplementary Note 27). Core neurons again responded more to image changes (Fig. 6g). Community activity after an image change distinguished hits from misses better than equally many random groups (area under the curve 0.71 versus 0.65; *P* < 0.001) and as well as response clusters, although principal components of single neurons decoded better (Fig. 6h and Supplementary Note 24).

**Fig. 6.**
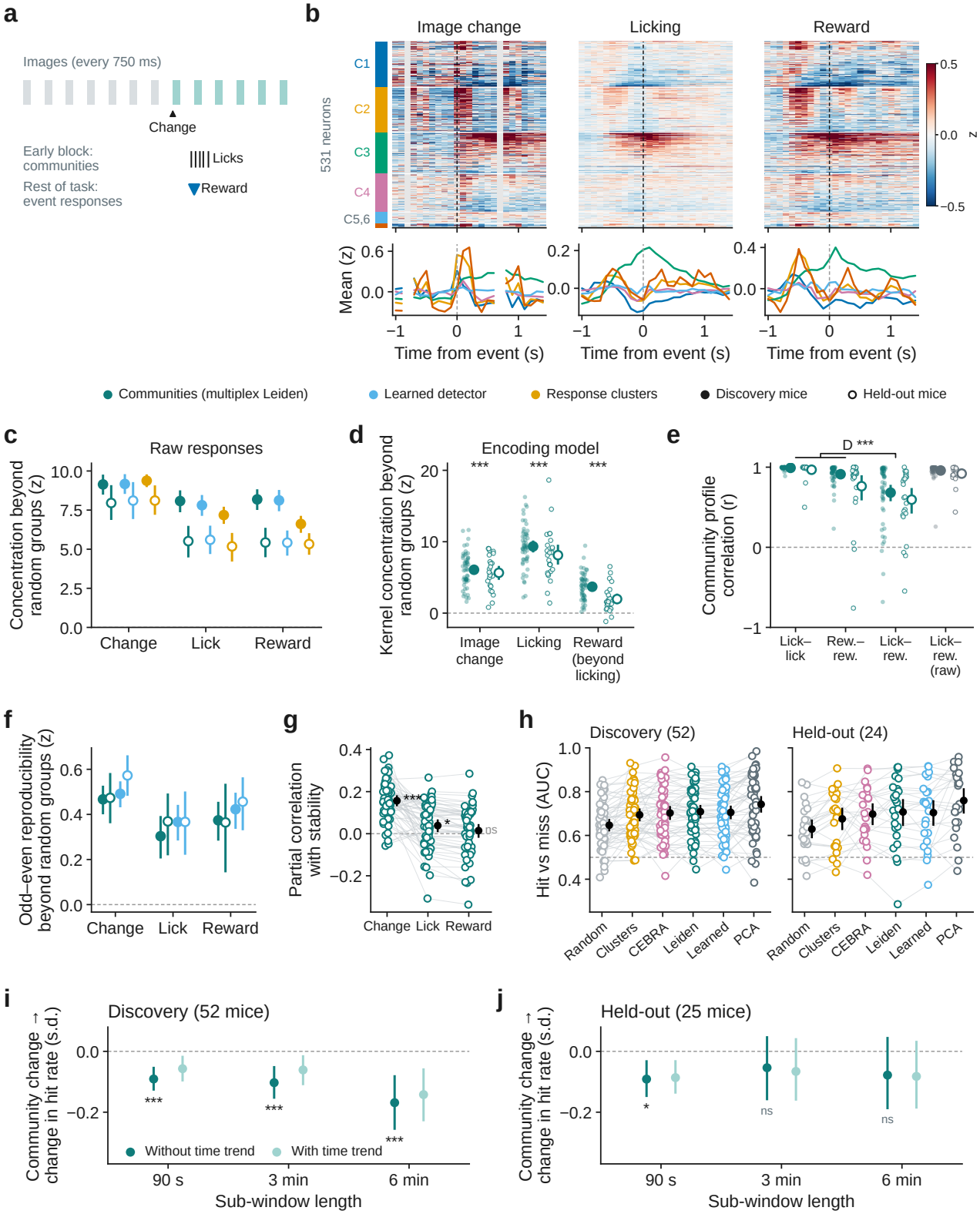
Communities carry task events and track task performance. **a,** Communities were defined on the first task block only; responses to image changes (hits), licks and reward were measured in the rest of the task. **b,** One session: *z*-scored responses of all 531 neurons (rows) ordered by community (colour bar), in the same order in each column; grey, omitted flashes. Below, community mean time courses. **c,** Concentration of event responses in communities relative to random groups matched in size, probe and depth (*z*), for multiplex Leiden, the learned detector and response clusters; discovery (filled; 52 mice) and held-out mice (open; 24–25 mice). **d,** Encoding model fitted jointly to image changes, licking and reward: concentration of the model kernels in communities relative to matched random groups; discovery (filled) and held-out mice (open). Every reward follows a lick, so reward is identified only beyond licking. Stars, two-sided sign-flip tests across mice, shown for the less significant cohort; licking and reward Holm-adjusted over the two kernels, image change uncorrected. **e,** Odd–even correlation of community profiles of the licking and reward kernels, within and across signals, and of raw lick and reward responses; *D*, within- minus cross-signal separation. **f,** Odd–even reproducibility of community event profiles relative to random groups (*z*). **g,** Partial Spearman correlation between neuronal stability and the z-scored responses to image changes on hit trials, licks and reward in task windows 2–9, beyond firing rate, depth and structure (52 mice; Holm correction over events). The change response differs from the log-ratio measure of Fig. 5g, which explains the different values. **h,** Decoding of hits versus misses 0–200 ms after the image change from the same number of features: random groups, response clusters, CEBRA groups, communities, the learned detector and principal components of single neurons. **i,j,** Effect of community change into a sub-window on the subsequent change in hit rate, adjusted for current hit rate, running, pupil size and firing-rate order, at three time scales, in discovery (**i**) and held-out mice (**j**); mouse-bootstrap *P* values, Holm-adjusted over the three time scales. Points, mice; black, means and 95% mouse-bootstrap CIs. Two-sided sign-flip tests across mice unless stated: \**P* < 0.05, \*\**P* < 0.01, \*\*\**P* < 0.001; ns, not significant. AUC, area under the receiver operating characteristic curve; CI, confidence interval; PCA, principal component analysis.

We next asked whether communities also follow how well the animal performs. They did: communities were more similar to those of the best-performing period of the session when hit rate was higher, beyond time, running, pupil size and rate-order agreement, in the discovery mice and in 25 held-out mice (hit rate +0.058 per standard deviation of agreement, 0.024–0.096; 18 of 25 mice; P = 0.002; Supplementary Note 1). In a model specified after the first analysis, a larger change in communities from one 90-s sub-window to the next was followed by a fall in hit rate in both the discovery and the held-out mice (standardized coefficient −0.091 in each; Fig. 6i,j), but a sensitivity analysis that instrumented the current hit rate by the previous one retained this only in the discovery mice (Supplementary Note 1); because the held-out cohort was smaller and sampled partly different structures, whether reorganization anticipates performance remains open.

### Neurons that change community shift their responses towards their new community

Because communities drifted over the session (Fig. 2), we asked whether a neuron changes what it signals when it changes community, and whether a community keeps its role while its members change. In the discovery dataset, we matched each community across task windows by membership and followed the neurons that stayed, joined or left (Fig. 7a). Neurons that changed community changed their own responses to image changes, licks and reward more than neurons that stayed, beyond firing rate, depth and time (+0.035; all 52 mice; held-out all 25; *P* < 0.001), and their responses moved towards the earlier response of their new community, more than towards a control community that had been equally similar to them beforehand (+0.13; all 52 mice; held-out all 25; *P* < 0.001; Fig. 7d,e). This shift remained when communities and responses were computed from separate spikes and when changes in firing rate were controlled (Supplementary Note 26). Accordingly, neurons that joined a community responded like its continuing members had responded in the earlier window, more than neurons that left it (similarity 0.45 versus 0.26; 47 of 52 mice; held-out 24 of 25; both *P* < 0.001; Fig. 7b,c), although they had not responded this way before joining (Supplementary Note 26). Because membership and responses were measured in the same windows, a neuron is expected to resemble its current community in part. The joiners, however, matched the community’s earlier response, which was measured from other neurons and other data. Switching was not random: neurons that left a community returned to it more often than other neurons in their new community (+0.22 in probability; all 52 mice; held-out all 25), went preferentially to particular communities beyond community size, and tended to take the same route again, also within firing-rate tertiles (all Holm-adjusted *P* < 0.001; Supplementary Fig. 15 and Supplementary Note 35).

**Fig. 7.**
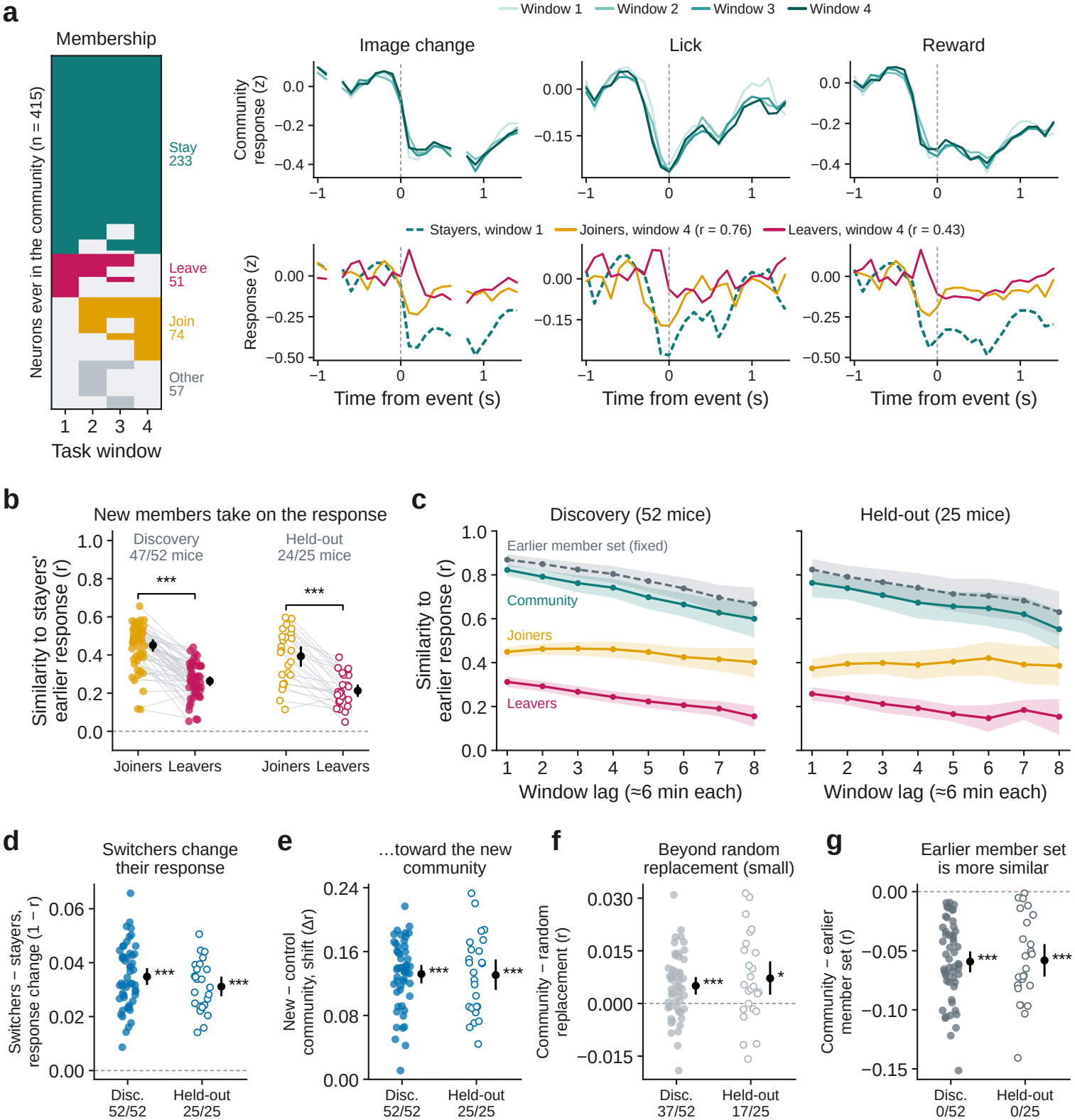
Neurons that change community shift their task responses towards their new community. **a,** One community from an example session, followed across task windows 1–4 by matching on member overlap. Left, membership of the 415 neurons ever in the community, grouped by membership in windows 1 and 4 (stay, leave, join; other, members in windows 2–3 only). Top, response of the current members to image changes, licks and reward in each window. Bottom, response of the stayers in window 1 and of joiners and leavers in window 4; *r*, similarity to the stayers’ window-1 profile. **b,** Similarity of the responses of joiners and leavers in a later window to the stayers’ response in the earlier window. **c,** Similarity to the earlier response as a function of window lag for the earlier members followed as a fixed set, the current community, joiners and leavers (means and 95% CIs over mice). **d,** Change in each neuron’s own response (1 *− r* between windows) in neurons that switched community relative to neurons that stayed, adjusted for firing rate, rate change, reliability, location and time gap. **e,** Shift of switchers’ responses towards their new community (B) beyond a control community (C): Δ*r*(B) *−* Δ*r*(C), where Δ*r* is the change from the earlier to the later window in *r*, the Pearson correlation of the neuron’s concatenated responses to image changes, licks and reward with the earlier-window response of the community’s continuing members, and C is the community whose earlier response was initially as similar to the neuron as that of B (difference *≤* 0.1). **f,** Similarity of matched communities across windows beyond turnover-matched random groups. **g,** Current community minus the earlier members followed as a fixed set. In **b** and **d**–**g**, points, mice (filled, discovery, 52 mice; open, held-out, 25 mice); black, means and 95% mouse-bootstrap CIs; numbers below the axes, mice with a positive value. Two-sided sign-flip tests across mice; four prespecified primary tests, Holm-adjusted: joiners versus leavers (b), switchers versus stayers (d), matched communities versus random groups (f), and the increase of f with window lag (not significant; P = 0.13, held-out 0.068). **e,** Holm-adjusted over the two prespecified primary tests of this analysis (Supplementary Note 26); g, uncorrected: *P *<* 0.05, ***P *<* 0.001.

We then asked whether a community keeps its role when its members change. A fixed set of the original members kept the response profile better than the updated community did (Fig. 7g), so turnover cost some similarity, but the updated community preserved its profile slightly better than if the joiners had been replaced by random neurons (+0.005; 37 of 52 mice; Fig. 7f). A community therefore keeps its role while its members change, and the neurons that join it take on that role (Supplementary Note 26).

### A transferable computational framework for tracking neuronal communities

Finally, we asked whether these findings depend on the method. We compared 13 methods and the learned detector described below, each fitted independently in every window from the same couplings [43–50]. PCA with k-means, Infomap and spectral clustering were the most reproducible across eight datasets (Supplementary Fig. 10 and Supplementary Table 2), but reproducibility alone did not identify biologically meaningful groups (Fig. 8h). Coupling-graph methods aligned more with brain area than CEBRA, UMAP, t-SNE, spectral clustering, NMF and PCA (AMI 0.15–0.18 versus 0.04–0.11; each Holm-adjusted P *<* 0.001; Fig. 8f). In MICrONS, Leiden, Louvain, multiplex Leiden, the learned detector and Laplacian eigenmaps followed synaptic wiring most closely (0.017–0.019), and Infomap did not (0.006; Fig. 8g and Supplementary Table 6). Every method found a stable core and every method that could be scored found the return after running, and most found the recurring running pattern (Fig. 8h and Supplementary Notes 12 and 33), so these findings are properties of the neurons, not of one algorithm. Without planted signal, no method’s partition matched the planted labels (AMI −0.003 to 0.002), although all but Infomap still returned several groups (Supplementary Fig. 9) [51].

**Fig. 8.**
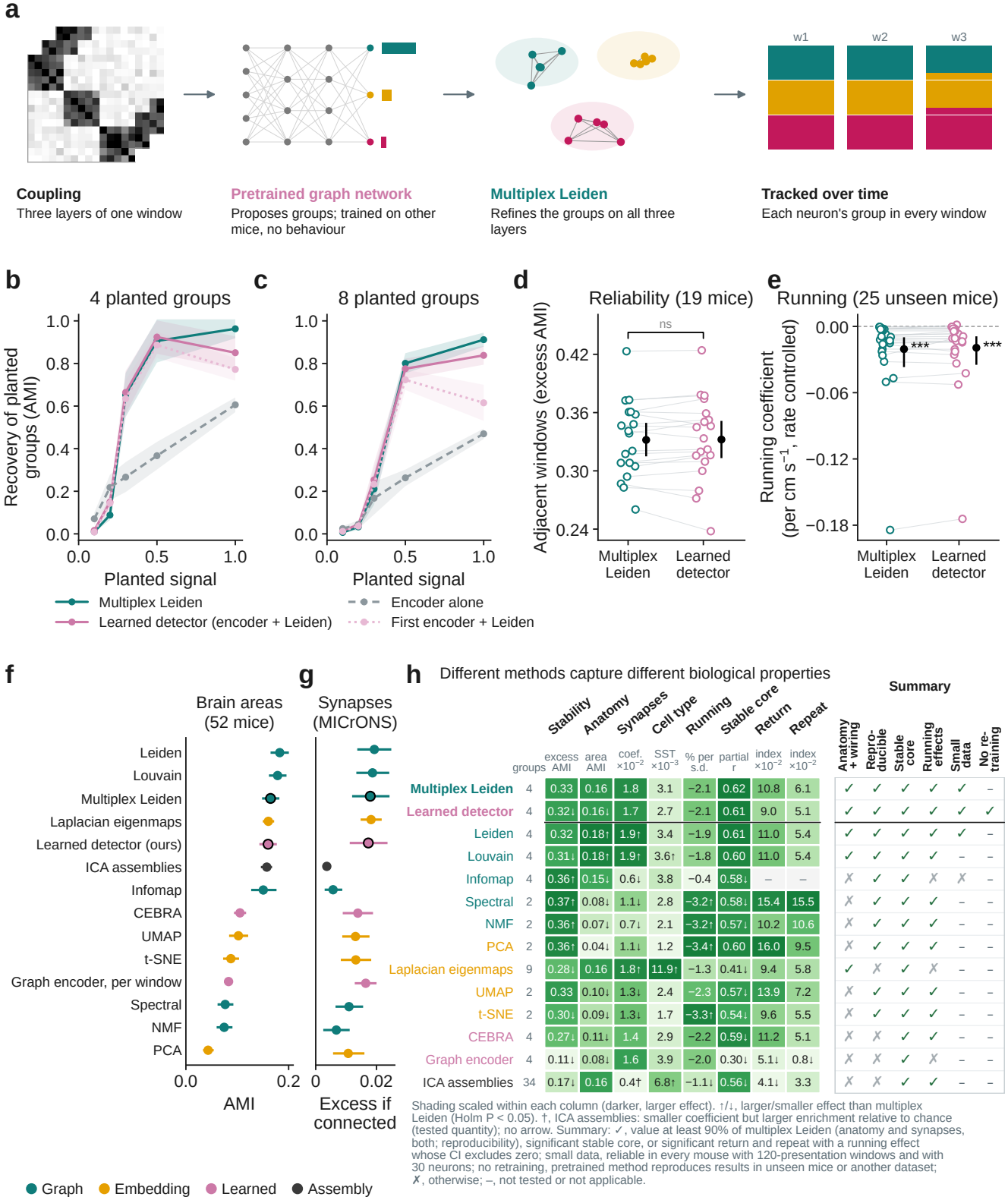
A transferable framework for tracking neuronal communities. **a,** Learned detector. Coupling is estimated in three sub-windows of each window; a graph neural network pretrained across mice without behavioural labels proposes communities, which initialize multiplex Leiden; refined communities are tracked across windows. **b,c,** Recovery of 4 (**b**) and 8 (**c**) planted communities in simulated networks of 400 neurons (lines and bands, means and 95% intervals over 10 simulations). **d,** Reliability (excess AMI between adjacent windows) in the 19 encoder-training mice, the set in which the detector was selected for reliability, so this panel is not an independent test; in 13 held-out mice, see Supplementary Fig. 12a. **e,** Rate-controlled running coefficients in 25 unseen mice excluded from training and method selection. **f,** AMI with brain area for 14 methods (52 mice); black outlines, multiplex Leiden and the learned detector. **g,** The same methods and order: excess co-membership of synaptically connected pairs beyond distance and tuning similarity (MICrONS, one mouse; 95% bootstrap CIs over presynaptic neurons). **h,** Biological properties captured by each method: stability between adjacent windows, anatomy (**f** ), synapses (**g**), cell type (AMI with SST optotags), running (relative reduction in agreement per standard deviation of running speed), stable core (consistency of partner retention between odd and even windows), return (agreement between still periods before and after running minus their agreement with the running period) and repeat (agreement between running periods of the two session halves minus their agreement with still periods). Grey numbers, median number of groups per window; dashes, not scored. Shading is scaled within columns (darker, larger effect); arrows, larger or smaller effect than multiplex Leiden (Holm-adjusted *P* < 0.05). The criteria of the summary columns are given in the Methods. In **d**,**e**, points, mice; lines, paired estimates; black, means and 95% mouse-bootstrap CIs; two-sided sign-flip tests: \*\*\**P* < 0.001; ns, not significant. AMI, adjusted mutual information; CEBRA, Consistent Embeddings of high-dimensional Recordings using Auxiliary variables; ICA, independent component analysis; NMF, non-negative matrix factorization; PCA, principal component analysis; t-SNE, t-distributed stochastic neighbour embedding; UMAP, uniform manifold approximation and projection.

We then asked whether the organization learned in some animals can be used to find communities in new animals. We pretrained a self-supervised graph encoder across mice and used its assignments to initialize multiplex Leiden, which refined them in each window (Fig. 8a and Supplementary Note 10). Selected without behavioural criteria, this learned detector recovered planted groups as well as multiplex Leiden and reproduced communities as well in the mice used for selection (Fig. 8b–d) and nearly as well in 13 Allen mice not used to train the encoder (0.305 versus 0.313; Holm-adjusted P = 0.016; Supplementary Fig. 12a), and a hybrid of the pretrained encoder with Infomap tracked communities in windows of 120 image presentations (Supplementary Figs. 7 and 12 and Supplementary Note 7). In the 25 Vision2Hippocampus mice, which were not used for training or selection, it found the running effect (−0.019; 24 of 25 mice; *P* < 0.001; Fig. 8e), drift and the stable core. Without retraining, it found communities as stable as those of multiplex Leiden in calcium imaging of the nucleus accumbens [52] (24 of 24 mice; Supplementary Note 23).

## Discussion

Neuronal populations keep a stable functional organization and still regroup with behaviour. By following which neurons fire together, separately from how strongly they fire, we found that communities are anchored in anatomy, wiring and cell type, drift over tens of minutes, regroup with running in a reproducible way and are built around a stable core. Two findings stand out: the most stable neurons are those most closely tied to the animal’s behaviour, and a neuron that changes community changes what it signals.

The link between membership and function addresses how stability and flexibility coexist. When a neuron changed a community, its responses to image changes, licks and reward changed more than those of neurons that stayed, in every discovery and held-out mouse, and shifted towards the community it joined. A community, in turn, kept its role while its members changed, and the neurons that joined it took on that role. Changes in what a neuron signals tracked changes in the partners it fires with, which extends the reuse of functional modules across cognitive operations [53] to the affiliations of single neurons. Flexible community membership may thus allow individual neurons to change what they encode while preserving the functional organization of the population.

Neurons were not equally flexible. Stability was a reproducible property of each neuron and varied along a continuum. A natural expectation is a division of labour in which a stable core encodes sensory input and a flexible periphery encodes behaviour. We found otherwise: stable neurons carried slightly more sensory signal, as predicted, but also clearly more behaviour-related signal, in particular running and licking. The core is therefore not a sensory scaffold but the part of the network most closely tied to what the animal is doing, which may explain why it also carries the image change, an event that the mouse must act on.

These findings would be missed by grouping neurons by their responses. Most pairs of neurons with similar responses belonged to different communities. Communities followed brain area and depth more closely than response clusters did, and they followed synaptic connections and, in visual cortex, transcriptomic subclass, without being determined by any of them. Cell type was more informative about a neuron’s role within its community than about which community it joined: Pvalb, Sst, Lamp5 and Sncg neurons, but not Vip neurons, were hubs. They were also about twice as sensitive to running as response clusters in the task, with the same direction in passively viewing mice (−5.1% versus −2.6% per cm s*^−^*^1^; P = 0.06; Extended Data Fig. 4g). Communities decoded the trial outcome as well as response clusters, so their contribution is not better decoding. It lies in what they reveal about how neurons work together: partnerships that change on a fixed scaffold of anatomy, connectivity and cell type, a core and a periphery, and responses that follow membership.

Communities drifted within a session, in every mouse of the discovery dataset and significantly in four of the five mouse datasets. This drift parallels the drift of single-neuron responses [7, 8], but it concerns which neurons fire together: a model in which only firing rates changed reproduced about a quarter of it. Drift was not a loss of organization, because communities far apart in time still agreed well above chance and the stable core persisted. Drift was weaker in macaque premotor cortex and not detected in two small human datasets. With two macaques, small human samples and different brain regions, tasks and recording methods, these data cannot separate species from recording conditions, so whether community stability differs between species remains open.

Running reorganized rather than destabilized communities: modularity did not detectably change, running periods from different parts of a session reproduced the same configuration, still periods before and after running resembled each other, and the new partnerships appeared in held-out spikes. Communities were estimated less reliably during running (Supplementary Note 5), but noise cannot explain a reproducible running configuration or the held-out correlations. These results extend locomotion-dependent reconfiguration of cortical networks [13], brain-wide movement-related activity [4, 5] and state-dependent cortical dynamics [2, 3] to the partnerships among individual neurons.

What is a community in terms of circuits? Two coupled neurons may receive common input, be connected to each other, or both [28]. Communities are probably more than a reflection of common input, because synaptically connected pairs shared a community more often than unconnected pairs at the same distance and with similar tuning, and interneurons of the same type preferred each other as partners. Yet communities regrouped within minutes, much faster than wiring changes, so one anatomical scaffold must support several functional configurations. The running effect in cortex was not explained by the inputs we could measure, although unrecorded neuromodulatory or long-range inputs [3] could drive it; testing them will require perturbations during natural changes in state.

Temporal multiplex tracking does not depend on one algorithm: every method found the stable core, and those that could be scored found the return after running. Methods that maximize reproducibility, such as PCA with *k*-means, suit tracking a population over time, but their groups barely follow anatomy or wiring; community detection on the coupling graph, which we used for this reason, follows both. The learned detector adds most when data are limited: pretrained once across mice, it reproduced the results in unseen mice, worked in short windows and with 30 neurons, and transferred to calcium imaging.

The design is observational. Running covaries with arousal, attention and sensory input, and although the effect replicated, survived firing-rate controls and was separable from pupil-linked arousal and synchrony, experimental control of locomotion will be needed to establish that running itself causes the reorganization (Supplementary Fig. 8 and Supplementary Notes 8 and 9). The engagement effect did not replicate, and the running effect was inconclusive in 25 mice with abnormal histology. The alignment with transcriptomic type rests on one dataset and that with wiring on one mouse. Membership and responses were measured in the same windows, which may inflate how closely a neuron resembles its current community, although the shift towards the earlier response of other neurons limits this concern.

Together, these findings show that the functional organization of neuronal populations is a level of description separate from what neurons are and what they encode. A stable core tied to the animal’s behaviour holds this organization, a flexible periphery regroups with behavioural state, and neurons take on the signals of the community they join. Temporal multiplex tracking offers a way to study how the brain remains both stable and flexible.

## Methods

### Datasets and neuronal recordings

We analysed publicly available recordings from mice, macaques and humans across 14 electrophysiology datasets, together with four calcium-imaging datasets (Extended Data Table 1; Supplementary Table 4). The discovery dataset comprised 99 Allen Brain Observatory Visual Behavior Neuropixels sessions from 52 mice performing a visual change-detection task followed by passive replay of the same image sequence [33]. Only units meeting the quality criteria below were included, and recording periods were divided into consecutive windows with matched stimulus conditions, so that community membership could be compared over time.

### Discovery dataset

We used the Allen Brain Observatory Visual Behavior Neuropixels release [33], accessed through the public release (Supplementary Table 4). Sessions were included if they contained a single natural-image presentation table in which the active task sequence and the passive replay sequence had identical images and omissions. We excluded the first 120 s of the task, omitted flashes, flashes overlapping intervals marked invalid on any probe, and flashes whose following presentation began less than 700 ms later. Ninety-nine sessions from 52 mice met these criteria. The comparison of a shorter cross-context interval with a longer within-task interval (Fig. 2e) requires the last task window to be closer in time to the first replay window than to the first task window; in one session replay began 91 min after the last task window, 41 min later than the interval between its first and last task windows, so this comparison used 98 sessions. Other analyses of the discovery dataset used all 99 sessions unless a further criterion is stated with the analysis.

Units were included if they had good sorting quality, a valid peak channel, presence ratio of at least 0.9, amplitude cutoff of at most 0.1 and inter-spike-interval violations of at most 0.5, and a mean firing rate of at least 0.2 Hz in the first analysis window. Pairs on the same probe separated by less than 80 *µ*m were excluded from all graphs.

### Held-out Allen mice

Held-out sessions were the Allen Visual Behavior Neuropixels sessions without abnormal activity, with at least one visual cortical area, not from pilot mice and from mice not in the main analysis, whose histology was flagged in the hippocampus, thalamus or midbrain (34 sessions, 25 mice; four sessions with flagged cortex were excluded). Units in the flagged structure were removed using the Allen region annotations; all other steps, including quality criteria, windows, methods and behaviour, were those of the main analysis. The two primary hypotheses (negative running and engagement coefficients in the rate-adjusted task model) were tested with exact or 10,000-draw sign-flip tests across mice with Holm correction. A comparison of running and still presentations at matched times was not feasible (Supplementary Note 8).

### Additional datasets

International Brain Laboratory recordings [39] (368 sessions from 124 mice with at least 30 good units after spike sorting) were divided into windows of 87 consecutive task trials and two windows of passive grating presentations, with counts 0–500 ms after stimulus onset in 100-ms bins and conditions defined by stimulus side and contrast. Per-window behaviour was accuracy, the fraction of trials without a response and median reaction time. The Steinmetz et al. recordings [6] (30 sessions from 10 mice) were divided into windows of 90 consecutive task trials or passive presentations, with counts 0–500 ms after stimulus onset in 100-ms bins and conditions defined by the left–right contrast pair. Macaque recordings (12 sessions from 2 animals) were divided into windows of 300 trials aligned to target onset (0–600 ms), with conditions defined by target position. Navigation recordings (217 sessions from 12 mice) were divided into consecutive 1-s segments grouped into 4-min windows. Sleep recordings (15 sessions from 4 mice) were divided into 4-min windows of 1-s segments within wake or within non-REM sleep; REM sleep was excluded because it lasted about 2 min per session. Human recordings (19 sessions from 7 participants; 17 sessions from 14 participants) were divided into consecutive 1-s segments grouped into 2-min windows, with conditions defined by task stage. Sessions required at least 30 units active at 0.2 Hz in the first window.

Allen Visual Coding recordings [54] (sessions of the Brain Observatory stimulus set, which includes natural scenes) were divided into windows of 480 consecutive natural-scene flashes within each of the three natural-scene blocks, excluding flashes overlapping invalid intervals, with counts 0–250 ms after flash onset in 50-ms bins and conditions defined by the image; units met the same quality criteria as for the Visual Behavior data, and per-window running speed was the mean wheel speed.

OpenScope Vision2Hippocampus recordings (25 sessions from 25 mice; one file without units was not used) were divided into 1-s segments locked to the looped stimulus (60 frames from a frame whose index within the loop was a multiple of 60), with counts in ten 100-ms bins and conditions defined by the stimulus block and segment position within the loop; windows were 120 consecutive segments within a block or, for loops longer than 30 s, four complete loops, so that every condition repeated within a window; units met the Visual Coding quality criteria, segments overlapping invalid intervals were excluded, regions were those of each unit’s peak channel and per-window running speed was the mean wheel speed.

For the navigation recordings, speed was computed from the tracked position (60 Hz; gaps interpolated, Gaussian smoothing with s.d. 0.2 s, speeds above 150 cm s*^−^*^1^ removed) and averaged within each window, and spatial occupancy was the histogram of positions in 5-cm bins; the difference in occupancy between two windows was the total-variation distance of their histograms.

Visual Coding functional-connectivity recordings (26 sessions from 26 mice distinct from the natural-scenes release) used the repeated natural movie (30 s, 900 frames, 60 repeats in two blocks): each repeat was cut into 100 consecutive segments of nine frames (about 300 ms), with counts in six 50-ms bins from segment onset and conditions defined by segment position; windows were six consecutive repeats within a block (600 segments, about 3 min), excluding segments overlapping invalid intervals, with at least 50 neurons active at 0.2 Hz in the first window and per-window running speed and pupil area.

For the human working-memory recordings, per-window performance was the response accuracy and median probe-to-response time of trials whose probe fell in the window. Each window was fitted with three equal layers. Coupling was computed as for the Allen data, with circular shifts by whole trials or segments of at least 10 units. The serotonin-stimulation, auditory-cortex and psilocybin recordings, the pupil analysis in the IBL task and the decoding of image identity are described in Supplementary Note 38. The MICrONS and nucleus accumbens recordings are described with their results (Supplementary Notes 11, 30 and 23).

### Functional connectivity and temporal multiplex tracking

Neuronal activity was represented as functional networks in which nodes corresponded to simultaneously recorded neurons and edges represented statistical dependencies between their spike-count fluctuations. Spikes were counted in 100-ms bins, seven bins per flash. Within each window, we subtracted from each neuron’s counts its mean count for each image and within-flash bin. Each neuron’s residual series was then regressed on the summed residual counts of all other included neurons, and coupling was the Pearson correlation of the resulting residuals. The correlation was standardized by the mean and standard deviation of 20 surrogate correlations obtained after circularly shifting each neuron’s series by a random whole number of flashes, with a minimum shift of 14 flashes.

Each window was divided into three consecutive sub-windows (layers), and coupling was estimated separately in each layer. Within a layer, the mean response to each image was subtracted from each neuron’s spike counts (seven 100-ms bins per presentation); each neuron’s residual counts were regressed on the summed residual activity of all other neurons, and the Pearson correlation of the resulting residuals was computed for every pair. This correlation was standardized against 20 surrogates of the same layer, in which each neuron’s counts were circularly shifted by a random whole number of presentations (at least 14 from either end), with the same steps repeated in every surrogate; coupling was (r − surrogate mean)/(surrogate SD + 10*^−^*^9^), and neurons without variance in a layer had zero coupling. In each layer, a graph retained the strongest positive standardized couplings among eligible pairs, up to 5%, 10% (primary) or 20% of eligible pairs. A single partition per window was obtained by maximizing the sum of modularity across the three layers with the Leiden algorithm [27, 30], taking the best of five random starts. Partitions of the same neurons were compared with adjusted mutual information [32]. The chance expectation was the mean over 200 permutations of the second partition’s labels within strata defined by probe and depth tertile on that probe; excess AMI was the observed value minus this expectation.

For the block analysis (Fig. 2), the first 960 eligible task flashes formed an early and a later task block of 480 flashes, and the replay of the later block’s flashes formed the replay block. For the reliability analysis (Fig. 2d), 240-flash blocks were fitted with three 80-flash layers. For the time analysis (Figs. 2e,f and 3f–h), all eligible task flashes were divided into consecutive 480-flash windows (nine per session) and the same flashes in replay into nine matched windows, each fitted with three 160-flash layers, with the neuron set fixed in the first task window. Window times were the centres of each window on the session clock.

Multiplex Leiden optimization [27, 30, 31] was run with the leidenalg package (version 0.12.0) [30] and python-igraph (version 1.0.0) [55], used unchanged. Temporal multiplex tracking consists of fitting communities on temporal layers in every window, comparing them with geometry-matched shuffles, controlling for firing rate and validating them in held-out data. Communities were fitted independently in each recording window, without imposing their identities or number across time. The resulting networks were modular [56, 57] in all 11 datasets tested, with modularity 1.1 to 2.9 times that of degree-preserving rewired networks (Supplementary Note 25).

### Behavioural associations and firing-rate controls

Within each session, excess AMI of all pairs of windows was regressed on the logarithm of the time between window centres (minutes) and an indicator for pairs that crossed task and replay. The primary time-versus-context contrast compared the last task window with the first replay window against the first with the last task window, in sessions where the cross-context gap was shorter than the within-task gap. For the state test, per-window engagement was the rate of earned rewards and running speed the mean wheel speed, both from the session NWB files; the absolute differences between the two windows of a pair entered the model alongside log time and context. Coefficients were averaged within the mouse.

For the firing-rate reference, neurons were assigned to tertiles of their mean firing rate in each window, and these partitions were compared between windows with the same excess AMI and shuffles as the communities. In the rate-adjusted model, the excess AMI of the rate-tertile partitions for the same pair of windows was added as a covariate. Because no rewards are earned during replay, the state model was also fitted to pairs of task windows only, without the context term; the context model was fitted to all pairs without behavioural terms. The same models were fitted for six further methods from the benchmark. For the familiar and novel comparison, sessions were split by the experience level of the image set in the Allen metadata.

For the rate-matched analysis, each neuron’s rate in a window was its mean count per bin, floored at half a spike over the window. For each pair of windows, neurons were ranked by the absolute log ratio of their rates in the two windows; the third with the smallest change and the third with the largest change were each scored with excess AMI, with labels and depth strata restricted to those neurons. The continuous rate-drift covariates were the Spearman correlation of log rates between the two windows and the median absolute log-rate ratio (in the rate-stable model, the median within the rate-stable third). These analyses used multiplex Leiden, Leiden, Infomap, spectral clustering and PCA with *k*-means.

### Arousal, performance and brain areas

Pupil area was the mean area of the fitted pupil ellipse in each window, from the eye-tracking data of the session NWB files. In the joint model of arousal and locomotion, the absolute differences in engagement, running speed and pupil area, and log time, were *z*-scored within session, with rate-order agreement as a covariate for all neurons and without it among the rate-stable third of neurons.

For performance, the reference window of each session was the task window with the highest hit rate; for every other task window, hit rate was regressed on its excess AMI with the reference window, log time from it, its running speed (*z*-scored) and the rate-order agreement with it. For the order in time, community change between consecutive task windows (−excess AMI) was correlated (Spearman) with the absolute change in hit rate over the same, the next and the previous transition.

For brain areas, the neurons of each window in visual cortex, hippocampus, thalamus and midbrain were used; area alignment was the AMI between community labels and area labels, and hippocampus–cortex mixing the fraction of hippocampal–visual cortical neuron pairs in the same group divided by ∑_g_*n*_g_(*n*_g_ − 1)/(*N* (*N* − 1)), the fraction expected for random pairs given the group sizes *n*_g_ (sessions with at least 20 neurons in each). Each measure was regressed across windows of a session on running speed, engagement, pupil area (discovery dataset), window time and the log number of groups, all *z*-scored.

### Time course and temporal order

For the time-course and order analyses, each task window was divided into four consecutive sub-windows of 120 image presentations, coupling was estimated in three layers of 40 presentations with the main estimator, and communities were fitted with the hybrid method (all-data encoder) and with multiplex Leiden, with rate tertiles as the rate reference; the encoder was pretrained without behavioural information, so its training sessions were included. Reward rate, hit rate, running speed and pupil area (blinks removed) were computed for each sub-window. Excess AMI of all pairs of task sub-windows of a session was regressed on log time, the absolute differences in engagement, running speed and pupil area between the two sub-windows and between the sub-windows that preceded each of them, and rate-tertile agreement, with predictors *z*-scored within session; the difference in decay was (*β*_earlier_^pupil^ − *β*_current_^pupil^) − (*β*_earlier_^run^ − *β*_current_^run^), negative when the pupil effect persists relative to the running effect. For the order analysis, community change between consecutive sub-windows (−excess AMI) was correlated (Spearman) with the absolute change in hit rate over the following and the preceding transition, and cross-lagged regressions predicted each change from the other at the previous transition, its own previous value and the changes in running speed and pupil area.

### Spike thinning, noise ceiling and prediction

For spike thinning, the rate of each neuron in each within-context window was its mean count per bin; each count was replaced by a binomial draw with probability equal to the neuron’s lowest rate across those windows divided by its rate in the window, neurons whose lowest rate was below 0.1 Hz were removed from all windows of the session, and coupling, communities and agreement were recomputed with the benchmark settings. The state models were then fitted as in the main analysis (unstandardized) and in the joint model of engagement, running and pupil area (*z*-scored).

For the noise ceiling, every within-context window was split into its odd and even presentations, multiplex Leiden communities were fitted in each half (three layers each), the ceiling was the excess AMI between the two halves of a window, and between-window agreement at the same amount of data was the mean of the two cross-half comparisons of each pair of windows. The share of the ceiling-to-between gap removed by a state variable was 2|*β*|/(ceiling − between), with *β* the coefficient per standard deviation from the half-data model.

For prediction, the absolute difference in running speed, engagement or pupil area of each pair of task windows was predicted by linear regression from log time between the windows, rate-tertile agreement, the Spearman correlation of rates and the median absolute log-rate ratio (baseline), with or without community excess AMI (all variables *z*-scored within session), trained on all mice but one and evaluated on the held-out mouse; the gain was the difference in out-of-sample *R*^2^, averaged over mice.

### Generative rate-only model

For the generative rate-only model, the counts of neuron *i* in each presentation and bin of window *w* were drawn as Poisson with mean *m*_w,i_exp(*z*_i_ − *s*_ii_/2), where *m*_w,i_ is the neuron’s mean count in that window for the same image and bin, and *z* ∼ 𝒩(0,*S*) is shared across neurons and independent across presentations and bins. *S* was obtained by moment matching from the image-adjusted residual covariance *C* and variance *V* : *S*_ij_ = log(1 + *C*_ij_/⟨*m*_i_*m*_j_⟩) and *S*_ii_ = log(1 + (*V* _i_ − ⟨*m*_i_⟩)/⟨*m*_i_^2^⟩), with |*S*_ij_| bounded by √(S_ii_S_jj_) and approximated by its 20 strongest eigenmodes plus a private variance per neuron. In the rate-only model, *S* was estimated once from all task windows of the session; in the full model, which served as a positive control, it was estimated in each window. On synthetic data with known structure and rates as in the Allen data (median 0.43 spikes per 100-ms bin), the generator reproduced the latent covariance and the residual correlations. One simulation per window was passed through the unchanged pipeline, and the state model without the rate covariate was fitted to observed and simulated agreement; the two prespecified hypotheses (observed minus rate-only coefficient negative for running and for engagement) were tested with 10,000-draw sign-flip tests across mice with Holm correction, and the full model was required to reproduce a negative running coefficient.

### Neuronal partner dynamics and independent validation

For single-neuron analyses, partner retention of neuron *i* between partitions *A* and *B* was |*A*_i_ ∩ *B*_i_ \ {*i*}|/|(*A*_i_ ∪ *B*_i_) \ {*i*}|, where *A*_i_ and *B*_i_ are the groups containing *i*, minus the same quantity with the overlap replaced by its expectation under random relabelling, (|*A*_i_| − 1)(|*B*_i_| − 1)/(*N* − 1). Substituting the expected overlap into the ratio approximates the mean Jaccard index under random relabelling. Retention was undefined for a neuron that was alone in its group in both partitions (empty union), and such cases were excluded from averages. For each neuron, retention across pairs of windows in the same context was regressed on log time, the absolute difference in running speed and, in the discovery dataset, the absolute difference in engagement; the running coefficient was averaged within the session and then within the mouse. Regions were taken from the Allen unit annotations and grouped into visual cortex, hippocampus (CA fields, dentate gyrus, subiculum and related areas), thalamus and midbrain. The rate slope of a neuron was the regression slope of its log rate on window running speed. For each pair of windows, ordered by running speed, the merge index was *H*(slow | fast) − *H*(fast | slow), each normalized by the logarithm of the number of groups in the partition being predicted; positive values mean that groups of the faster window each contain several groups of the slower one.

### Validation in held-out spikes

In each Vision2Hippocampus window, every presentation of a condition was assigned to one of two halves by the parity of its occurrence number, so that both halves contained the same stimuli. In each half, condition means were removed over the half, coupling was estimated in three layers as in the benchmark (minimum circular shift of the null, the smaller of 10 presentations and a quarter of a layer) and communities were fitted with multiplex Leiden and spectral clustering; co-fluctuation was the Pearson correlation of the condition-residual counts over all 100-ms bins of the half. For every pair of windows, oriented from the slower to the faster, the partitions of one half classed each valid neuron pair as retained (same group in both windows), lost (same group in the slower window only), gained (faster window only) or never, and the correlations of the other half gave the change Δ*r* = *r*_fast_ − *r*_slow_. The gain contrast was the mean Δ *r* of gained minus never pairs, the loss contrast that of lost minus retained pairs, and the synchrony index their difference; halves were then swapped and the two values averaged, classes with fewer than 50 pairs were skipped, and indices were averaged over window pairs within session and over sessions within mouse. The prespecified hypothesis was a positive synchrony index for multiplex Leiden. Split-half reliability was the excess AMI between the two halves’ partitions of a window, regressed within a session on the window’s running speed. In a post hoc control, the running model was refitted with the split-half reliability of both windows, or with their mean running speed, as additional covariates. The analyses of the stability distribution, switching structure, task and replay windows with identical images and intermediate running speeds (Supplementary Notes 34–37) were specified, with their decision rules, before they were computed and were repeated in held-out mice or a second dataset; the analysis of tied stability values was post hoc.

Core and flexible neurons were defined by cross-validation within each session:

the task windows were split into odd and even windows, and a neuron’s stability in each half was its mean excess partner retention over the pairs of windows within that half. Consistency was the Spearman correlation of the two stabilities across neurons, with ranks residualized on log mean firing rate, area and depth tertile within probe. Neurons in the top and bottom thirds of stability in one half formed the stable core and the flexible group, and in the other half their mean retention per window pair was regressed on log time separation and the standardized difference in running speed; coefficients were averaged over the two directions. Stability over all window pairs was related to network roles (participation coefficient and within-community degree *z*-score in the 10% strongest positive couplings), firing rate, running modulation of firing rate, depth and area by least squares within session. These analyses were specified before they were computed and, like those above, are exploratory analyses of the discovery dataset.

### Benchmarking and self-supervised graph learning

We evaluated 13 community-identification approaches, including graph partitioning, spectral and embedding-based clustering, independent-component assembly detection and learned graph representations [43–50]. Methods were compared using community agreement between adjacent and temporally separated recording windows, with rankings aggregated across datasets.

All methods except ICA assemblies, which used condition-adjusted activity, received the three layer coupling matrices of each window and were fitted independently in every window. Graph methods used the 10% graph of the mean coupling across layers, except multiplex Leiden, which used the three layer graphs. Spectral clustering and non-negative matrix factorization used positive mean coupling as affinity and chose the number of groups by the eigengap (2–12). PCA (eight components of L2-normalized coupling profiles), Laplacian eigenmaps (eight components), UMAP [47] (three components, cosine metric, 15 neighbours) and t-SNE [48] (three components, perplexity 30) were followed by *k*-means with the number of clusters chosen by silhouette (2–12). CEBRA [49], usually applied to time points, was applied here to neurons: it learned an eight-dimensional embedding of each neuron’s coupling profile, with the same neuron in different layers as positive pairs, and the embedding was grouped by *k*-means with the number of clusters chosen by silhouette (2–12). The graph encoders, in contrast, output group memberships directly, without a separate clustering step. The graph encoder learned four soft groups with a self-supervised cross-layer objective. The pretrained encoder took as input for each neuron four node statistics and a random projection of its coupling profile to 32 dimensions, redrawn at every training step so that the model could not memorize neurons, followed by two rounds of message passing (64 hidden units) over the 10% positive graph of the mean of two layers and a softmax over 4 or 12 groups. It was trained to maximize the modularity of the held-out layer’s 10% positive graph, with a collapse penalty as in DMoN [58] (weight 0.1), using AdamW (learning rate 10*^−^*^3^, weight decay 0.01) for 15 epochs over the windows of the training sessions. Mice were split at random, 75% for training and 25% held out. On held-out windows the encoder was applied unchanged, fine-tuned for 100 steps on the window, or trained from random initialization for 100 steps on the window, and its partitions were scored exactly as for the other methods. A second encoder was pretrained with the same architecture, objective and number of gradient steps (19,980) on the windows of the Allen training sessions and of all sessions of the seven other benchmark datasets, sampled uniformly across sessions; the Visual Coding recordings were not used. In the hybrid, the 10% positive graph of the mean coupling used by Infomap was kept, each edge was weighted by the cosine similarity of the two neurons’ soft memberships from the frozen twelve-group encoder, and Infomap (five trials) was run on the weighted graph. For the short-window test, each held-out window was truncated to its first 240 or 120 image presentations, coupling was re-estimated in three equal layers with the same estimator and seeds, and the five graph and embedding methods with the highest benchmark ranks, the frozen encoders and the hybrids were fitted and scored as in the benchmark. ICA assemblies [50] were the Marchenko–Pastur significant components of condition-adjusted activity, with each neuron assigned to its largest-weight assembly. Reliability was the mean excess AMI of adjacent windows in the same context; gap-adjusted agreement was the excess AMI predicted by the within-session time model at the median between-window gap. Methods were ranked within each dataset on both and the ranks averaged. For the comparison with synaptic wiring, every method, together with the learned detector applied unchanged, was fitted in each six-minute MICrONS window from the three layer coupling matrices used for the communities, with the same seeds. Co-membership of each pair was the fraction of windows in which both neurons shared a group. The connected coefficient came from a linear model with presynaptic-neuron fixed effects, in-field and soma distance in 20 quantile bins and orientation and receptive-field differences in 10 bins (missing values as a separate bin); enrichment was this coefficient divided by the mean co-membership of unconnected pairs. Intervals and tests used 2,000 bootstrap resamples of presynaptic neurons, the same resamples for all methods, and differences from multiplex Leiden were Holm-adjusted across the other 13 methods.

### Learned community detector

The encoder had the architecture of the pretrained encoder (12 groups) and was pretrained on the same 74 sessions from 39 Allen mice, with the same steps, seed and optimizer, but with a collapse-penalty weight of 1.0 instead of 0.1. For each window, its soft memberships were averaged over ten random projections of the input, and the most probable group of each neuron was used as the initial partition of multiplex Leiden, which was then optimized exactly as in the main analysis (unweighted 10% graphs of the three layers, five starts, best total modularity).

Candidates were compared on non-behavioural criteria: recovery of planted groups in simulated windows (400 neurons; 4 or 8 groups, in the manner of planted-partition benchmarks [51]; within-group coupling added to symmetric Gaussian noise at signal 0.1–1.0; 10 replicates; mean AMI with the planted partition over signals 0.2–1.0) and reliability (excess AMI of adjacent windows in the same context) in 20 sessions from 19 of the encoder’s training mice. A candidate was eligible if both were within 0.02 of multiplex Leiden. In a first round, candidates built on the original encoder (its consensus partitions, and multiplex Leiden, Leiden or Infomap on graphs weighted by the similarity of encoder memberships) under-segmented planted groups, and none was eligible. In a second round, specified after the first, five candidates were compared (Supplementary Table 3): the original encoder initializing multiplex Leiden, and two retrained encoders, R1 (collapse-penalty weight 1.0) and R2 (the same with a skip connection), each alone (consensus partition) or initializing multiplex Leiden. The eligible candidate with the highest reliability, R1 initializing multiplex Leiden, was selected. The selected method was then applied once, unchanged, to the 25 passive-viewing sessions with hippocampus and scored with the model of that dataset (log time, crossing a block boundary, difference in running speed and rate-tertile agreement).

### Summary of methods (Fig. 8h)

Every method was refitted on the same presentation sets. The columns used the SST optotag (22 mice), the running model (52 mice), the consistency of partner retention between odd and even windows (48–52 mice), the return index (Visual Coding, 19 mice) and the repeat index (15 mice); dashes mark cases in which Infomap returned a single group. In the summary columns, a tick marks a value of at least 90% of that of multiplex Leiden (anatomy and synapses, both; reproducibility), a significant stable core, or significant return and repeat with a running effect whose CI excludes zero. The small-data column marks methods that were reliable in every mouse with windows of 120 presentations and with 30 neurons, and the no-retraining column marks pretrained methods that reproduced the running effect in unseen mice. For synapses, ICA assemblies had a smaller coefficient than multiplex Leiden but a larger enrichment relative to chance, and carry no arrow. In Fig. 8d, reliability was 0.33 for both methods (paired difference *P* = 0.86); in Fig. 8e, the running coefficients were −0.021 (multiplex Leiden) and −0.019 (learned detector) per cm s*^−^*^1^.

### Response-profile clusters, anatomy and cell identity

Response-profile clusters were computed for the same neurons and windows as the communities of the discovery dataset. In each window, a neuron’s profile was its mean spike count to each image, in seven 100-ms bins after image onset, using the images shown in every window of the session, *z*-scored across the profile; neurons with flat profiles (no spikes to any kept image) formed an additional group, not counted among the k clusters. Profiles were clustered with *k*-means (ten initializations), with as many clusters as multiplex Leiden communities in the same window or, as a secondary analysis, with the number of clusters chosen by the silhouette score between two and twelve. Agreement between response clusters of different windows was analysed with the same within-session model as for communities. Alignment of each grouping with brain area (visual cortex, hippocampus, thalamus and midbrain), depth tertile within probe, preferred image and firing-rate tertile was measured with AMI, and each method was compared with multiplex Leiden by within-mouse sign-flip tests with Holm correction across methods. Cell identity was evaluated using optotagged SST and VIP interneurons [33] in sessions with at least five tagged neurons (40 sessions from 22 Sst-Cre mice; 9 sessions from 8 of 11 Vip-Cre mice): the excess AMI between the tag and each grouping, using the probe- and depth-preserving shuffle, the spread of tagged neurons across groups, and the leave-one-mouse-out prediction of the tag by logistic regression from anatomy, firing rate, response shape, the pretrained encoder’s node representation and network-role features (participation coefficient, within-community degree, coupling strength, share of links to other areas, stability and running sensitivity of community membership). These analyses and their decision rules were specified before they were computed; because they used the discovery dataset, they are exploratory, and the confirmatory tests in independent data are those of Supplementary Table 1 (results in Supplementary Note 11).

In the Allen recordings, cohesion of tagged neurons was the mean co-membership across the task windows of tagged–tagged pairs minus tagged–untagged pairs, compared with 1,000 permutations of the tag within probe and depth strata, for all units and for visual-cortex units only. Transcriptomic identity was analysed in the two-photon recordings of ref. [34] (four mice, 17 sessions, 178–868 neurons per session; 1,429 interneurons assigned to the Pvalb, Sst, Vip, Lamp5 and Sncg subclasses). Deconvolved activity (about 4.3 Hz) was divided into consecutive 6-min windows within each stimulus block (three 2-min layers); the mean response to each stimulus identity at each frame lag up to 2 s was subtracted; coupling and multiplex Leiden communities were computed as for the Neuropixels data, with neuron pairs closer than 20 *µ*m excluded. Running was the fraction of frames with wheel speed above threshold, and the running model included block membership, the time gap within a block, stimulus type and rate-tertile agreement. Alignment with subclass was the adjusted mutual information between subclass labels and the communities of each window, averaged over windows, expressed as a *z*-score against 1,000 permutations of the labels within depth tertiles, or within depth tertiles and quadrants of the imaging field; a pair model regressed co-membership on same-subclass membership, distance bins (50 *µ*m) and same depth tertile. Response-profile clusters were obtained by *k*-means on each neuron’s mean response to the 36 grating conditions, with as many clusters as communities in each window. Sessions were combined by sign-flip tests and results are reported per mouse. The decision rule (significant with at least three of four mice positive under the position-controlled null, and communities exceeding matched clusters, for both detection methods) was specified before these tests were computed; the analyses are exploratory.

For optotagging, the Allen sessions from Sst-IRES-Cre and Vip-IRES-Cre mice crossed with a channelrhodopsin reporter were used. Light levels were calibrated per session, and the 10-ms pulses at each session’s highest level (50 per session) were analysed. A neuron was tagged if its rate 1–9 ms after pulse onset was at least twice its rate in the 20 ms before onset and at least 10 Hz, and exceeded the baseline rate across pulses (one-sided Wilcoxon signed-rank test, *P* < 0.01). Tagged neurons were matched to the Allen unit table by probe and depth. Tagged and untagged neurons were compared on the running coefficient of partner retention, as a difference of session means averaged within mouse; untagged neurons within 100 *µ*m of a tagged neuron on the same probe were compared with the remaining untagged neurons.

### Encoding model, membership change, coupling and probe motion

A ridge-regularized linear encoding model was fitted to each neuron’s z-scored spike counts in 100-ms bins over task windows 2–9. It had kernels for image flashes, image changes (0–0.9 s), hits (0–0.3 s), licking (lick-bout onset, −0.4 to 1.1 s, and lick rate) and reward (0–1.9 s), plus running speed, pupil area and window. The ridge penalty was chosen per neuron (10*^−^*^1^ to 10^5^) by five-fold cross-validation over contiguous blocks. The model was used in two ways. To separate licking from reward, running speed, pupil area and window were treated as nuisance terms; kernel concentration in communities was compared with random groups matched in size, probe and depth, and the separation of licking and reward communities was the within- minus cross-signal Fisher z of odd–even profile correlations. To relate stability to sensory and behaviour-related signals, running speed and pupil area were instead part of the behaviour set (with licking), and flash, image change and hit formed the sensory set; the unique variance of a set was the cross-validated R^2^ on held-out folds of the full model minus that of the model without the set, at the same penalty. To follow communities across membership change, communities of each window were matched between windows by Hungarian assignment on the Jaccard index, and the response profile of each matched community, computed from each window’s own members and events, was compared between joiners, leavers, stayers, turnover-matched random groups and the earlier members followed as a fixed set. For each neuron that switched from community A to community B, the change in its similarity to the earlier response of B’s continuing members was compared with that for a control community whose earlier response had initially been equally similar to the neuron (difference ≤ 0.1); this was repeated with communities and responses from separate halves of the presentations, with PCA and k-means groups, with the neuron’s rate change and mean rate as covariates, and in neurons whose rate changed by less than 20%. Coupling within and between structures was the mean coupling z over all neuron pairs in each window, related to running within sessions with the covariates of the community model. Probe motion was measured as the median over units of the absolute change in mean log spike amplitude between sets of spikes, validated against the direct drift estimate of IBL spike sorting. Details are given in Supplementary Notes 26–29.

For the rest–run–rest analysis (Fig. 3a–e and Supplementary Note 15), the running (*>*10 cm s*^−^*^1^) and still (*<*2 cm s*^−^*^1^) thresholds were fixed before analysis, with a gap between them so that the two sets did not overlap in speed (intermediate speeds, Supplementary Note 37), and each running presentation was matched to the nearest still presentations before and after it in the same stimulus block; activity in Fig. 3b is *z*-scored in 30-presentation bins and coupling similarity is the Pearson correlation across pairs. Event-aligned responses (Fig. 5h,i) used image changes on hit trials, image flashes (a repeated image with no change within two flashes), lick-bout onsets (the first lick after at least 1 s without licking, outside 2 s after reward) and earned rewards in task windows 2–9; bins in the 50-ms gaps of the flash grid were interpolated for display. In Fig. 7, responses were population-centred, joiners and leavers were compared as size-matched groups over all window pairs, and turnover-matched random groups consisted of the stayers plus stratum-matched random replacements for the joiners (Jaccard index with the previous window in the example of Fig. 7a: 0.66, 0.67 and 0.69). The coupling coefficients of Fig. 4i,j were adjusted for reward rate, time and firing rate, and the analyses of Fig. 4 used multiplex Leiden at 10% graph density.

### Statistical analysis

For the principal electrophysiological analyses, estimates were aggregated within animals or participants before inference, rather than treating neurons, recording windows or neuronal pairs as independent observations. Calcium-imaging analyses used the units specified for each test (sessions from four mice in the transcriptomic dataset, presynaptic neurons within one mouse in MICrONS) and are interpreted within those sampling limits. Estimates were aggregated within sessions and then within subjects, with each subject contributing equally. Unless otherwise indicated, 95% confidence intervals were obtained using 10,000 bootstrap resamples of subjects, and significance was assessed using exact or Monte Carlo sign-flip tests. Holm correction was applied when two primary hypotheses were tested within the same analysis family. Confirmatory analyses were specified before evaluation of the corresponding datasets, whereas additional analyses were identified as exploratory or post hoc (Supplementary Table 1). Subject-level results underlying each figure panel are provided in Supplementary Data 1, and additional details of secondary analyses in Supplementary Note 38.

## Data availability

All electrophysiological recordings analysed in this study are publicly available through the DANDI Archive and the IBL public data service. The datasets encompass recordings from mice, macaques and humans across different experimental conditions. Dataset names, repositories and accession identifiers are provided in Supplementary Table 4. The calcium-imaging datasets were obtained from their public releases [34, 35, 52]; MICrONS functional data were obtained from the DANDI Archive (dataset 000402) and connectomic tables from the public CAVE release (materialization 1926) [36, 37]. Subject-level source data underlying the figures and statistical analyses are provided in Supplementary Data 1.

## Code availability

The code for temporal multiplex tracking, the learned detector and all analyses will be released in a public repository upon publication.

## Acknowledgements

This work was supported by the Lighthouse Partnership Project with the Wyss Center for Bio and Neuroengineering.

## Author contributions

C.L.A. conceived the analysis framework, developed the methods, performed the analyses and wrote the first draft of the manuscript. N.A. selected the datasets. N.A. and C.B. defined the biological questions and supervised the work. J.B. and A.K. contributed to the validation of the analyses. All authors contributed to the interpretation of the results, reviewed and edited the manuscript, and approved the final version.

## Extended Data

**Extended Data Fig. 1.**
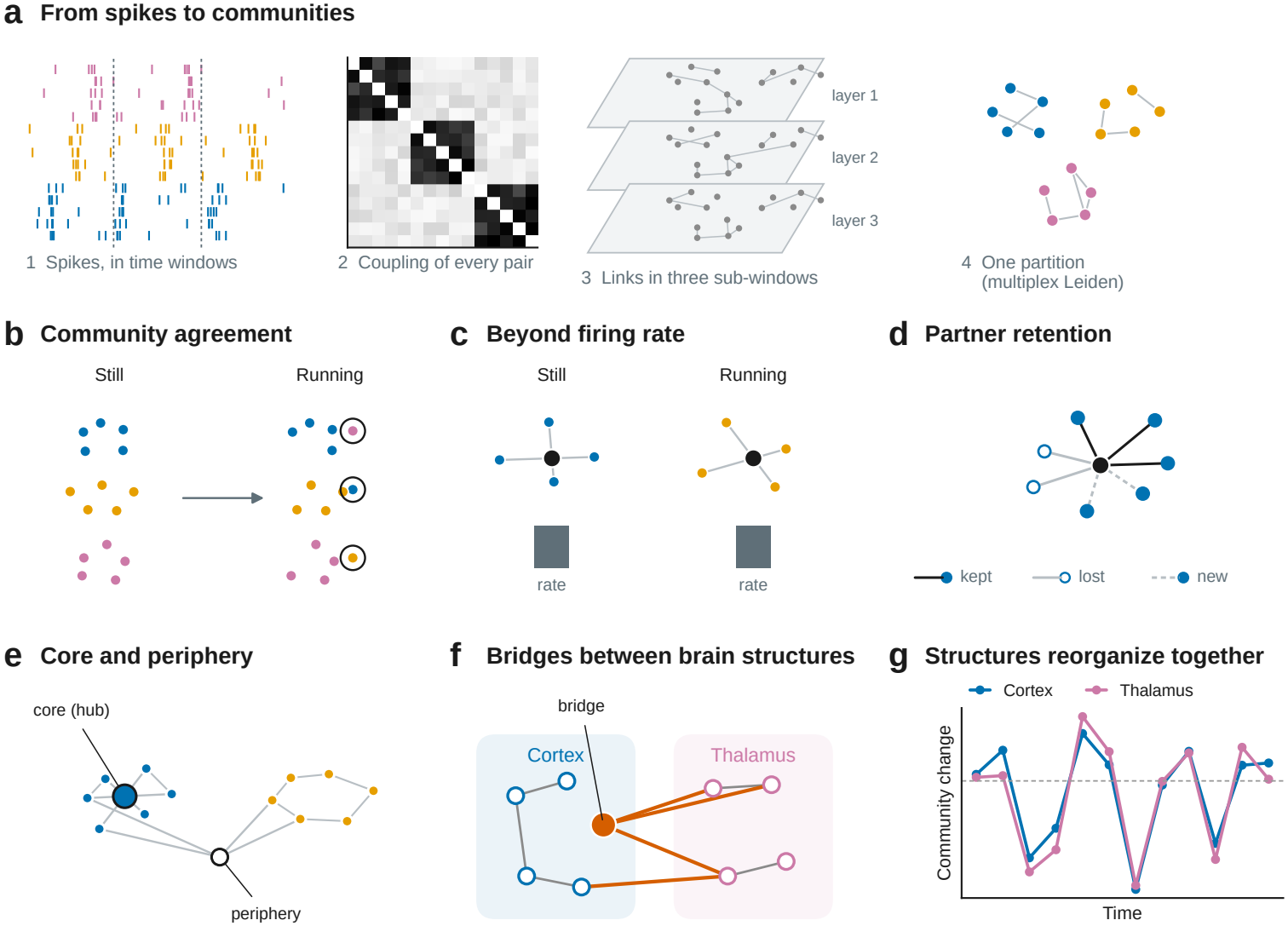
Network measures used in this study (schematic). **a,** From spikes to communities: spikes of simultaneously recorded neurons in consecutive time windows (about 6 min, spike counts in 100-ms bins) (1); coupling of every pair beyond the shared response to the images (2); the strongest positive couplings, up to 10% of eligible pairs, are kept as links, separately in three consecutive sub-windows, giving three layers (3); multiplex Leiden finds one partition across the three layers: communities, groups of neurons more linked to each other than to the rest (4). **b,** Community agreement: the same neurons grouped in two windows. Agreement (excess AMI) is the observed AMI minus its mean under a shuffle that keeps each neuron’s probe and depth tertile; it is 0 if the groupings are no more similar than the shuffle and, for identical groupings, 1 minus the shuffle mean. Circled neurons changed the community. **c,** A neuron can keep its firing rate but change its partners; the main effects are tested beyond firing rate. **d,** Partner retention: group-mates shared between two windows as a fraction of all distinct group-mates in either window, relative to chance. **e,** Core neurons are hubs inside their community (high within-community degree); peripheral neurons spread their links over communities (high participation coefficient). **f,** Regional participation: how evenly a neuron’s links are spread over brain structures; a bridge has many links that reach other structures. **g,** Structures reorganize together: changes in communities beyond those predicted by time and behaviour co-vary across structures.

**Extended Data Fig. 2.**
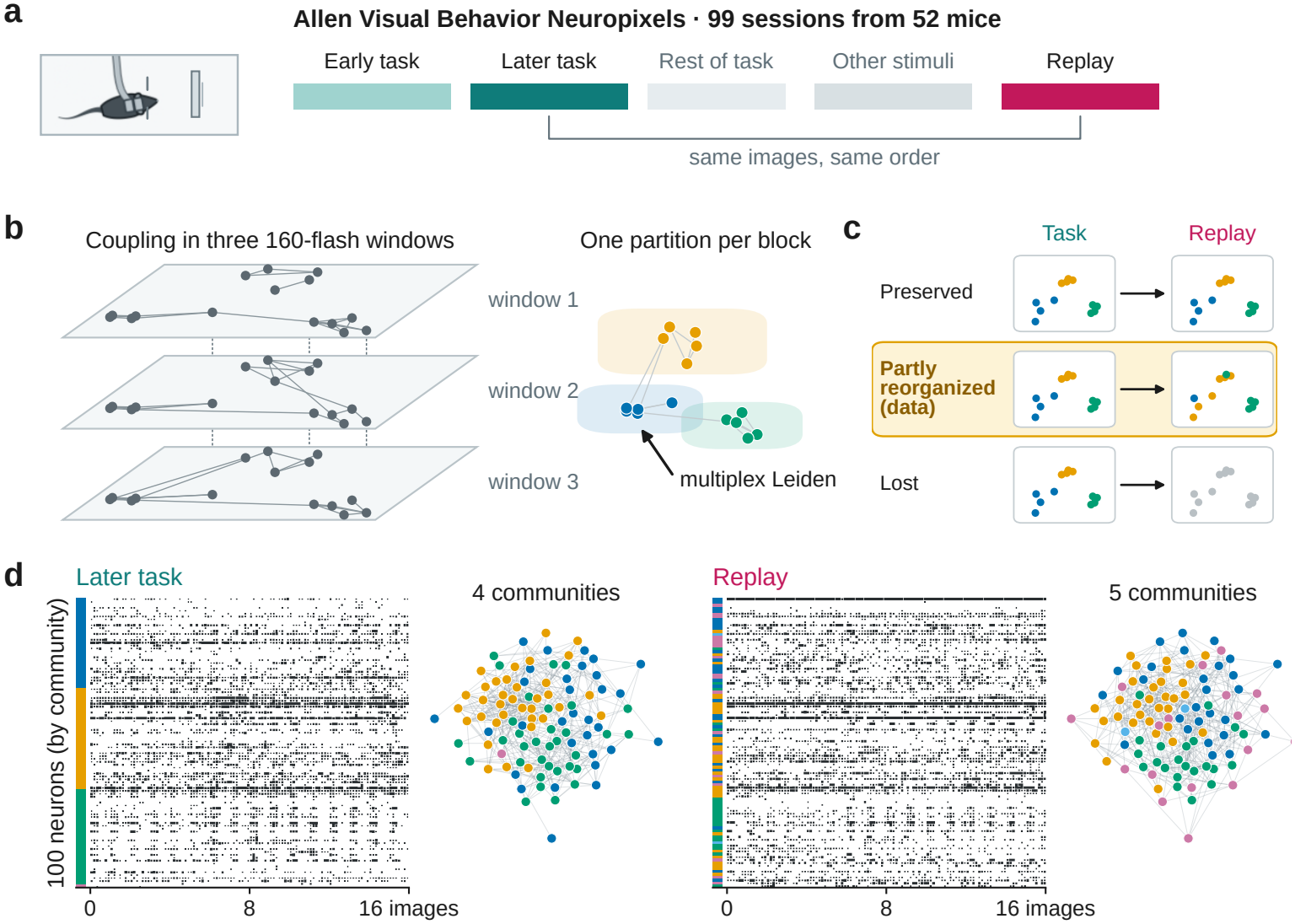
Study design and communities in an example session. **a,** Allen Visual Behavior Neuropixels design: early and later blocks of the change-detection task, followed by other stimuli and a passive replay of the same images in the same order. **b,** Coupling between neurons is measured in three consecutive windows of 160 image presentations; multiplex Leiden finds one partition per block across the three layers. **c,** Possible outcomes from task to replay: communities preserved, partly reorganized or lost. The data correspond to partial reorganization. **d,** One session: spikes of 100 neurons over 16 image presentations of the later task block (left) and during replay (right), ordered by the communities of the later task block (coloured bars), with the network of the strongest couplings coloured by community in each block.

**Extended Data Fig. 3.**
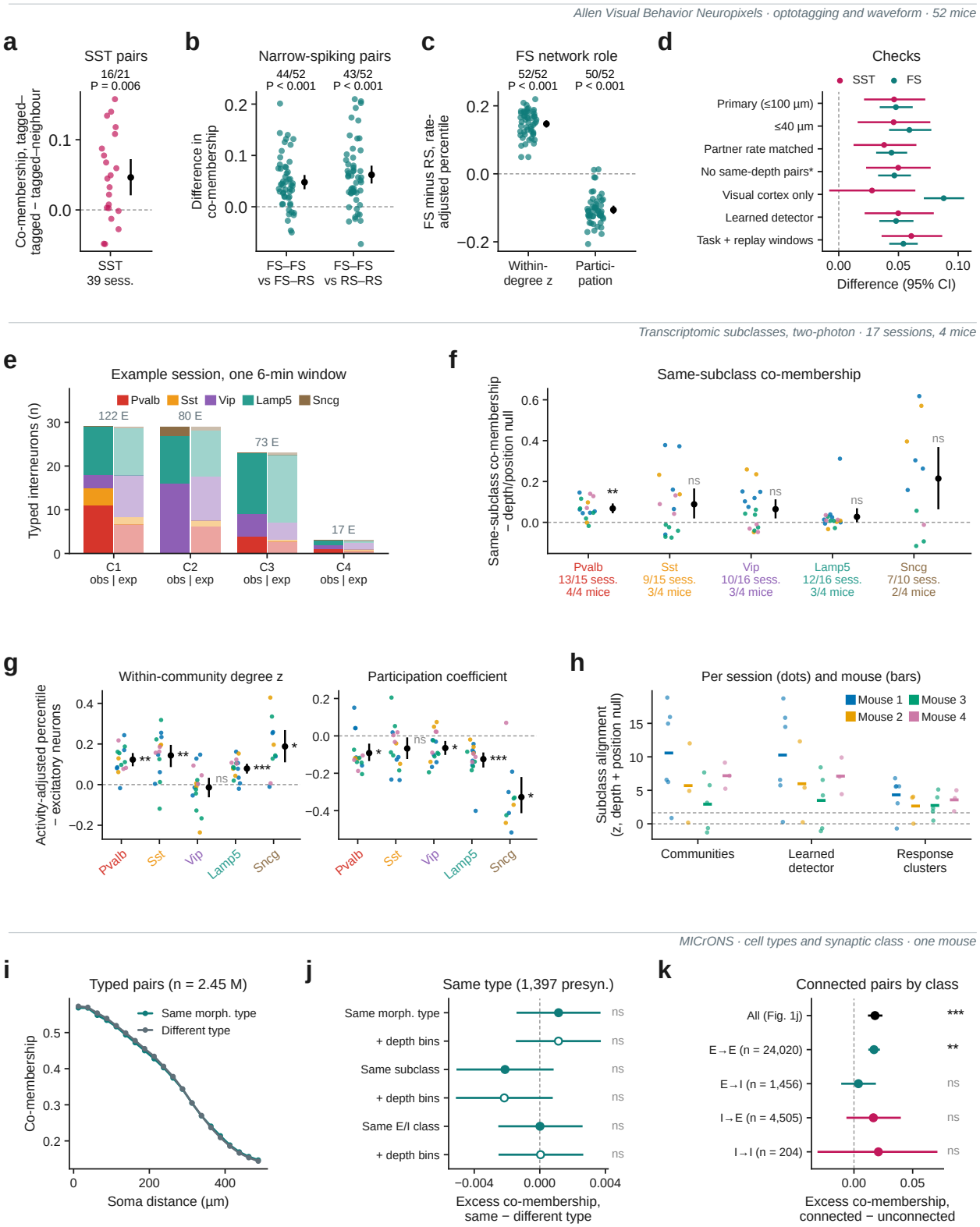
Cell identity and network roles of community members. **a–d,** Allen Visual Behavior Neuropixels. **a,** Fraction of nine task windows in which two SST-optotagged neurons share a community, minus that of a tagged neuron and an untagged neighbour (same probe and structure, depth difference *≤*100 *µ*m, matched in 20-*µ*m bins); 21 mice, 39 sessions with at least five tagged neurons and at least one probe-, structure- and depth-matched stratum containing both a tagged–tagged and a tagged–untagged pair. **b,** Co-membership of pairs of narrow-spiking, putative fast-spiking (FS; trough-to-peak *<*0.4 ms) units minus that of FS–RS pairs (left) and of RS–RS pairs (right); 52 mice. **c,** Within-community degree *z* and participation coefficient of FS minus RS units, as percentiles after regressing out firing rate; 52 mice. **a–c,** Points, mice; black, mean and 95% bootstrap CI; numbers, mice in the direction of the mean and Holm-adjusted *P* . **d,** Secondary checks (mean, 95% CI); *post hoc. **e–h,** Transcriptomic interneuron subclasses (two-photon, visual cortex; 17 sessions, 4 mice). **e,** Example window (subclass AMI nearest the session median): typed interneurons per community, observed and expected from depth and position (light); E, excitatory neurons. **f,** Same-subclass co-membership minus its depth- and position-null expectation; numbers, positive sessions and mice with the same sign. **g,** Activity-adjusted within-community degree *z* and participation coefficient relative to excitatory neurons. **f,g,** Points, sessions coloured by mouse; black, mean and 95% session-bootstrap CI. **h,** Subclass alignment (*z*) per session and mouse for communities, the learned detector and response clusters; dashed line, *z* = 1.645. **i–k,** MICrONS (one mouse). **i,** Co-membership by soma distance, same versus different morphological type. **j,** Excess co-membership of same-type pairs beyond distance, tuning and connection, without (filled) and with (open) soma-depth bins. **k,** Excess co-membership of connected over unconnected pairs by presynaptic*→*postsynaptic class, for pairs with both neurons typed (2.45 of 2.51 million pairs, including 30,185 of the 30,542 connected pairs); *n*, connected pairs. **j,k,** Lines, 95% bootstrap CIs over presynaptic neurons. All analyses are exploratory. Two-sided sign-flip tests over mice (**a–c**; Holm over six tests: the five shown and the VIP pair test) or over sessions (**f,g**; 4 mice; Holm within panel); bootstrap tests within one animal (**j**, Holm over three; **k**, over four). \**P* < 0.05, \*\**P* < 0.01, \*\*\**P* < 0.001; ns, not significant. AMI, adjusted mutual information; CI, confidence interval; RS, regular-spiking; SST, somatostatin; VIP, vasoactive intestinal peptide.

**Extended Data Fig. 4.**
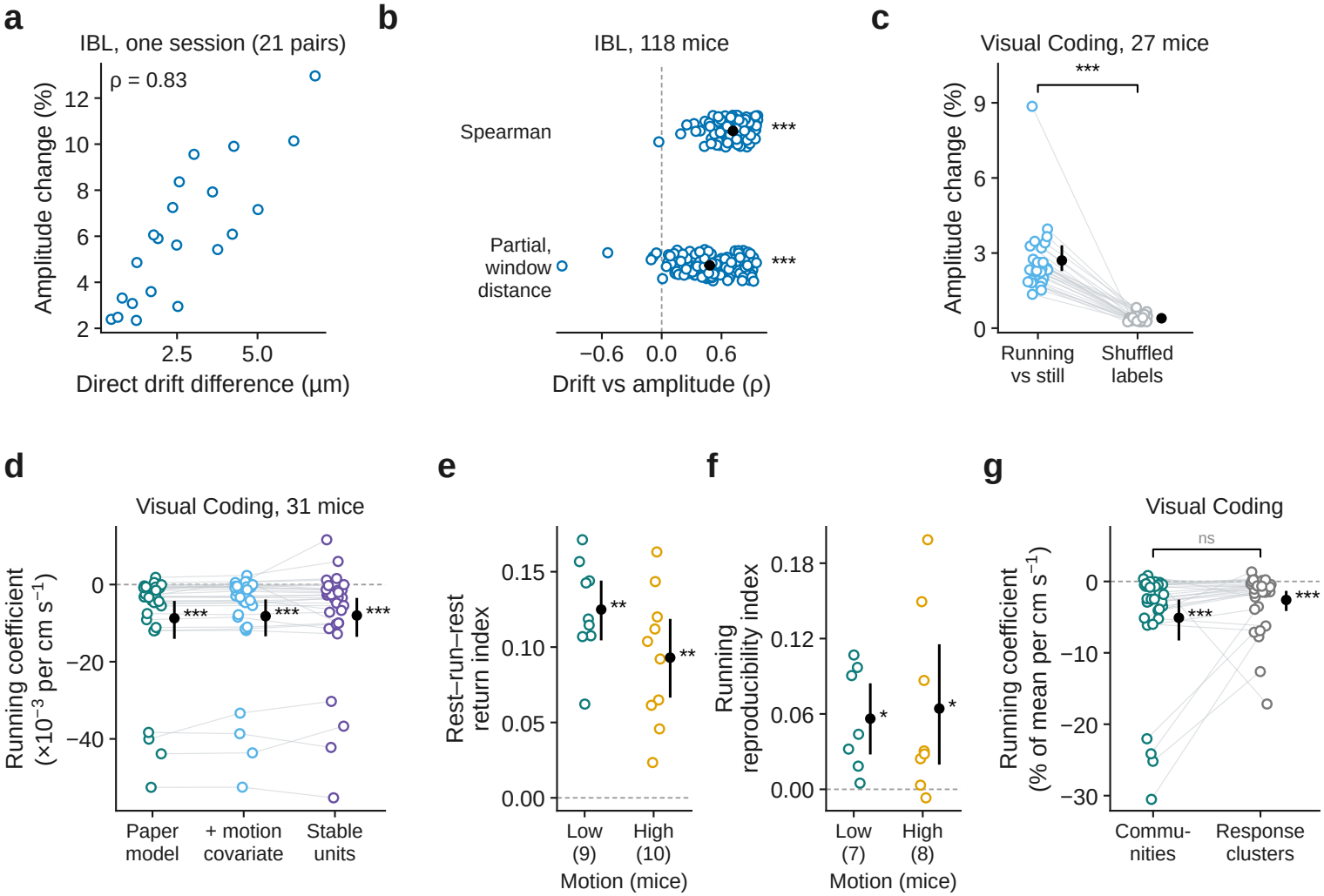
Probe motion does not explain running-related reorganization. Visual Coding recordings do not include a direct drift estimate, so motion was measured with an amplitude-change proxy: the median over units of the absolute change in each unit’s mean log spike amplitude between two sets of spikes (0.01 log units, about 1% amplitude change). The proxy was validated in IBL recordings, which include the direct drift estimate of spike sorting. **a,** One IBL session: direct drift difference against amplitude change between pairs of 6-min task windows. **b,** Within-session Spearman correlation between direct drift and the proxy (118 mice, 355 sessions; mean *ρ* = 0.72, 117 of 118 mice positive) and the same correlation partialled on the distance between windows (*ρ* = 0.48, 113 of 118). **c,** Amplitude change between running (*>*10 cm s*^−^*^1^) and still (*<*2 cm s*^−^*^1^) flashes in Visual Coding, against the same comparison with shuffled running labels (27 mice; excess 0.023 log units, about 2%). **d,** Running coefficient of the community model without and with the amplitude proxy as a covariate, and with the covariate in communities restricted to the half of units with the most stable amplitudes (31 mice; *−*0.0087, *−*0.0082 and *−*0.0080 per cm s*^−^*^1^; the covariate moved the coefficient 6% towards zero). **e,f,** Rest–run–rest return index (**e**) and running reproducibility index (**f** ) in mice whose running-related amplitude change was below (low) or at or above (high) the median (low 9 and high 10 mice for return, 7 and 8 for reproducibility, the median mouse in the high group; return: low +0.125, 9 of 9 mice positive; reproducibility: low +0.056, 7 of 7). **g,** Running coefficient relative to mean agreement for communities and for response-profile clusters with the same number of groups (31 mice; *−*5.1% and *−*2.6% per cm s*^−^*^1^; difference *P* = 0.06). Points represent mice (window pairs in a); lines connect paired estimates; black points and error bars show means and 95% mouse-bootstrap CIs. Two-sided sign-flip tests across mice: \**P* < 0.05, \*\**P* < 0.01, \*\*\**P* < 0.001; ns, not significant. The prespecified tests in **d** (with covariate), **e** and **f** (low motion) remain significant after Holm correction over the three (all Holm-adjusted *P ≤* 0.016). **Abbreviations:** AMI, adjusted mutual information; CI, confidence interval; IBL, International Brain Laboratory.

**Extended Data Fig. 5.**
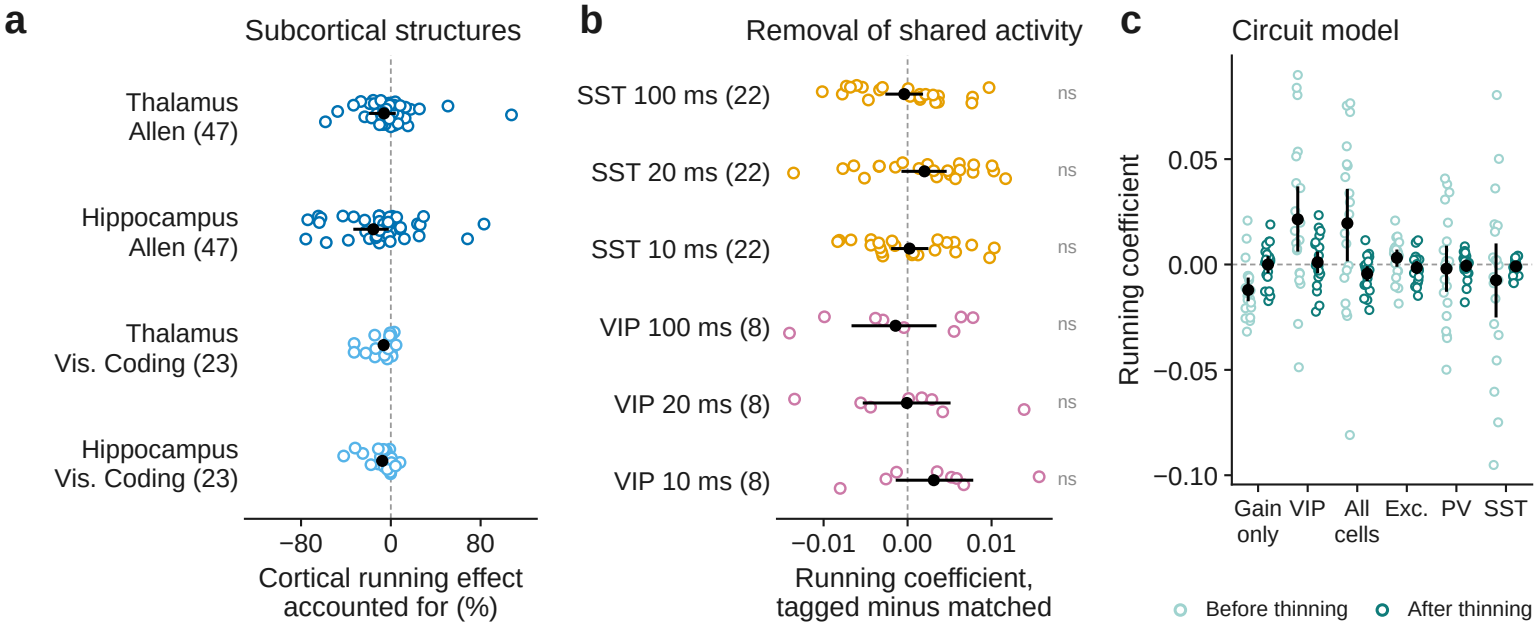
The cortical running association persists after accounting for measured subcortical community changes and shared interneuron activity. **a,** Change in the cortical running coefficient when thalamic or hippocampal community agreement is added to the model, in Allen (47 mice) and Visual Coding (23 mice); 0% means no part of the cortical effect is accounted for by the other structure. **b,** Removal of shared activity: running coefficient after removing activity shared with optotagged SST (22 mice) or VIP (8 mice) interneurons, minus the coefficient after removing rate-matched untagged neurons, at 100-ms (primary; SST P = 0.74, VIP P = 0.62), 20-ms and 10-ms resolution. **c,** Circuit model: running coefficient adjusted for rate-tertile agreement for each simulated mechanism (20 simulated mice each), before and after spike thinning. Points represent mice; black points and error bars show means and 95% mouse-bootstrap CIs. Two-sided sign-flip tests. **Abbreviations:** CI, confidence interval.

**Extended Data Table 1.** Datasets included in the study. Overview of the electrophysiological recordings and experimental conditions. The electrophysiology datasets comprise 942 sessions from 330 mice, two macaques and 21 human participants in two cohorts; calcium-imaging datasets are listed separately. Values indicate sessions (subjects) meeting the inclusion criteria. For the serotonin recordings, values are given for SERT-Cre and Cre-negative mice, respectively; the human values refer to two separate cohorts. Data sources and selection criteria are provided in Supplementary Table 4 and the Methods. **Abbreviations:** IBL, International Brain Laboratory; NREM, non-rapid eye movement; SERT-Cre, serotonin transporter Cre-driver mouse line.

| **Dataset** | **Sessions (subjects)** | **Experimental condition** |
|---|---|---|
| Allen Visual Behavior Neuropixels [33] | 99 (52) | Visual change detection and passive replay |
| Independent Allen recordings | 34 (25) | Visual task; region-specific histological exclusions |
| Allen Visual Coding Neuropixels [54] | 31 (31) | Passive natural scenes and running |
| Allen Visual Coding functional connectivity | 26 (26) | Repeated natural movie and running |
| OpenScope Vision2Hippocampus | 25 (25) | Visual stimulation; hippocampal and cortical recordings |
| Mouse navigation | 217 (12) | Freely moving spatial navigation |
| OpenScope psilocybin | 19 (10) | Visual task with pharmacological intervention |
| Auditory cortex | 10 (4) | Passive tones, running and pupil recordings |
| IBL brain-wide recordings [39] | 368 (124) | Visual decision-making and passive stimulation |
| IBL serotonin stimulation [40] | 18 (6); 2 (1) | SERT-Cre and Cre-negative mice; stimulation during decision-making |
| Steinmetz et al. [6] | 30 (10) | Visual contrast discrimination |
| Wakefulness and sleep | 15 (4) | Hippocampal and cortical recordings during wakefulness and NREM sleep |
| Macaque premotor cortex | 12 (2) | Delayed reaching |
| Human medial temporal lobe | 19 (7); 17 (14) | Two working-memory tasks |
| **Total, electrophysiology** | **942** | 330 mice, 2 macaques, 2 human cohorts |
| *Calcium imaging (not included in the electrophysiology total)* |  |  |
| Mouse visual cortex with transcriptomic types [34] | 17 (4) | Two-photon imaging; interneuron subclasses by in situ sequencing |
| Mouse barrel cortex with transcriptomic types [35] | 88 fields (7) | Two-photon imaging; decoded transcriptomic types |
| MICrONS [36, 37] | 19 scans (1) | Two-photon imaging and electron-microscopic reconstruction |
| Nucleus accumbens [52] | 24 mice | Calcium imaging; transfer of the learned detector |

## References

[1] Niell, C. M. & Stryker, M. P. Modulation of visual responses by behavioral state in mouse visual cortex. Neuron 65, 472–479 (2010).

[2] Vinck, M., Batista-Brito, R., Knoblich, U. & Cardin, J. A. Arousal and locomotion make distinct contributions to cortical activity patterns and visual encoding. Neuron 86, 740–754 (2015).

[3] McGinley, M. J. et al. Waking state: rapid variations modulate neural and behavioral responses. Neuron 87, 1143–1161 (2015).

[4] Stringer, C. et al. Spontaneous behaviors drive multidimensional, brainwide activity. Science 364, eaav7893 (2019).

[5] Musall, S., Kaufman, M. T., Juavinett, A. L., Gluf, S. & Churchland, A. K. Single-trial neural dynamics are dominated by richly varied movements. Nature Neuroscience 22, 1677–1686 (2019).

[6] Steinmetz, N. A., Zatka-Haas, P., Carandini, M. & Harris, K. D. Distributed coding of choice, action and engagement across the mouse brain. Nature 576, 266–273 (2019).

[7] Deitch, D., Rubin, A. & Ziv, Y. Representational drift in the mouse visual cortex. Current Biology 31, 4327–4339 (2021).

[8] Marks, T. D. & Goard, M. J. Stimulus-dependent representational drift in primary visual cortex. Nature Communications 12, 5169 (2021).

[9] Harris, K. D. Neural signatures of cell assembly organization. Nature Reviews Neuroscience 6, 399–407 (2005).

[10] Humphries, M. D. Spike-train communities: finding groups of similar spike trains. Journal of Neuroscience 31, 2321–2336 (2011).

[11] Okun, M. et al. Diverse coupling of neurons to populations in sensory cortex. Nature 521, 511–515 (2015).

[12] Pérez-Ortega, J., Alejandre-Garcıa, T. & Yuste, R. Long-term stability of cortical ensembles. eLife 10, e64449 (2021).

[13] Clancy, K. B., Orsolic, I. & Mrsic-Flogel, T. D. Locomotion-dependent remapping of distributed cortical networks. Nature Neuroscience 22, 778–786 (2019).

[14] Umbach, G., Tan, R., Jacobs, J., Pfeiffer, B. E. & Lega, B. Flexibility of functional neuronal assemblies supports human memory. Nature Communications 13, 6162 (2022).

[15] Watts, D. J. & Strogatz, S. H. Collective dynamics of ‘small-world’ networks. Nature 393, 440–442 (1998).

[16] Barabasi, A.-L. & Albert, R. Emergence of scaling in random networks. Science 286, 509–512 (1999).

[17] Albert, R. & Barabasi, A.-L. Statistical mechanics of complex networks. Reviews of Modern Physics 74, 47–97 (2002).

[18] Newman, M. E. J. The structure and function of complex networks. SIAM Review 45, 167–256 (2003).

[19] Boccaletti, S., Latora, V., Moreno, Y., Chavez, M. & Hwang, D.-U. Complex networks: structure and dynamics. Physics Reports 424, 175–308 (2006).

[20] Girvan, M. & Newman, M. E. J. Community structure in social and biological networks. Proceedings of the National Academy of Sciences USA 99, 7821–7826 (2002).

[21] Fortunato, S. Community detection in graphs. Physics Reports 486, 75–174 (2010).

[22] Fortunato, S. & Hric, D. Community detection in networks: a user guide. Physics Reports 659, 1–44 (2016).

[23] Bullmore, E. & Sporns, O. Complex brain networks: graph theoretical analysis of structural and functional systems. Nature Reviews Neuroscience 10, 186–198 (2009).

[24] Rubinov, M. & Sporns, O. Complex network measures of brain connectivity: uses and interpretations. NeuroImage 52, 1059–1069 (2010).

[25] Sporns, O. & Betzel, R. F. Modular brain networks. Annual Review of Psychology 67, 613–640 (2016).

[26] Bassett, D. S. & Sporns, O. Network neuroscience. Nature Neuroscience 20, 353–364 (2017).

[27] Mucha, P. J., Richardson, T., Macon, K., Porter, M. A. & Onnela, J.-P. Community structure in time-dependent, multiscale, and multiplex networks. Science 328, 876–878 (2010).

[28] Cohen, M. R. & Kohn, A. Measuring and interpreting neuronal correlations. Nature Neuroscience 14, 811–819 (2011).

[29] de la Rocha, J., Doiron, B., Shea-Brown, E., Josic, K. & Reyes, A. Correlation between neural spike trains increases with firing rate. Nature 448, 802–806 (2007).

[30] Traag, V. A., Waltman, L. & van Eck, N. J. From Louvain to Leiden: guaranteeing well-connected communities. Scientific Reports 9, 5233 (2019).

[31] Kivela, M., et al. Multilayer networks. Journal of Complex Networks **2**, 203–271 (2014).

[32] Vinh, N. X., Epps, J. & Bailey, J. Information theoretic measures for clusterings comparison: variants, properties, normalization and correction for chance. Journal of Machine Learning Research 11, 2837–2854 (2010).

[33] Bennett, C. et al. Map of spiking activity underlying change detection in the mouse visual system. Cell 189, 4775–4791.e13 (2026).

[34] Bugeon, S. et al. A transcriptomic axis predicts state modulation of cortical interneurons. Nature 607, 330–338 (2022).

[35] Condylis, C., Ghanbari, A., Manjrekar, N. et al. Dense functional and molecular readout of a circuit hub in sensory cortex. Science 375, eabl5981 (2022).

[36] MICrONS Consortium. Functional connectomics spanning multiple areas of mouse visual cortex. Nature 640, 435–447 (2025).

[37] Ding, Z. et al. Functional connectomics reveals general wiring rule in mouse visual cortex. Nature 640, 459–469 (2025).

[38] Wang, E. Y., Fahey, P. G., Ding, Z., Papadopoulos, S. et al. Foundation model of neural activity predicts response to new stimulus types. Nature 640, 470–477 (2025).

[39] International Brain Laboratory. A brain-wide map of neural activity during complex behaviour. Nature 645, 177–191 (2025).

40. Meijer, G. T., et al. Serotonin modulates neural dynamics in a subspace orthogonal to the choice space. Preprint at bioRxiv (2025).

[41] Rubin, D. B., Van Hooser, S. D. & Miller, K. D. The stabilized supralinear network: a unifying circuit motif underlying multi-input integration in sensory cortex. Neuron 85, 402–417 (2015).

[42] Pfeffer, C. K., Xue, M., He, M., Huang, Z. J. & Scanziani, M. Inhibition of inhibition in visual cortex: the logic of connections between molecularly distinct interneurons. Nature Neuroscience 16, 1068–1076 (2013).

[43] Rosvall, M. & Bergstrom, C. T. Maps of random walks on complex networks reveal community structure. Proceedings of the National Academy of Sciences USA 105, 1118–1123 (2008).

[44] von Luxburg, U. A tutorial on spectral clustering. Statistics and Computing 17, 395–416 (2007).

[45] Lee, D. D. & Seung, H. S. Learning the parts of objects by non-negative matrix factorization. Nature 401, 788–791 (1999).

[46] Belkin, M. & Niyogi, P. Laplacian eigenmaps for dimensionality reduction and data representation. Neural Computation 15, 1373–1396 (2003).

[47] McInnes, L., Healy, J. & Melville, J. UMAP: uniform manifold approximation and projection for dimension reduction. Preprint at arXiv:1802.03426 (2018).

[48] van der Maaten, L. & Hinton, G. Visualizing data using t-SNE. Journal of Machine Learning Research 9, 2579–2605 (2008).

[49] Schneider, S., Lee, J. H. & Mathis, M. W. Learnable latent embeddings for joint behavioural and neural analysis. Nature 617, 360–368 (2023).

[50] Lopes-dos Santos, V., Ribeiro, S. & Tort, A. B. L. Detecting cell assemblies in large neuronal populations. Journal of Neuroscience Methods 220, 149–166 (2013).

[51] Lancichinetti, A., Fortunato, S. & Radicchi, F. Benchmark graphs for testing community detection algorithms. Physical Review E 78, 046110 (2008).

52. Soares-Cunha, C. & Rodrigues, A. J. Appetitive conditioning – days 1 to 3 (2024).

[53] Osako, Y., Heller, G. R., Ahrlund-Richter, S., Buschman, T. J. & Sur, M. Reusable modular architecture enables flexible cognitive operations in the mouse brain and artificial recurrent networks. Nature Neuroscience 29, 2588–2598 (2026).

[54] Siegle, J. H. et al. Survey of spiking in the mouse visual system reveals functional hierarchy. Nature 592, 86–92 (2021).

[55] Csardi, G. & Nepusz, T. The igraph software package for complex network research. *InterJournal*, Complex Systems 1695 (2006).

[56] Newman, M. E. J. & Girvan, M. Finding and evaluating community structure in networks. Physical Review E 69, 026113 (2004).

[57] Newman, M. E. J. Modularity and community structure in networks. Proceedings of the National Academy of Sciences USA 103, 8577–8582 (2006).

[58] Tsitsulin, A., Palowitch, J., Perozzi, B. & Muller, E. Graph clustering with graph neural networks. Journal of Machine Learning Research 24, 1–21 (2023).

