## Supplementary Information for "Beyond firing rate: stable and flexible organization of neuronal communities across the mouse brain"

[1]Department of Basic Neurosciences, University of Geneva, Geneva, Switzerland
[2]UMR-S 1144, INSERM, Université Paris Cité, Paris, France
[*]Corresponding authors: andry.andrianarivelo@u-paris.fr
Camilla.Bellone@unige.ch
[†]These authors jointly supervised this work.


Throughout, agreement is excess adjusted mutual information (AMI) between two partitions above a probe-and-depth-stratified shuffle. Estimates are means over mice of per-session coefficients, with 95% mouse-bootstrap confidence intervals in parentheses, and $P$ values are two-sided sign-flip tests across mice unless stated. This subject-level inference applies to the electrophysiology analyses. Calcium-imaging tests use the units stated with each result: sessions in the transcriptomic two-photon dataset (17 sessions from four mice, so these tests do not account for nesting within mice and consistency across animals is reported as the number of mice with an effect in the same direction), mice in the nucleus accumbens dataset, and presynaptic neurons or scans within the single MICrONS mouse, whose results describe that animal. Results tables for the analyses, with an index mapping figure panels and Supplementary Notes to sheets, are given in Supplementary Data 1.

#### Supplementary Notes

##### Supplementary Note 1: Time course of running and arousal effects

Pupil area and running speed varied independently across windows of the discovery dataset (within-session $r = -0.006$). With the differences in running speed, pupil area and engagement standardized within session and entered together, each lowered agreement between windows beyond firing-rate order (per standard deviation: running −0.012, pupil −0.009, engagement −0.008; Supplementary Data 1). In mouse auditory cortex during passive tone presentation (4 mice), both running (−0.013, −0.022 to −0.002) and pupil diameter (−0.006, −0.011 to −0.001) lowered agreement, although there the two were correlated ($r = 0.71$).

To resolve the time course, every task window was divided into four sub-windows of 120 image presentations (about 90 s), communities were fitted with the hybrid method, the most reproducible method at this length (Supplementary Note 7), and agreement between sub-windows was modelled on the differences in state within them and in the sub-windows that preceded them (Supplementary Fig. 1a). All three state effects were present at this scale (running −0.012, −0.014 to −0.009, 51 of 52 mice; pupil −0.009; engagement −0.007 per standard deviation). The earlier difference in running added a fifth of its current effect, and the earlier difference in pupil area half of its current effect (difference in decay −0.005, −0.009 to −0.002; with multiplex Leiden, −0.002, −0.006 to 0.001). Running thus acts on communities within about a minute, whereas the influence of arousal outlasts it.

Communities also tracked performance. Windows whose communities agreed more with those of the window with the highest hit rate had higher hit rates, after accounting for time, running and rate-order agreement (6-min windows; +0.054 per standard deviation of agreement, 0.020–0.089; 38 of 52 mice). In 90-s and 3-min sub-windows, with pupil size added to the same covariates, the association was +0.077 and +0.057 in the discovery mice and replicated in 25 held-out mice (+0.058; 18 of 25 mice; $P = 0.002$; and +0.064; 17 of 25 mice; $P < 0.001$).

**Does reorganization anticipate performance?** Two analyses addressed the order of community change and change in hit rate. The first, run before the main-text analysis, used the hybrid method in 90-s sub-windows and did not adjust for the current hit rate: community change was correlated with the change in hit rate over the preceding transition ($r = 0.046$, 0.000 to 0.092) but not the following one ($r = -0.001$; Supplementary Fig. 1b), and in cross-lagged regressions a change in hit rate predicted the next community change (0.036, 0.007–0.065) but not the reverse (−0.013, −0.053 to 0.028; Supplementary Data 1, sheet 8b). The second, specified afterwards to use signed rather than absolute changes and the current hit rate as a covariate, regressed the change in hit rate from sub-window $k$ to $k+1$ on community change into $k$ (one minus excess AMI with $k-1$), the hit rate in $k$, and the changes in running, pupil size and rate-order agreement, with variables $z$-scored within session and session intercepts, and inference by mouse bootstrap. It gave −0.091 at 90 s (−0.129 to −0.051), −0.103 at 3 min and −0.169 at 6 min (Holm-adjusted $P \leq 0.0004$; Fig. 6i), −0.057 at 90 s with a quadratic session trend, and −0.091 (−0.150 to −0.029; $P = 0.006$) at 90 s in 25 held-out mice, where the pre-specified replication at both 90 s and 3 min was not met because the 3-min estimate was not significant (−0.054, $P = 0.33$; Fig. 6j). The two analyses differ because of the current hit rate: without it, the second model gave +0.016, close to the first. Communities changed more when hit rate was low ($r = -0.21$), and hit rate tends to recover after a low value ($r = -0.47$ between hit rate and its next change), so without the covariate the two effects cancel. Adjusting for a noisy baseline can, however, itself produce a negative coefficient, because hit rate in a sub-window rests on few trials (median 6). In an exploratory instrumental-variable sensitivity analysis, the hit rate in $k$ was instrumented by that in $k-1$, whose sampling noise is independent; this assumes that previous performance affects the next change in hit rate only through current performance, which persistent behavioural or neural states could violate. The association remained in the discovery mice (−0.045, −0.082 to −0.009, $P = 0.013$; 3 min −0.094, −0.154 to −0.036) but not in the held-out mice (−0.008, −0.101 to 0.085; $P = 0.84$). At short scales, a change in hit rate also predicted the next community change (−0.077 at 90 s and 3 min). Communities therefore track performance robustly, whereas evidence that their reorganization anticipates a change in performance is limited to the discovery mice.

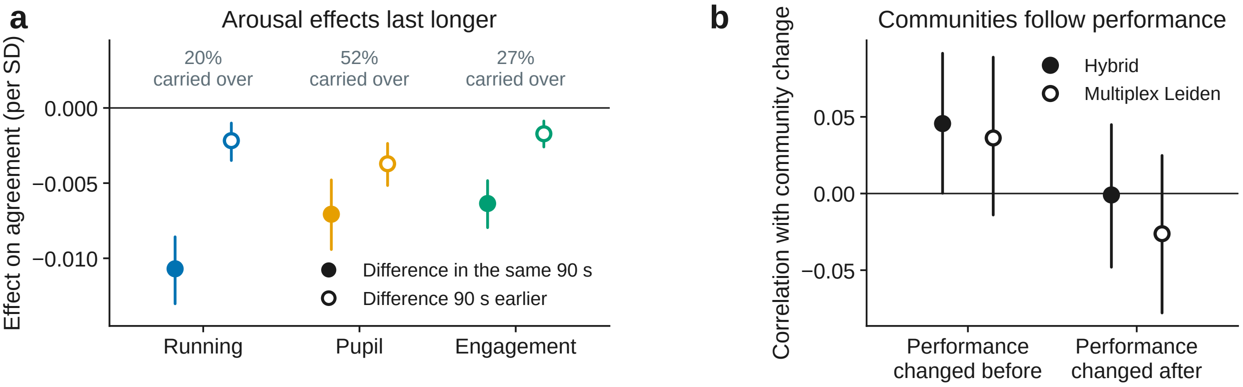


**Supplementary Figure 1 | Time course of state effects.** Task windows of the discovery dataset divided into 90-s sub-windows (120 image presentations); communities fitted with the hybrid method. **a,** Coefficients of the differences in running speed, pupil area and engagement between two sub-windows (filled) and between the sub-windows preceding them (open), fitted jointly with rate-order agreement; predictors standardized within session. Percentages give the earlier coefficient as a fraction of the current one. **b,** Spearman correlation between community change at a transition between consecutive sub-windows and the change in hit rate over the preceding (left) and following (right) transition, for the hybrid method (filled) and multiplex Leiden (open). Points, means across 52 mice; lines, 95% mouse-bootstrap intervals. Abbreviations: AMI, adjusted mutual information; CI, confidence interval.

#### Supplementary Note 2: Higher-order communities

All community methods in the main text group neurons by pairwise coupling. To ask whether higher-order structure behaves differently, we weighted each edge of the coupling graph by the number of triangles it closes, which favours groups whose members are coupled as triplets rather than only as pairs [1]. For each layer of a window we took the 10% positive coupling graph, with adjacency $A$, and used the weights $W = A \circ (1 + A^2)$; the unit weight keeps neurons that close no triangle attached to the graph. Triangle multiplex Leiden partitioned the three weighted layer graphs jointly, and triangle spectral clustering partitioned the weighted graph of the mean coupling, with the number of groups chosen by the eigengap (2–12). Partitions were scored, ranked and tested exactly as for the pairwise methods.

Triangle communities were as reproducible as pairwise communities: across the eight benchmark datasets, triangle multiplex Leiden and triangle spectral clustering had mean ranks of 7.2 and 7.8 among 15 methods, compared with 7.1 for multiplex Leiden. Behavioural state reorganized them as it did pairwise communities. Among rate-stable neurons in the discovery dataset, agreement fell with the difference in engagement (−0.022, −0.029 to −0.015) and in running (−0.010, −0.016 to −0.005; 49 of 52 mice), and crossing between task and replay lowered it (−0.045, −0.062 to −0.028); in Visual Coding, agreement fell with the difference in running (−0.014, −0.021 to −0.009; 30 of 31 mice). Compared within mouse, triangle and pairwise multiplex Leiden differed by at most 0.007 in any state coefficient. The state effects with the other pairwise methods are given in Supplementary Data 1.

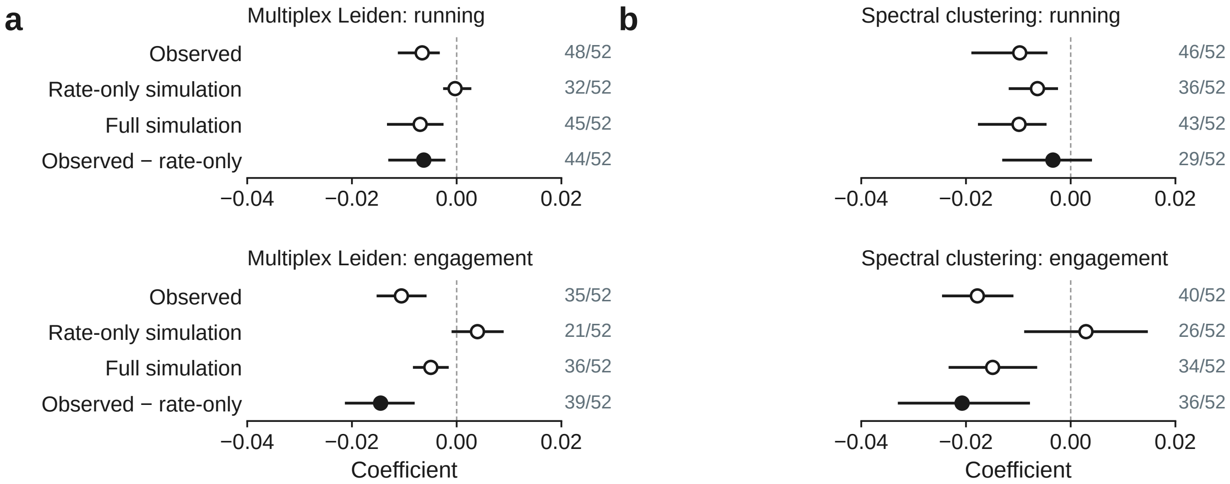


**Supplementary Figure 2 | Generative rate-only model.** Coefficients of the differences in running speed and engagement in the state model for observed communities, for communities of windows simulated with each neuron’s own mean responses but one correlation structure per session (rate only), for windows simulated with one correlation structure per window (full model, positive control), and the observed minus rate-only difference (filled; the two primary tests, Holm-adjusted $P < 0.001$ for both with multiplex Leiden). **a,** Multiplex Leiden. **b,** Spectral clustering. Discovery dataset, 52 mice. Numbers, mice with a negative coefficient. Points, means across mice; lines, 95% mouse-bootstrap intervals. Abbreviations: CI, confidence interval; AMI, adjusted mutual information. Both primary observed-minus-rate-only comparisons with multiplex Leiden were significant (Holm-adjusted $P < 0.001$).

#### Supplementary Note 3: Replication of the running effect

All replications used the within-session model of the main text (log time, difference in running speed and rate-order agreement, with a term for crossing a stimulus block where blocks differed); confirmation required a negative mouse mean, an interval excluding zero and $P < 0.05$ (Supplementary Table 1; Supplementary Fig. 3).

**Passive viewing with hippocampus recorded.** Twenty-five mice passively viewed looped bar stimuli and natural movie clips while units were recorded in visual cortex, hippocampus, thalamus and other structures (21,937 neurons, of which 3,462 hippocampal and 4,897 visual cortical; median 32 windows per session). Running speed varied between windows (median within-session s.d. 1.8 cm $s^{-1}$). Because most window pairs (93%) crossed a stimulus block, the test was repeated on pairs within a block. The running effect was present in every variant and in every sampled structure, and it was larger among rate-stable neurons and in the hippocampus than in visual cortex (Supplementary Fig. 5). Faster windows had more groups (+0.33 groups per cm $s^{-1}$, 0.09–0.75), as in Visual Coding.

**Freely moving mice.** Twelve mice alternated freely in a maze while units were recorded in medial entorhinal cortex and CA1 (217 sessions; 4-min windows). Speed was derived from the tracked position (median coverage 99% of frames); the within-session s.d. of window speed was 2.6 cm $s^{-1}$ around a mean of 18 cm $s^{-1}$, a smaller contrast than between running and stillness in head-fixed mice. The effect was confirmed (−0.0032 per cm $s^{-1}$,

−0.0053 to −0.0011; 9 of 12 mice; exact $P = 0.019$) and held without the rate covariate (−0.0035, −0.0056 to −0.0014), but not with spectral clustering (+0.0007, −0.0054 to 0.0079) or with the difference in spatial occupancy added (−0.0023, −0.0052 to 0.0009; $P = 0.19$). Windows in which the mouse visited different places also had less similar communities (occupancy coefficient −0.16, −0.34 to −0.01), and with both terms in the model neither was significant, because speed and location covary in a maze.

**Further datasets.** In the saline sessions of a psilocybin study using the Allen Visual Behavior task, in eight mice not analysed elsewhere, the running effect was present in 7 of 8 mice (−0.040, −0.105 to −0.003; $P = 0.016$; rate-stable neurons 8 of 8). In 25 Allen mice set aside because one region showed abnormal histology, analysed without that region, running (−0.003, −0.008 to 0.003) and engagement (−0.006, −0.013 to 0.002) had the predicted sign but did not reach significance (Holm-adjusted $P = 0.34$ for both), whereas the secondary analyses (spike thinning, rate-stable neurons and the joint model with pupil area) were all in the predicted direction. Across all 77 Allen mice, running (−0.005) and engagement (−0.010) were negative with intervals excluding zero.

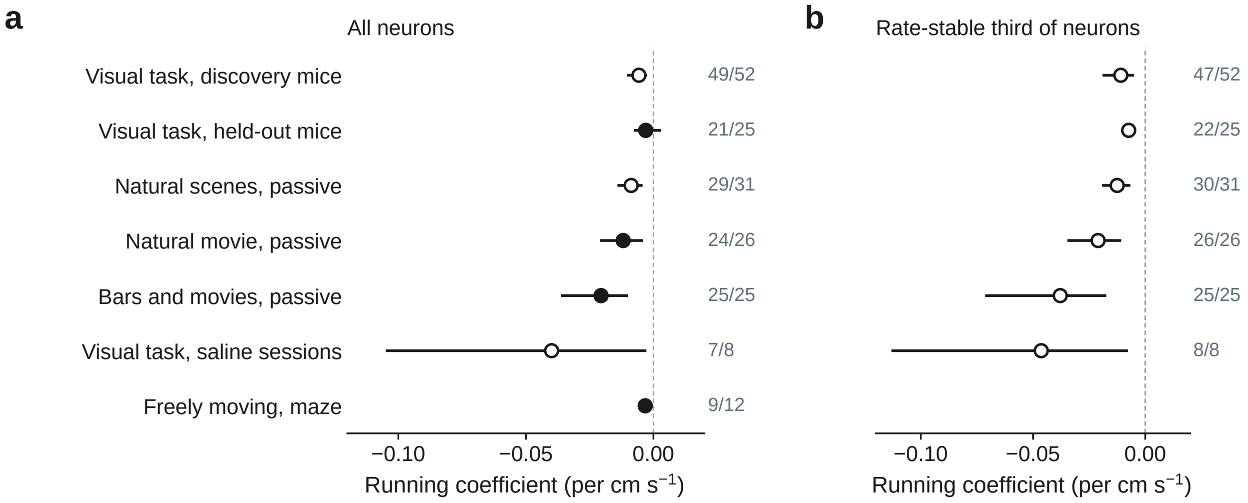



**Supplementary Figure 3 | The running effect across datasets.** Coefficient of the difference in running speed between two windows in the within-session model of community agreement (multiplex Leiden, rate-order agreement as covariate), for the Allen Visual Behavior task (discovery and held-out mice), Allen Visual Coding natural scenes and natural movie, passive viewing of bars and movies with hippocampus recorded, the saline sessions of the psilocybin study, and mice moving freely in a maze. **a,** All neurons. Filled symbols, confirmatory tests in mice not used for discovery; the saline-session running estimate is a secondary analysis. **b,** Rate-stable third of neurons, the third whose firing rate changed least between the two windows; not computed for the maze recordings. Numbers, mice with a negative coefficient out of all mice. Points, means across mice; lines, 95% mouse-bootstrap intervals (some shorter than the symbol). Abbreviations: CI, confidence interval; AMI, adjusted mutual information. Confirmatory running tests: Visual Coding natural movie, $P = 0.006$; passive viewing with hippocampus recorded, $P < 0.001$; freely moving navigation, $P = 0.019$. The saline cohort is secondary ($P = 0.016$), whereas the held-out Allen cohort was inconclusive (Holm-adjusted $P = 0.34$). Reported $P$ values refer to the all-neuron comparisons.

#### Supplementary Note 4: Psilocybin and serotonin stimulation

**Psilocybin.** Mice performing the change-detection task received an intraperitoneal injection of saline on one day and psilocybin on the next, midway through the task; seven mice had both sessions. Psilocybin acted on behaviour: the pupil dilated more than after saline in 6 of 7 mice, and licking for rewards stopped in 5 of 7. Communities on opposite sides of the injection agreed less on the psilocybin day than on the saline day (mean excess AMI 0.17 and 0.27), whereas agreement within the pre- and within the post-injection windows was similar on both days. In the primary test, which modelled the drop in agreement across the injection at equal time between windows with rate-order agreement as a covariate, the difference between days was not significant (−0.061, −0.179 to 0.056; 4 of 7 mice), in part because image presentation paused for about 14 min after the injection, so that time and crossing the injection were confounded. Among rate-stable neurons, psilocybin reorganized communities more than saline (−0.257, −0.345 to −0.146; 6 of 7 mice; exact $P = 0.031$), whereas two mice given saline on both days changed little and in opposite directions (−0.041 and +0.060).

**Serotonin stimulation.** Dorsal raphe serotonin neurons were stimulated optogenetically in serotonin transporter Cre-driver (SERT-Cre) mice during blocks of trials of the International Brain Laboratory (IBL) decision task [2]. Communities were fitted separately to windows of stimulated and of unstimulated trials, and agreement between a stimulated and an unstimulated window was compared with agreement between two windows of the same kind at the same time gap, with rate-order agreement as a covariate. Eighteen sessions from 6 SERT-Cre mice, but only 2 sessions from 1 Cre-negative mouse, had at least two windows of each kind. Communities were reliable enough to interpret (median same-kind agreement 0.094). Stimulation did not detectably reorganize communities (−0.014, −0.028 to 0.002; 4 of 6 mice; exact one-sided $P = 0.094$; Supplementary Fig. 4), although it changed which neurons fired most (rate-order agreement −0.013, −0.020 to −0.004; 5 of 6 mice); behaviour was unchanged (accuracy −0.007, −0.026 to 0.014; median reaction time +0.011 s, −0.008 to 0.040). The laser pulses on the synchronization channel (16 of 20 sessions) confirmed the trial labels and showed that trains began at stimulus onset and ended about 40 ms after the response (median duration 0.40 s). Post hoc windows matched to the stimulation (0–200 or 0–300 ms) or with 66 or 120 trials gave the same result (Supplementary Fig. 4a). With six mice and one usable control mouse, this excludes only large effects of one neuromodulatory system. The learned community detector (Supplementary Note 10), applied unchanged, also found no effect (−0.004, −0.016 to 0.007; 3 of 6 mice; $P = 0.27$), although its communities were as reliable as those of multiplex Leiden in these short trial-based windows (median same-kind agreement 0.105 and 0.094; partition AMI between the two methods 0.64). Unreliable communities in these short windows therefore do not explain the absence of an effect, and the single control mouse, whose agreement fell more than that of SERT-Cre mice with both methods, leaves light-related effects unresolved.

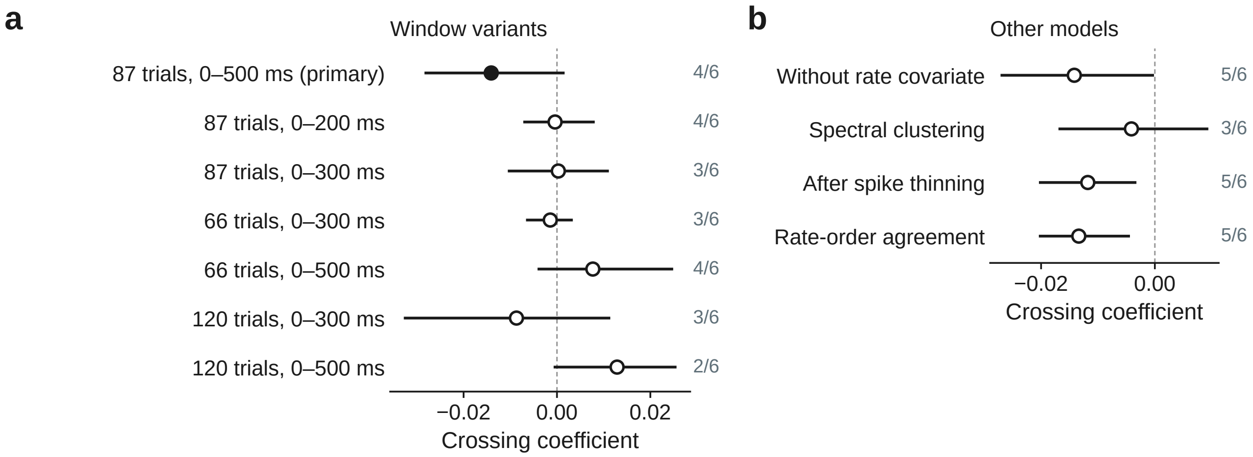



**Supplementary Figure 4 | Optogenetic stimulation of serotonin neurons.** Coefficient for pairs of a stimulated and an unstimulated window, compared with pairs of windows of the same kind at the same time gap (six mice expressing Cre recombinase under the serotonin transporter promoter [SERT-Cre]; negative values indicate reorganization by stimulation). **a,** Primary windows (87 trials, counts 0–500 ms after stimulus onset; filled) and post hoc window variants matched to the duration of stimulation. **b,** Primary windows without the rate covariate, with spectral clustering, after spike thinning, and with rate-order agreement as outcome. Numbers, mice with a negative coefficient. Points, means across mice; lines, 95% mouse-bootstrap intervals. Abbreviations: CI, confidence interval; SERT-Cre, mice expressing Cre recombinase under control of the serotonin transporter promoter. The primary stimulation contrast was not statistically significant (exact one-sided $P = 0.094$).

#### Supplementary Note 5: Partner changes in held-out spikes and reliability at high running speed

Partner retention is read from the partitions. To ask whether partner changes are also present in the spikes, we fitted communities to one half of the presentations of each window in the recordings with hippocampus and visual cortex (25 mice) and measured condition-residual spike-count correlations (100-ms bins) in the other half, which contained the same stimuli; halves were then swapped (Methods). Between a slower and a faster window, neuron pairs that the partitions moved into a common group gained correlation relative to pairs that stayed apart (+0.008, 0.007–0.010; 25 of 25 mice), and pairs that the partitions separated lost correlation relative to pairs that stayed together (−0.007, −0.008 to −0.006; 25 of 25 mice). The synchrony index, the difference of the two, was positive in every mouse (+0.015, 95% CI 0.012–0.018; $P < 0.001$; Supplementary Fig. 6a). It held among pairs of rate-stable neurons (+0.009, 0.007–0.011) and with spectral clustering (+0.016), and it was larger for hippocampal (+0.024) than for visual cortical pairs (+0.016) in the same mice (difference +0.007, 0.001–0.013; 16 of 23 mice; $P = 0.03$). The index did not depend on the size of the running difference (−0.0005 per cm $s^{-1}$, −0.0014 to 0.0003). The analysis concerns co-fluctuation in 100-ms bins, not millisecond synchrony.

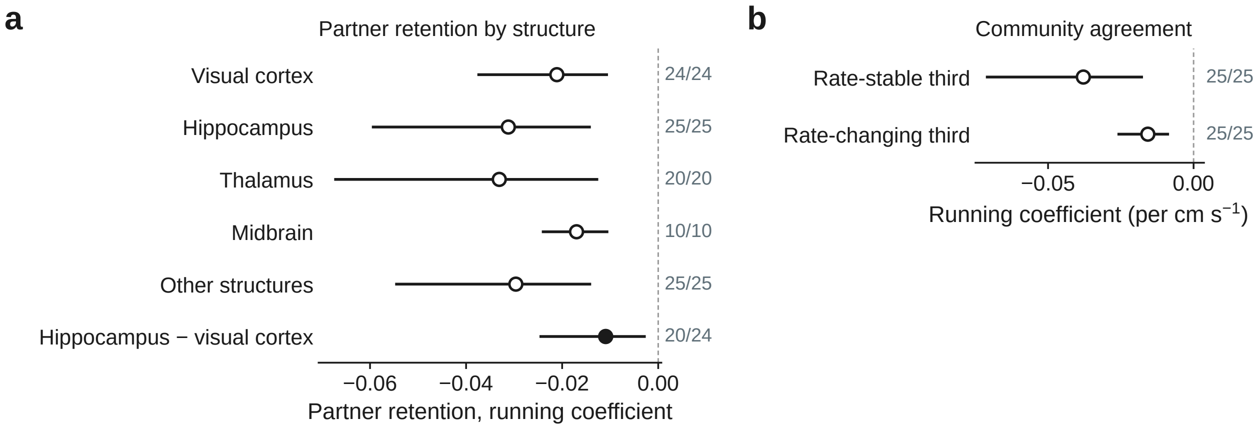


**Supplementary Figure 5 | Running and partner retention across brain structures.** Passive viewing of bars and movies with hippocampus and visual cortex recorded together (25 mice). **a,** Coefficient of the difference in running speed for partner retention, the fraction of a neuron’s group-mates that remain in its group relative to chance, by structure, and the within-mouse difference between hippocampus and visual cortex (filled; confirmatory test, $P = 0.003$). **b,** Running coefficient for community agreement among the third of neurons whose rate changed least (rate-stable) and most (rate-changing) between the two windows. Numbers, mice with a negative coefficient out of mice with neurons in that structure. Points, means across mice; lines, 95% mouse-bootstrap intervals. Abbreviations: CI, confidence interval; AMI, adjusted mutual information. The hippocampal–visual cortical contrast was significant ($P = 0.003$; 20 of 24 mice showed the predicted direction).

The same split showed that communities were less reproducible within windows of faster running: split-half reliability declined with increasing running speed (slope −0.027 per cm $s^{-1}$, 95% CI −0.049 to −0.011; 23 of 25 mice; $P = 0.0004$; spectral clustering slope −0.037; Supplementary Fig. 6b). Lower reliability in fast windows could lower agreement between windows that differ in speed without any reorganization. In a post hoc control, adding the split-half reliability of both windows to the running model reduced the running coefficient from −0.021 to −0.016 (−0.029 to −0.007; 24 of 25 mice; spectral clustering −0.017, −0.037 to −0.004). Adding the mean speed of the two windows instead halved it (−0.009, −0.020 to −0.002; 19 of 25 mice), and with spectral clustering the interval then included zero (−0.011, −0.029 to 0.001; Supplementary Fig. 6c). Mean speed and the difference in speed are correlated, because the slower window is often near rest, and fast windows agreed less with every other window. The running effect is therefore not explained by noisier partitions alone, but part of it may reflect less stable communities during fast running rather than a change between two equally stable configurations.

#### Supplementary Note 6: Interneurons and stimulus coding

**Interneurons.** In Allen sessions from somatostatin (Sst)-Cre and vasoactive intestinal polypeptide (Vip)-Cre mice expressing channelrhodopsin, we identified neurons that fired 1–9 ms after brief light pulses: 1,876 SST neurons (41 sessions, 22 mice) and 98 VIP neurons (21 sessions, 11 mice). Tagged neurons fired faster than untagged ones; compared with untagged neurons of similar firing rate in the same session, partner loss with running did not differ for SST (−0.0003, −0.0016 to 0.0010) or VIP neurons (0.002, −0.003 to 0.010), also among strongly tagged neurons and within visual cortex alone. SST neurons therefore did not differ from other neurons by more than about a quarter of the average running effect, whereas for the 98 VIP neurons differences of 0.01 or more could not be excluded. With longer light-on and light-off epochs (about 150 s each, all light bouts pooled), the result was unchanged (ChR2 versus wild type, adjusted for rate agreement, +0.002; $P = 0.94$). A classifier trained on the light-induced change in frozen-encoder community features distinguished ChR2 from wild-type mice in held-out animals above chance (area under the ROC curve 0.72), but did not improve on firing-rate changes alone (0.95 versus 0.93 with community features; $P = 0.69$), so we did not detect an additional change in community organization after adjustment for rate-order agreement.

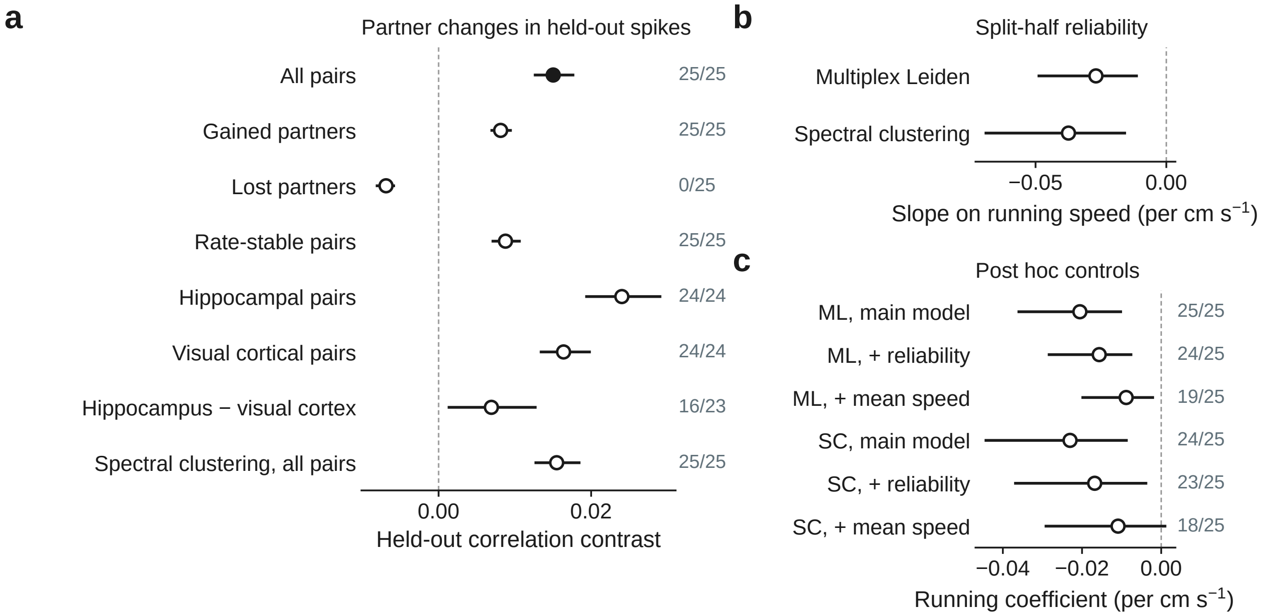


**Supplementary Figure 6 | Partner changes in held-out spikes, and reliability at high running speed.** Passive viewing of bars and movies with hippocampus and visual cortex recorded (25 mice). Communities were fitted to one half of the presentations of each window and spike-count correlations measured in the other half, with the same stimuli, then the halves swapped. **a,** For pairs of a slower and a faster window: change in held-out correlation of pairs that gained a shared group minus pairs that stayed apart (gained partners), of pairs that lost a shared group minus pairs that stayed together (lost partners), and the synchrony index, their difference (filled; primary test), for all pairs, rate-stable pairs, hippocampal and visual cortical pairs and their within-mouse difference, and with spectral clustering. Numbers, mice with a positive value. **b,** Within-session slope of split-half reliability (excess AMI between the two halves’ partitions of the same window) on the window’s running speed. **c,** Running coefficient of the community model as reported, with the split-half reliability of both windows added, and with the mean running speed of the two windows added (post hoc), for multiplex Leiden (ML) and spectral clustering (SC). Numbers in **c**, mice with a negative value. Points, means across mice; lines, 95% mouse-bootstrap intervals. Abbreviations: AMI, adjusted mutual information; CI, confidence interval; ML, multiplex Leiden; SC, spectral clustering. Primary held-out cofluctuation synchrony index: $P < 0.001$ (25/25 mice positive); hippocampus-versus-visual-cortex contrast: $P = 0.03$ (23 mice with both measurements). Error bars indicate 95% bootstrap confidence intervals across mice.

**Stimulus coding.** We decoded the image shown on each presentation of one task window from the mean responses of the communities of another window and compared them with random groups of the same sizes. Communities decoded images less well than random groups (accuracy 0.355 and 0.386, chance 0.232; difference −0.032, −0.037 to −0.027), as expected if coupled neurons share variability beyond the stimulus, and the deficit did not grow with the difference in engagement (0.0010, −0.0002 to 0.0022) or running (0.0011, −0.0005 to 0.0027) between windows.

#### Supplementary Note 7: Pretrained community encoder and short windows

A self-supervised graph encoder, whose inputs do not depend on the identity of neurons, was pretrained on 74 sessions from 39 Allen mice and applied to 25 sessions from the 13 remaining mice; the same architecture trained on each window alone served as control. With four groups, the pretrained encoder was more reliable than the control by 0.192 (0.181–0.203; 13 of 13 mice) and than CEBRA by 0.072 (0.056–0.087), similar to Infomap (−0.026, −0.056 to 0.004) and slightly less reliable than spectral clustering (−0.025, −0.047 to −0.006);

fine-tuning changed reliability by at most 0.013, and once pretrained it labelled a window in 0.13 s. Pretraining on the Allen training mice together with the seven other benchmark datasets made the encoder less reliable on the held-out mice (−0.050, −0.064 to −0.036).

The hybrid ran Infomap on its usual graph with each edge weighted by the similarity of the two neurons’ encoder memberships. When the held-out windows were shortened from 480 to 240 and 120 presentations, Infomap returned a single group more often (54%, 74% and 81% of windows), whereas the hybrid always returned a partition. Built on the encoder pretrained on all datasets, the hybrid was the most recurrent method in 120-presentation windows (difference from spectral clustering 0.031, 0.022–0.040; 12 of 13 mice), with similar reliability (Supplementary Fig. 7); in full-length windows it remained less reliable than Infomap and spectral clustering. Pretraining thus helped only where single windows contain too little data for a graph partition alone.

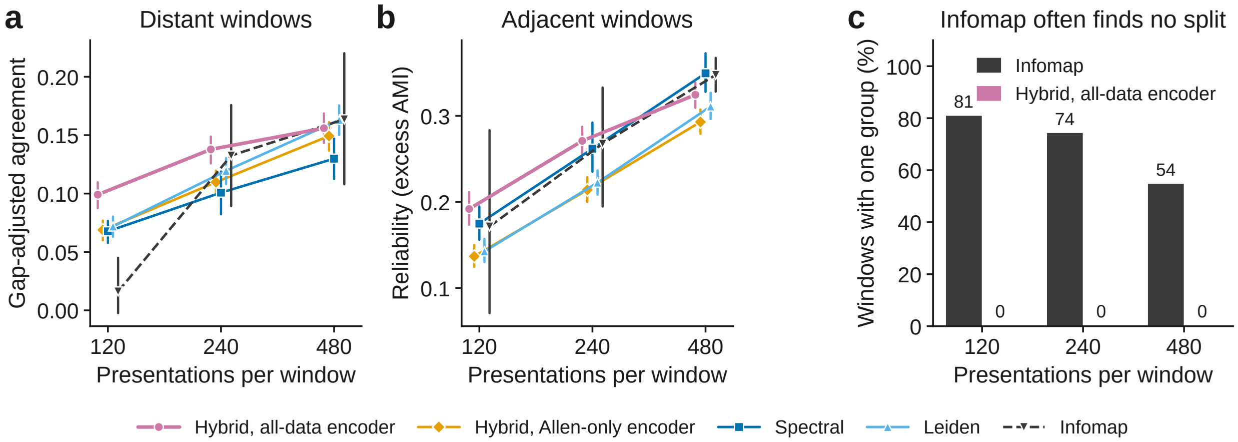


**Supplementary Figure 7 | Community methods in short windows.** Windows of the 13 held-out Allen mice (25 sessions) were truncated to their first 120, 240 or 480 image presentations, coupling was re-estimated, and each method was fitted and scored as in the benchmark. The hybrid runs Infomap on its coupling graph with edges weighted by the similarity of the neurons’ memberships from a frozen pretrained encoder, pretrained on the Allen training mice alone or on these together with the seven other benchmark datasets. **a,** Gap-adjusted agreement between distant windows. **b,** Reliability between adjacent windows. **c,** Percentage of windows in which a method returned a single group. Infomap is scored only in windows where it returned more than one group (10–12 mice). Points, means across mice; lines, 95% mouse-bootstrap intervals. Abbreviations: AMI, adjusted mutual information; CI, confidence interval; CEBRA, Consistent Embeddings of high-dimensional Recordings using Auxiliary variables. For 120 presentations, the hybrid–spectral clustering difference was +0.031 (95% CI 0.022–0.040; 12/13 mice); for full windows, the pretrained encoder–CEBRA difference was +0.072 (95% CI 0.056–0.087). Intervals are 95% mouse-bootstrap confidence intervals.

#### Supplementary Note 8: Temporal order of running and community change

Communities cannot be fitted reliably in windows shorter than about 90 s (Supplementary Note 7), so their change cannot be aligned to individual running onsets. We therefore asked, at the scale of windows, whether community differences followed or anticipated differences in running, with two direction indices, in the passive-viewing recordings with hippocampus (25 mice, multiplex Leiden). For $D_1$, agreement between two windows was modelled on the difference in running between them, between the windows preceding them and between the windows following them, with rate-order agreement; $D_1$ is the coefficient of the following minus that of the preceding difference, positive if communities follow running. For $D_2$, in consecutive windows, community change was regressed on the preceding change in running and running change on the preceding community change, each accounting for the other variable, its own preceding value and changes in rate order; $D_2$ is the difference of the two cross-lagged coefficients, positive if running leads. Predictors were standardized within session.

Neither index differed from zero ($D_1$ −0.001, −0.005 to 0.002, $P = 0.57$; $D_2$ −0.014, −0.075 to 0.048, $P = 0.68$; Holm-adjusted $P = 1.0$ for both; Supplementary Fig. 8). In every dataset, agreement depended mainly on the difference in running within the same windows, and differences in neighbouring windows added little, about equally before and after. Only in the Visual Coding movie sessions, with 3-min windows, did communities follow earlier running and not anticipate later running ($D_1$ 0.013, 0.006–0.021; $P < 0.001$). Post hoc Bayes factors (JZS, Cauchy prior scale 0.707) favoured no order in the primary data (Bayes factor for the null 4.1 for $D_1$ and 4.0 for $D_2$) and in Allen 90-s sub-windows (6.0 and 6.2), whereas the Visual Coding movie sessions gave strong evidence that communities followed running (Bayes factor 23).

Elapsed time could not be removed by design either. Comparing communities of running presentations (above 10 cm $s^{-1}$) with those of still presentations (below 2 cm $s^{-1}$) matched in time required at least 240 presentations of each kind, but mice in the Allen Visual Behavior task rarely stood still: 87 of 99 discovery sessions and 28 of 34 held-out sessions had too few still presentations, and in the remaining 12 sessions the matched still presentations were a median of 645 s from the running ones. At the scale of minutes, running and community change therefore occur together, and establishing a causal effect of locomotion requires manipulating running.

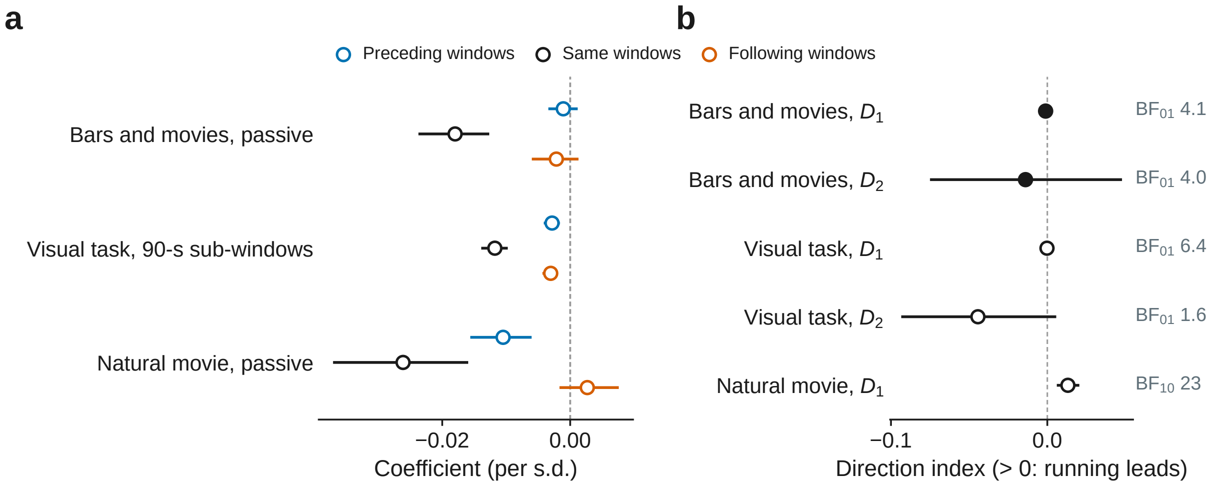



**Supplementary Figure 8 | Temporal order of running and community change. a,** Coefficients of the differences in running speed between the same two windows (black), between the windows preceding them (blue) and between the windows following them (orange), fitted jointly with rate-order agreement; predictors standardized within session. Passive viewing with hippocampus recorded (multiplex Leiden, 25 mice), discovery dataset in 90-s sub-windows (hybrid method, 52 mice) and Visual Coding natural movie (multiplex Leiden, 26 mice). **b,** Direction indices $D_1$ (following minus preceding coefficient) and $D_2$ (difference of the cross-lagged coefficients); positive values indicate that running leads. Filled, primary tests. Labels give post hoc JZS Bayes factors for no order ($BF_{01}$) or for an order ($BF_{10}$). Points, means across mice; lines, 95% mouse-bootstrap intervals. Abbreviations: AMI, adjusted mutual information; CI, confidence interval; JZS, Jeffreys–Zellner–Siow; $BF_{01}$, Bayes factor favouring no temporal order; $BF_{10}$, Bayes factor favouring temporal order. For the two primary passive-viewing indices, $D_1$: $P = 0.57$ and $D_2$: $P = 0.68$ (both Holm-adjusted $P = 1.0$); for Visual Coding natural movie $D_1$, $P < 0.001$.

#### Supplementary Note 9: Pupil in the IBL decision task

We fitted the joint model of engagement (accuracy), pupil diameter and body movement (motion energy, because wheel movement reports the choice) to the International Brain Laboratory (IBL) recordings, with rate-order agreement as a covariate (312 sessions, 111 mice). Pupil had no detectable effect (−0.001, −0.004 to 0.002 per standard deviation), and the interval excluded an effect as large as in the discovery dataset (−0.009). Pupil diameter and body movement were only weakly correlated across windows ($r = 0.16$, 0.07–0.24). The IBL task differs from the Allen Visual Behavior task in several respects at once (a decision task without locomotion, mostly other brain areas, shorter windows and pupil size from video pose tracking), so the result limits the generality of the arousal effect without indicating which difference matters.

#### Supplementary Note 10: Self-supervised detector evaluation

**Does the pretrained encoder find communities?** We asked three questions of the original four-group encoder (pretrained on 39 Allen mice). First, in simulated windows with planted groups, no method found structure without signal, and the encoder improved with signal but recovered the planted groups less accurately than multiplex Leiden, Infomap and CEBRA (at full signal with four groups, AMI 0.75 against 0.95–1.00). Second, in the 13 held-out Allen mice its groups were more modular than shuffled groups (excess modularity 0.31) and than the best partitions of degree-preserving rewired graphs (by 0.18), in 13 of 13 mice, and agreed with multiplex Leiden, Infomap and spectral clustering (excess AMI 0.27–0.34). Third, neurons it grouped together co-fluctuated more in held-out spikes than neurons in different groups (13 of 13 mice). The encoder therefore found genuine communities, but less accurately than graph methods (Supplementary Fig. 9).

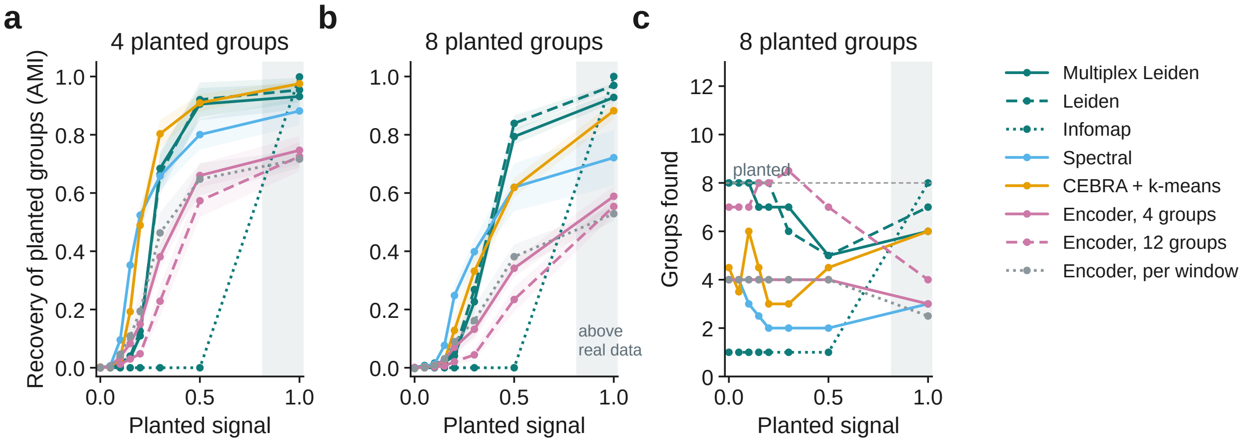


**Supplementary Figure 9 | Recovery of planted communities.** Simulated windows of 400 neurons in three layers, with 4 (**a**) or 8 (**b,c**) planted groups of random sizes; coupling is symmetric Gaussian noise plus the planted signal within groups. **a,b,** Adjusted mutual information between each method's partition and the planted partition; lines and bands, means and 95% intervals over 20 simulations. **c,** Number of groups found. Shading, signals above the largest within-group coupling estimated in the Allen recordings. Multiplex Leiden, Leiden, Infomap and spectral clustering as in the benchmark; CEBRA embeddings grouped by $k$-means; the original pretrained encoder with 4 or 12 groups, and the same architecture trained on each window alone. The revised encoder combined with multiplex Leiden is shown in Fig. 8b,c. Abbreviations: AMI, adjusted mutual information; CEBRA, Consistent Embeddings of high-dimensional Recordings using Auxiliary variables. Shaded regions indicate 95% intervals across 20 simulations.

**Running effect with the original encoder.** Applied unchanged, the original encoder gave a running coefficient, with rate-tertile agreement as a covariate, of −0.0064 (−0.0094 to −0.0039; 13 of 13 mice; $P < 0.001$) in the held-out Allen mice, of −0.0061 (−0.0105 to −0.0022; 26 of 31 mice; Holm-adjusted $P = 0.006$) in Visual Coding scenes and of −0.0057 (−0.0133 to 0.0009; 21 of 26 mice; Holm-adjusted $P = 0.14$) in the Visual Coding movie sessions, where multiplex Leiden gave −0.0119. Without the rate covariate, the movie estimate was −0.0112 (−0.0207 to −0.0029; $P = 0.02$). The original encoder thus did not reproduce the running effect beyond firing rate in the movie sessions.

**Limitations of the original encoder.** With eight planted groups at full signal, the encoder used three to four of its twelve available groups: it merged planted groups. Using its memberships to weight the graphs of Leiden, multiplex Leiden or Infomap, or to initialize multiplex Leiden, did not correct this (best recovery 0.508 against 0.551 for multiplex Leiden), although these combinations were more reproducible than multiplex Leiden in Allen mice (up to 0.384 against 0.332). Higher reproducibility with lower accuracy indicates that the encoder imposed a stable structure of its own.

**Refinement of the self-supervised detector.** The encoder was retrained with a ten-fold stronger penalty against collapsing neurons into few groups, without (R1) or with (R2) a skip connection that passes each neuron's embedding before propagation to the output layer. Alone, both retrained encoders over-segmented (about ten groups) and recovered planted groups poorly (0.28–0.30). Used to initialize multiplex Leiden, both met the selection criteria (Supplementary Table 3), and R1 was selected for its higher reliability. Accuracy and reproducibility were therefore equivalent to, not better than, those of multiplex Leiden; the learned method recovered planted groups as well as multiplex Leiden at intermediate signal but less well at full signal (0.85 against 0.96 with four groups, 0.84 against 0.91 with eight; Fig. 8b,c). It was then applied once to the passive-viewing recordings with hippocampus (Fig. 8e). Its partitions differed from those of multiplex Leiden in the same windows (AMI 0.74; session means 0.59–0.96; 846 windows), so the replication does not merely repeat the multiplex Leiden result, although the two methods share their optimization.

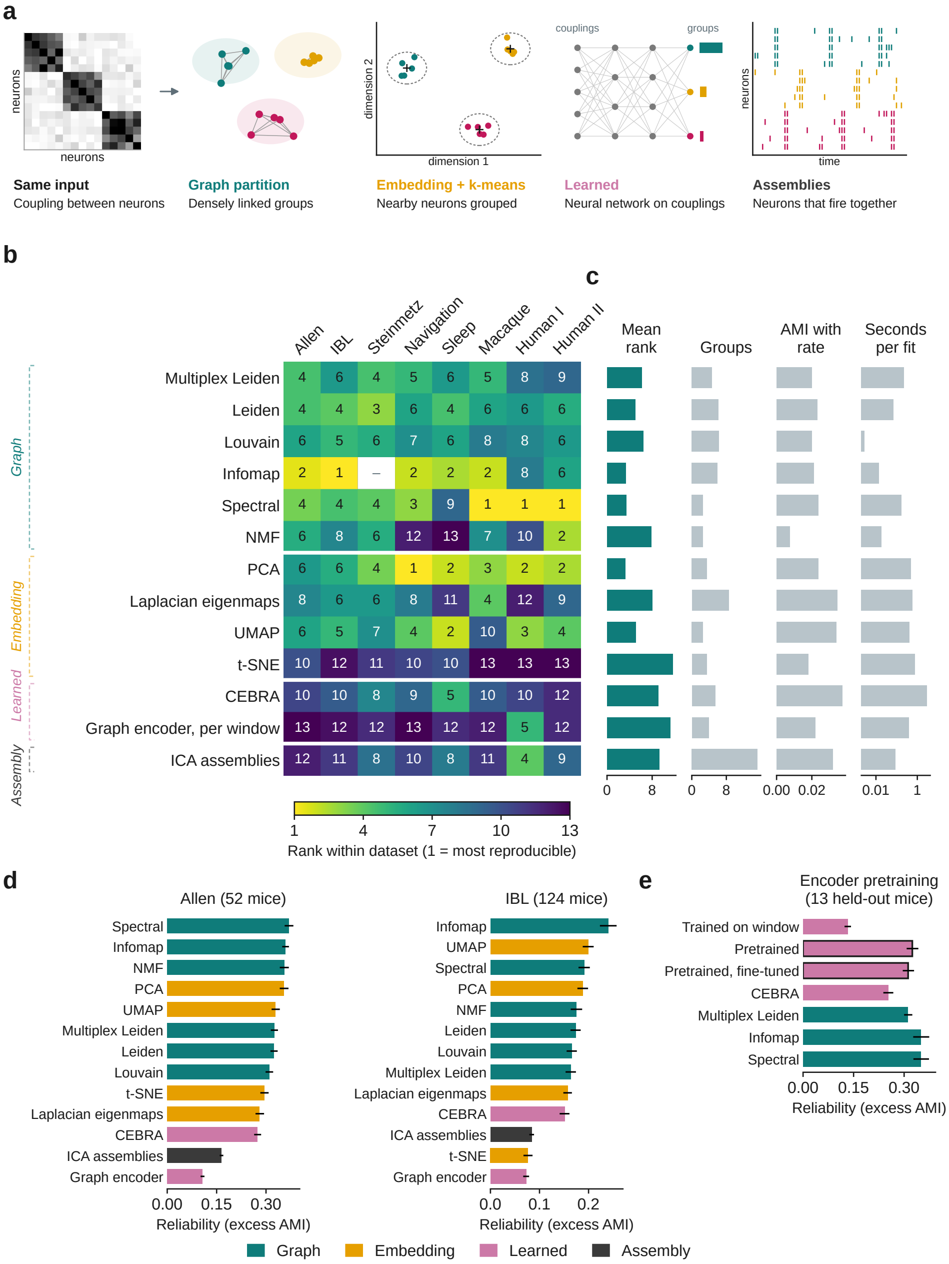



**Supplementary Figure 10 | Reproducibility of 13 community-detection methods across eight datasets.** **a,** The 13 methods, applied to the same coupling matrices (simulated data); colours show method families in **b–e**. **b,** Rank of each method in eight datasets by agreement between adjacent and distant windows (1, most reproducible; mean of the reliability and recurrence ranks); Infomap was not ranked in the Steinmetz data, where it found a single community. **c,** Mean rank across datasets, median number of groups, AMI with firing-rate tertiles and time per fit. **d,** Reliability (excess AMI between adjacent windows) in the two largest datasets (Allen Visual Behavior, 52 mice; IBL Brain-Wide Map, 124 mice). **e,** Reliability in 13 held-out Allen mice of a graph encoder trained in each window, pretrained on 39 other mice, or pretrained and fine-tuned (outlined bars, pretrained), with CEBRA, multiplex Leiden, Infomap and spectral clustering for reference. Bars, subject means; lines, 95% subject-bootstrap CIs. Rankings, Supplementary Table 2; further encoder comparisons, Supplementary Note 7. AMI, adjusted mutual information; CEBRA, Consistent Embeddings of high-dimensional Recordings using Auxiliary variables; CI, confidence interval; IBL, International Brain Laboratory; ICA, independent component analysis; NMF, non-negative matrix factorization; PCA, principal component analysis; t-SNE, t-distributed stochastic neighbour embedding; UMAP, uniform manifold approximation and projection.

### Supplementary Note 11: Communities, response clusters and cell identity across methods

**Response clusters.** In the discovery dataset (99 sessions, 52 mice), response-profile clusters with as many groups as communities agreed weakly with the communities of the same window (excess AMI 0.058), whereas communities of adjacent windows agreed at 0.326 (difference 0.267, 95% CI 0.257–0.278; 52 of 52 mice). In the within-session model, running reduced community agreement by 2.1% and response-cluster agreement by 0.9% of their mean per standard deviation (difference −0.0114, −0.0217 to −0.0040; 40 of 52 mice; $P < 0.001$; raw coefficients −0.0048 and −0.0014, 45 of 52 mice). With the number of clusters chosen by the silhouette score (median two clusters), the raw difference held (−0.0033, 44 of 52 mice; $P < 0.001$) but the proportional one did not (+0.005, $P = 0.40$), because the mean agreement of two-group clusters is low. Of neuron pairs in the same response cluster, 66% were in different communities, and 36% of pairs that stayed in one response cluster across consecutive windows changed community co-membership.

**All methods.** Supplementary Table 5 lists, for every grouping method, the measures used in Fig. 1 and in Supplementary Data 1 (sheets 17c and 17d). Alignment with brain area and depth was highest for community-detection algorithms and lowest for embeddings followed by $k$-means, including CEBRA, and for spectral clustering and NMF (each lower than multiplex Leiden, Holm-adjusted $P < 0.001$); Laplacian eigenmaps and independent-component assemblies were exceptions. The other properties were not specific to community detection: every method overlapped little with response clusters (excess AMI 0.03–0.06); running reduced agreement for all methods, and more in proportion for spectral clustering, NMF, PCA and t-SNE, each with about two groups, than for multiplex Leiden (Holm-adjusted $P \leq 0.007$); and spectral clustering, NMF, PCA and Infomap were slightly more reproducible.

**Synaptic wiring.** For Fig. 1j, pairs were formed between each MICrONS neuron with a proofread axon and every other analysed neuron of the same imaging field, and a pair was connected if it had at least one synapse. Co-membership (the fraction of six-minute windows in which the two neurons shared a multiplex Leiden community) was regressed on connection with presynaptic-neuron fixed effects and covariates for in-field and soma distance and for differences in orientation preference and receptive-field position, with 95% bootstrap CIs over presynaptic neurons. The model specified in advance entered the covariates linearly and gave +0.037 (0.030–0.044; manually coregistered pairs +0.037). Because co-membership fell non-linearly with distance (Fig. 1j, left), we report the more conservative model with distances in 20 quantile bins and tuning differences in 10 bins (+0.018, 0.012–0.024; manually coregistered pairs +0.018, 0.011–0.025); about half of the linear estimate therefore reflected distance (Supplementary Data 1, sheets 22a and 22c). To compare methods against measured connections, all fourteen groupings were fitted in the 72 MICrONS imaging fields that contained coregistered neurons with proofread axons, in the same windows and from the same coupling estimates as the communities of Fig. 1j (refitted multiplex Leiden partitions were identical to the original ones in 99.4% of 1,208 windows). Pairs and covariates were those of Fig. 1j (2.51 million pairs, 30,542 connected, 1,397 presynaptic neurons). For every method, connected pairs shared a group more often than unconnected pairs beyond in-field and soma distance and similarity of orientation preference and receptive field (all $P \leq 0.003$; Supplementary Table 6). Because methods with fewer groups pair neurons more often by chance, methods were compared by the excess relative to the co-membership of unconnected pairs. Relative to multiplex Leiden (0.060), this enrichment was higher for Leiden and Louvain (0.071), similar for the learned detector (0.057) and CEBRA (0.051; Holm-adjusted $P = 0.20$), and lower for t-SNE, UMAP, PCA, spectral clustering, NMF and Infomap (0.006–0.034; Holm-adjusted $P < 0.001$). Laplacian eigenmaps (0.112) and independent-component assemblies (0.227) had the highest enrichment, as for anatomy; assemblies did so with about 57 small groups, so that two neurons shared one in only 1.6% of windows, and their absolute excess was the smallest of all methods (0.004).

**Cell identity.** Sessions with at least five tagged neurons were analysed: 40 sessions from all 22 Sst-Cre mice and 9 sessions from 8 of the 11 Vip-Cre mice of Supplementary Note 6 (the other three had one to four tagged neurons per session). In the Sst-Cre mice, every method captured the SST tag only weakly once anatomy was controlled by the probe- and depth-preserving shuffle (excess AMI 0.001–0.012). Multiplex Leiden reached 0.003 (95% CI 0.002–0.005) and response clusters 0.002, a difference that was not significant ($P = 0.076$ before correction). Laplacian eigenmaps (0.012) and independent-component assemblies (0.007), which used more groups, exceeded multiplex Leiden (Holm-adjusted $P < 0.01$), and Louvain did so marginally (+0.0005; Holm-adjusted $P = 0.036$). SST neurons were spread over 3.2 of 3.9 communities on average, only slightly less evenly than untagged neurons from the same probe depths (normalized entropy $-0.024$, $P = 0.002$). No method captured the VIP tag (8 mice), although with 98 tagged VIP neurons in total small effects cannot be excluded. In leave-one-mouse-out classification of SST neurons, anatomy and firing rate gave an area under the ROC curve of 0.731 and adding the response time course 0.749. The node representation of the pretrained encoder added little beyond anatomy and rate (0.741; +0.011, 0.003 to 0.018; 15 of 22 mice; $P = 0.012$), less than the response time course ($P = 0.099$) and not reliably more than the raw coupling statistics that it receives as input ($P = 0.13$). Network-role features of the learned detector’s communities did not improve classification beyond anatomy, rate and response shape (+0.002, 0.000 to 0.004; $P = 0.056$; multiplex Leiden $P = 0.13$). Functional communities therefore did not isolate SST or VIP interneurons.

**Cohesion of tagged neurons.** Because a single tagged type is a rare binary label, its adjusted mutual information with any partition is small; in the two-photon data below, Sst interneurons scored against all other neurons in the same way gave 0.005, similar to the Allen SST tag (0.003), whereas the full subclass label gave 0.033 (17 of 17 sessions). Measured as cohesion, tagged SST neurons shared communities more often than untagged neurons at the same probe positions and depths (mean $z = 1.29$; 19 of 22 mice; $P < 0.001$; learned detector 18 of 22, $P < 0.001$); within visual cortex the effect was weaker (15 of 22 mice, $P = 0.052$; learned detector 17 of 22, $P = 0.040$). No cohesion was found for VIP neurons (8 mice).

**Transcriptomic identity in two-photon recordings.** These recordings contain 17 sessions from four mice. $P$ values in this paragraph are from sign-flip tests across sessions and describe these sessions; across four mice the smallest possible exact two-sided $P$ is 0.125, so consistency across animals is reported as the number of mice with an effect in the same direction. In the recordings of ref. [3], running reduced community agreement (coefficient $-0.0128$; 14 of 17 sessions, all 4 mice; $P < 0.001$; learned detector $-0.0141$, 16 of 17 sessions, all 4 mice; $P < 0.001$; partitions of the two methods agreed with AMI 0.69). Communities were aligned with interneuron subclass beyond depth (mean $z = 7.4$; 13 of 17 sessions above $z = 1.645$; all 4 mice; $P < 0.001$) and beyond depth and position in the field ($z = 6.9$; 13 of 17; all 4 mice; $P < 0.001$; learned detector $z = 7.0$, 13 of 17, all 4 mice). Pairs of the same subclass were more often in the same community than pairs of different subclasses at the same distance and depth (co-membership +0.068; 15 of 17 sessions; all 4 mice; $P < 0.001$; identical with the learned detector). Response-profile clusters with as many groups as communities were also aligned with subclass ($z = 3.7$; 14 of 17 sessions), but less than communities (difference 3.6; 13 of 17 sessions; $P = 0.003$; learned detector 3.7, 14 of 17, $P = 0.002$), in three of the four mice. The alignment was modest in absolute terms (excess AMI 0.075). Interneurons changed community with running more than excitatory neurons (+0.013; 12 of 17 sessions; $P = 0.003$). The first principal component of gene expression, an approximation of the published transcriptomic axis, was associated with running-related switching when all neurons were pooled ($P = 0.013$) but not consistently across sessions (9 of 17 sessions; Spearman correlation negative in 10 of 17, $P = 0.27$) and not with the learned detector ($P = 0.074$); subclasses differed in switching within sessions (Kruskal–Wallis, $P < 0.001$) but their order was not consistent across sessions and mice. Neither the transcriptomic axis nor subclass is therefore claimed to predict which interneurons switch.

**Replication attempt in barrel cortex.** In layer 2/3 two-photon recordings of mouse barrel cortex with decoded transcriptomic types [4] (7 mice; 88 distinct fields, of which 34 had at least 15 decoded neurons of at least two types; dF/F binned at 0.25 s because deconvolved traces were not available), communities were not aligned with type beyond position in the field (mean $z = 0.31$; 4 of 7 mice positive; $P = 0.12$; pair model +0.015, 6 of 7 mice, $P = 0.064$), nor among excitatory types alone ($P = 0.91$). Few decoded neurons per field, mostly of two excitatory types, limit this test. Task blocks reduced community agreement relative to passive blocks ($-0.014$; 6 of 7 mice; $P = 0.047$).

#### Supplementary Note 12: Stable core and flexible neurons

In the 99 discovery sessions (52 mice), the nine task windows of each session were split into odd (five windows, ten pairs) and even windows (four windows, six pairs), so that the two halves shared no community fit. A neuron’s mean excess partner retention in one half was correlated with that in the other (Spearman $r = 0.648$, 95% CI 0.631–0.664), also after firing rate, area and depth tertile were regressed out (partial $r = 0.615$, 0.599–0.631; 52 of 52 mice; one-sided $P < 0.001$). Communities of the learned detector gave the same result (partial $r = 0.614$, 0.596–0.631). The most stable third of neurons in one half kept more partners in the other half than the least stable third (mean excess retention 0.327 versus 0.123). Running reduced retention in both groups, more in absolute terms in the stable core ($-0.0151$ versus $-0.0100$ per standard deviation of running difference; difference $-0.0052$, $-0.0100$ to $-0.0007$; $P = 0.035$; learned detector $-0.0059$, $P = 0.010$) but less relative to the mean (4.6% versus 8.1%; difference in relative coefficient $+0.038$, 0.006 to 0.070; $P = 0.027$). Running therefore reorganized the stable core as well as the periphery.

Across neurons of a session, stability over all window pairs was lower for neurons with a high participation coefficient ($-0.088$ per standard deviation, $-0.092$ to $-0.084$; negative in all 52 mice; Holm-adjusted $P < 0.001$) and higher for hubs within a community (within-community degree $z$, $+0.009$, 0.006 to 0.012; 44 of 52 mice; $P < 0.001$). Higher firing rate ($-0.005$) and stronger running modulation of firing rate ($-0.007$) were associated with slightly lower stability (both $P < 0.001$), and depth within probe had no clear effect ($+0.003$; $P = 0.050$). With these covariates, neurons of the hippocampus ($-0.020$), thalamus ($-0.020$) and midbrain ($-0.025$) were less stable than those of visual cortex (each $P \leq 0.001$); without covariates, mean stability was 0.28 in midbrain, 0.24 in visual cortex, 0.23 in hippocampus and 0.22 in thalamus. Because the participation coefficient is computed on the same communities whose stability is measured, part of its association with stability is expected by construction: a neuron whose links are shared between communities can be assigned to either. Results per mouse are in Supplementary Data 1 (section 17).

The stable core did not depend on the grouping method. Applying the same cross-validated test to the saved partitions of all benchmark methods, a neuron’s partner retention in odd windows predicted its retention in even windows in every method and every mouse (partial Spearman $r$: multiplex Leiden 0.615, learned detector 0.614, Leiden 0.611, Louvain 0.602, PCA with $k$-means 0.600, CEBRA 0.594, Infomap 0.579, spectral clustering 0.577, NMF 0.572, UMAP 0.565, ICA assemblies 0.560, t-SNE 0.541, Laplacian eigenmaps 0.410, graph encoder per window 0.298; 52 of 52 mice each, 48 for Infomap). It was not lower with the learned detector, Leiden, Louvain or PCA than with multiplex Leiden (Holm-adjusted $P \geq 0.23$) and was lower with each of the other methods (Holm-adjusted $P \leq 0.040$ over 13 comparisons; Fig. 8h). Methods differed in the number of groups: multiplex Leiden, Leiden, Louvain and the learned detector found a median of four groups per window, whereas PCA with $k$-means, spectral clustering, NMF, UMAP and t-SNE split neurons into two groups in 75–93% of windows, so that for them partner retention reflects mainly whether a neuron stays on the same side of a single division. The stable core is therefore a property of the neurons, which community detection on the coupling graph reveals at least as clearly as other methods and at a finer grain than PCA.

#### Supplementary Note 13: Network roles of interneurons

**Hubs and firing rate.** For each neuron and window we computed degree, within-community degree $z$, participation coefficient and betweenness on the three layer graphs used by multiplex Leiden (density 0.10), and called the 10% of neurons with the highest degree hubs. In the discovery dataset (52 mice), centrality was only moderately related to firing rate (Spearman $\rho$ with degree 0.23; IBL 0.15), and 54% of hubs were in the top third of firing rates (IBL 41%; chance 33%). Defining hubs instead by within-community degree ($z \geq 1$), and calling them connector hubs if their participation coefficient was at least 0.3 and provincial hubs otherwise, connector hubs made up 11% of neurons and provincial hubs 4% (IBL 6% and 2%). Hubs are therefore biased towards faster neurons but are mostly not explained by rate, and the cell-type comparisons below used centrality ranks from which log activity (two-photon) or log firing rate (electrophysiology) had been removed within session.

**Transcriptomic interneurons.** In the two-photon recordings of ref. [3] (17 sessions, 4 mice), $P$ values are from tests across sessions, and consistency across animals is given as the number of mice (Supplementary Note 11). Inhibitory neurons had more links than excitatory neurons of matched activity (rate-adjusted degree $+0.053$; 15 of 17 sessions; all 4 mice; $P = 0.007$), were more often hubs (16 of 17 sessions; $P < 0.001$) and had higher within-community degree (15 of 17 sessions; $P < 0.001$). Their participation coefficient was lower in every session (0 of 17 positive; $P < 0.001$): inhibitory hubs were provincial, linked within their own community rather than across communities. Interneurons also changed hub status with running more than excitatory neurons (14 of 17 sessions; all 4 mice; $P < 0.001$), Pvalb neurons most.

**Optotagged interneurons.** In the Allen recordings, with the same rate adjustment and sign-flip tests across mice, tagged SST neurons had higher degree than untagged neurons ($+0.055$; 17 of 22 mice; $P < 0.001$), higher within-community degree (20 of 22 mice) and betweenness (19 of 22 mice), and lower participation (4 of 22 mice positive; $P = 0.007$). Tagged VIP neurons also had higher degree (+0.066; 8 of 8 mice; $P = 0.008$) and within-community degree (8 of 8 mice), without a difference in participation. Without rate adjustment, tagged neurons were slightly less often hubs (SST 0.094 versus 0.103), so the excess appears only relative to neurons of similar rate. Across transcriptomic and optogenetic identification, SST interneurons were therefore provincial hubs. VIP neurons were central in the Allen recordings but peripheral in the two-photon recordings (Supplementary Note 14); with 8 VIP mice this discrepancy is unresolved. These analyses were post hoc and descriptive.

#### Supplementary Note 14: Cell types as communities and centrality

**Centrality by subclass.** In the two-photon recordings (17 sessions, 4 mice; $P$ values across sessions), the five interneuron subclasses differed in every rate-adjusted centrality measure (Kruskal–Wallis with within-session permutation, each $P < 0.001$). Pvalb and Sst neurons ranked highest in degree (mean within-session percentile 0.61 for both; above the session median in 14 and 13 of 17 sessions), whereas Vip neurons were peripheral (0.36; 1 of 17 sessions). Together with the low participation of inhibitory neurons (Supplementary Note 13), Pvalb and Sst neurons were thus central within their own communities.

**Cell types as communities.** If cell types were the communities of the network, a partition by cell type should have high quality, and community detection started from it should keep it. In each window we ran multiplex Leiden from three starts: the default start of the main analysis; initial communities equal to the transcriptomic subclass (excitatory, unassigned inhibitory and each interneuron subclass); and the same labels permuted within session. Cell types used directly as communities had very low modularity (0.015, against 0.198 for the optimized partitions and −0.002 for permuted labels). Started from cell types, Leiden reached the same modularity as from the default start (−0.3%, within the bound of 1% set in advance) but kept only a trace of the start: AMI with subclass among the five interneuron subclasses was 0.088, against 0.084 from the permuted and 0.084 from the default start, higher than from the permuted start in 13 of 17 sessions ($P = 0.029$) and in 3 of 4 mice. No significance threshold had been set for this comparison, and because the difference did not hold in every mouse it is not claimed.

**Cell types from network roles.** In leave-one-mouse-out multinomial logistic regression, a neuron’s network position (degree, within-community degree, participation and betweenness) added to activity, depth and position in the field in predicting the five interneuron subclasses (balanced accuracy 0.42 against 0.33; chance 0.20; all 4 held-out mice), and added little for excitatory versus inhibitory identity (+0.011; all 4 mice). The node representation of the pretrained encoder, which was never trained on cell types, gave 0.44 with the same baseline (+0.104 over the baseline, 4 of 4 mice), slightly but not consistently more than the network roles (+0.021; 3 of 4 mice). Cell identity therefore shapes how a neuron is connected, as hub, provincial or connector, more than which community it joins.

#### Supplementary Note 15: Return after running and reproducibility of running configurations

**Rest–run–rest.** Mice switched between running and immobility every few seconds, so single running bouts did not contain enough presentations to fit communities. In each Visual Coding session we therefore pooled running presentations (speed above 10 cm $s^{-1}$) chosen evenly over the natural-scene blocks and paired each with the nearest unused still presentation (below 2 cm $s^{-1}$) before it and the nearest unused still presentation after it in the same block, giving three sets of equal size (at least 240 presentations; median 612). Of the 32 sessions, those of 19 mice had enough presentations. In these mice, communities at rest before and after running agreed with each other (excess AMI 0.195) more than either agreed with communities during running (0.081 and 0.092; return index +0.108; 19 of 19 mice; $P < 0.001$; Fig. 3i), although the two rest sets were further apart in time (median 40 s) than either was from the running set (21 and 14 s), so that elapsed time worked against the effect. The return was present in the rate-stable third of neurons (+0.095; 19 of 19 mice), after spike thinning to the lowest rate of the three sets (+0.111; 19 of 19 mice) and with spectral clustering (+0.154; 18 of 19 mice). In the discovery dataset, mice ran during most presentations and only four sessions (four mice) had enough still presentations; the return index was positive in all four (+0.232; $P = 0.125$, the smallest attainable with four mice).

**Separate running periods.** If running only made communities noisier, two separate running periods would not resemble each other more than a running period resembles a still period. We split each Visual Coding session at its median presentation time and selected, in each half, the same number of running and still presentations (median 648; 15 mice with at least 240 of each in both halves). All four comparisons between halves spanned the same two halves of the session. Running periods of the two halves agreed with each other (0.164) more than with still periods of the other half (0.113 and 0.094; reproducibility index +0.061; 14 of 15 mice; $P < 0.001$; Fig. 3j); still periods agreed most (0.288), and agreement within the same state exceeded agreement across states (state index +0.123; 15 of 15 mice; $P < 0.001$). Communities were estimated less reliably during running than during immobility (split-half agreement −0.084; lower in 15 of 15 mice), yet normalizing each agreement by the reliability of the two sets left the index positive (+0.91; 15 of 15 mice; $P < 0.001$). The index was also positive in the rate-stable third (+0.036; 10 of 15 mice; $P = 0.021$), after spike thinning (+0.019; 10 of 15 mice; $P = 0.018$) and with spectral clustering (+0.155; 12 of 15 mice; $P = 0.003$), although it was smaller with the rate controls. Running presentations pooled from different parts of a session therefore formed a reproducible, running-specific configuration, rather than running only reducing the stability of communities.

#### Supplementary Note 16: Running, engagement and the segregation of communities

**Other coupling measures.** Communities were also fitted to networks of millisecond synchrony (spike time tiling coefficient, 10-ms lag) and of directed lag-1 predictability (Granger-type partial correlation, symmetrized) in the task windows of the discovery dataset. These partitions were related to the correlation communities but clearly different (excess AMI with the correlation communities of the same window 0.26, 0.11–0.36, for synchrony and 0.39, 0.21–0.50, for Granger networks). Running reorganized each of them beyond firing rate (synchrony −0.0103, −0.0149 to −0.0060, 39 of 52 mice; Granger −0.0160, −0.0201 to −0.0122, 48 of 52 mice; each Holm-adjusted $P < 0.001$; correlation communities in the same model −0.0136, 46 of 52 mice), in Visual Coding (synchrony −0.0146, 24 of 31 mice; Granger −0.0209, 28 of 31 mice; each $P < 0.001$), for transfer-entropy networks (−0.0075, −0.0103 to −0.0049; 40 of 52 mice; $P < 0.001$) and with the learned detector (synchrony −0.0115, 41 of 52 mice; Granger −0.0160, 49 of 52 mice), whose Granger partitions closely tracked those of multiplex Leiden.

**Segregation.** Per window we measured modularity, system segregation [5], $S = (\bar{z}_{\mathrm{w}} - \bar{z}_{\mathrm{b}})/\bar{z}_{\mathrm{w}}$, where $\bar{z}_{\mathrm{w}}$ and $\bar{z}_{\mathrm{b}}$ are the mean coupling $z$ (averaged over the three layers) of pairs in the same and in different communities, over the pairs used for fitting (undefined when $\bar{z}_{\mathrm{w}} \leq 0$), average path length within the largest community, participation coefficient and the fraction of links between communities, and regressed each on running speed, engagement (reward rate), time and mean log rate within session. Running did not change segregation or integration of correlation networks (segregation +0.0001, $\mathrm{P} = 0.99$; modularity +0.0001 per standard deviation of running, 95% CI −0.0024 to 0.0024, $\mathrm{P} = 0.94$, against a mean modularity of 0.27; path length $\mathrm{P} = 0.35$; participation $\mathrm{P} = 0.70$; Holm-adjusted $\mathrm{P} = 1.0$), and its effects in synchrony and Granger networks were small and pointed in opposite directions (Granger modularity $P = 0.033$, synchrony participation $P = 0.049$, uncorrected). In a secondary, exploratory analysis, modularity rose with engagement in all three networks (per standard deviation: correlation +0.0056, 39 of 52 mice; synchrony +0.0030, 38 of 52; Granger +0.0082, 41 of 52; each $P < 0.001$); Granger networks also had lower participation (−0.0088; $P = 0.0006$) and fewer links between communities ($P = 0.0002$). Reward rate and time were anticorrelated (median $r = -0.41$). With hit rate and a quadratic time term the rise held (correlation +0.0057, 42 of 52 mice; synchrony +0.0025, $P = 0.005$; Granger +0.0090); with a binary engaged indicator it was weaker ($P = 0.027$, 0.23 and 0.010).

**Task and replay.** Adjusted for mean and spread of log rate, task windows of the discovery dataset were more modular than replay windows (+0.040; 43 of 52 mice; Holm-adjusted $P < 0.001$), with fewer links between communities (−0.045; $P < 0.001$) and lower participation (−0.032; $P = 0.0002$); rates differed little (−0.14 log units). The prespecified comparison of time-adjacent windows with rate adjustment could not be estimated reliably (four windows, four parameters); without adjustment, adjacent task and replay windows, with nearly equal rates, gave +0.030 (40 of 52 mice; $P < 0.001$; post hoc). In the IBL recordings, task windows fired more (+0.61 log units) and the unadjusted difference (+0.021; 91 of 124 mice) disappeared with rate adjustment (+0.007; $P = 0.21$). The prespecified test, which required both datasets, was therefore not met.

**Hubs.** Running changed which neurons were hubs beyond which neurons fired most (hub-set Jaccard −0.024 per standard deviation of running difference; 44 of 52 mice; $P < 0.001$; engagement $-0.020$, 42 of 52), although hub sets were less stable across windows than top-rate sets (Jaccard 0.44 versus 0.66). Hubs are defined on the same graphs as communities, so this restates the main result at the level of single neurons.

#### Supplementary Note 17: Slow population synchrony and community reorganization

**Synchrony index.** Locomotion desynchronizes sensory cortex [6, 7]. To measure this from spikes, we summed the spikes of all analysed units in each window in 2-ms bins and subtracted the mean response to each stimulus. Power in the 1–4 Hz band of the Welch spectrum (8-s Hann segments, 50% overlap), excluding $\pm$ 0.25 Hz around harmonics of the presentation rate, was divided by the Poisson floor (mean power at 150–240 Hz, proportional to the total rate) and log-transformed, so that the index does not depend on firing rate. Beta (15–30 Hz) and gamma (30–80 Hz) bands were secondary.

**Running and synchrony.** In the discovery dataset, across the task windows of a session, faster running went with lower slow synchrony (mean Spearman $\rho = -0.46$; 48 of 52 mice; $P < 0.001$; beta $\rho = -0.12$, $P = 0.017$; gamma $\rho = +0.08$, $P = 0.10$). In Visual Coding, running lowered slow synchrony in all 31 mice ($\rho = -0.78$; $P < 0.001$; beta $\rho = -0.46$, 26 of 31 mice). Windows that differed more in slow synchrony had less similar communities beyond their time gap, running difference and firing-rate agreement ($-0.123$ per $\log_{10}$ unit; 38 of 52 mice; $P < 0.001$), and this replicated in Visual Coding ($-0.075$; 21 of 31 mice; $P = 0.005$; Fig. 3k). Beta and gamma differences did not predict agreement (Holm-adjusted $P \geq 0.14$ in the discovery dataset, 0.19 in Visual Coding).

**Synchrony does not carry the running effect.** Including the synchrony difference reduced the running coefficient by only 9% (from $-0.0059$ to $-0.0054$; 95% CI $-4$ to 24%; $P = 0.23$), and running remained negative in 46 of 52 mice. In Visual Coding the reduction was again 9% (from $-0.0087$ to $-0.0079$; $-3$ to 26%; $P = 0.26$). A reduction of at least a quarter had been set as the criterion for statistical mediation; it was not met in either dataset. Running and slow synchrony are therefore two separate correlates of community reorganization.

**Cell types.** Locking of single neurons to the slow fluctuations of the rest of the population (1–4 Hz coherence) fell slightly with running on average ($\rho = -0.05$). Optotagged SST (22 mice) and VIP neurons (8 mice) were not more locked than rate-matched untagged neurons on the same probe (SST $-0.003$, $P = 0.11$; VIP $-0.002$, $P = 0.79$), and running did not change their locking differently (SST $-0.036$, $P = 0.06$; VIP $+0.037$, $P = 0.40$; all Holm-adjusted $P \geq 0.25$). In an exploratory analysis of the transcriptomically identified two-photon recordings [3] (four mice; 0.1–1 Hz), Pvalb ($+0.061$; 16 of 16 sessions) and Vip neurons ($+0.017$; 14 of 17 sessions) were more locked than activity-matched neurons, and Sst neurons were not ($P = 0.49$), but no type changed its locking with running differently from matched neurons (all $P \geq 0.38$).

#### Supplementary Note 18: Reorganization across brain structures

**Partners within and between structures.** We measured each neuron’s excess partner retention separately among candidate partners in its own structure (visual cortex, hippocampus, thalamus or midbrain) and in all other structures (50 mice, 58,927 neurons). Running reduced both (within $-0.0057$, between $-0.0074$ per standard deviation of running difference; positive in only 6 and 9 of 50 mice), with no difference between them ($+0.0017$, 95% CI $-0.0002$ to 0.0052; 28 of 50 mice; $P = 0.34$; relative to mean retention $P = 0.68$). Baseline retention was the same within and between structures (0.192 versus 0.194), so communities spanned structures. In Visual Coding (25 mice, 15,419 neurons), slightly more partners were lost between structures ($+0.0023$; $P = 0.017$; relative $P = 0.21$). Restricting candidate partners to neurons on other probes gave the same result (within $-0.0056$, 43 of 50 mice negative; between $-0.0071$, 41 of 50; difference $+0.0015$; $P = 0.30$), so the equal loss is not a same-probe artefact.

**Links between structures.** In each window we built a graph at 10% density on the neurons of these structures and computed each neuron’s regional participation, $1 - \sum_{\mathrm{r}} (k_{\mathrm{ir}}/k_{\mathrm{i}})^2$ over structures $r$, and the bridging neurons (top 10% of degree and top third of participation). With reward rate, time and mean firing rate in the model (96 sessions, 50 mice), faster running raised the fraction of edges linking different structures ($+0.66$ standard deviations per standard deviation of running; 47 of 50 mice), regional participation ($+0.59$; 46 of 50 mice; both

Holm-adjusted $P < 0.001$) and, weakly, the fraction of bridging neurons (+0.19; 32 of 50 mice; $P = 0.039$; Fig. 4g). The first two held for edges between different probes only (+0.65 and +0.59; $P < 0.001$; bridging fraction +0.17, $P = 0.13$) and with structure-specific firing rates as covariates, either their dispersion (+0.58 and +0.53) or one structure at a time (+0.44 to +0.72; all $P < 0.001$). Engagement also raised the between-structure edge fraction (+0.22; 33 of 50 mice; $P < 0.001$) but not participation ($P = 0.09$). Which neurons acted as bridges changed with running: the overlap (Jaccard index) of bridging neurons between two windows fell as their running difference grew (−0.016; 46 of 50 mice; $P < 0.001$).

**Shared reorganization.** Communities fitted within each structure alone lost agreement with running in every structure (per standard deviation: visual cortex −0.012, hippocampus −0.015, thalamus −0.009, midbrain −0.016; all negative in Visual Coding, $P \leq 0.01$); pupil size had no clear effect. Residual changes beyond time and behaviour were correlated between structures (+0.111, 0.086–0.137; 46 of 50 mice; $P < 0.001$; Visual Coding +0.124, 0.070–0.185; 21 of 25 mice; $P < 0.001$; Fig. 4h). In a post hoc control for probe drift, between groups on different probes the correlation was smaller but present (+0.030, 0.025–0.036; 48 of 52 mice; $P < 0.001$; Visual Coding +0.012, 0.000–0.024; 23 of 31 mice; $P = 0.031$). No structure reliably reorganized first at 90-s resolution: thalamus did not lead visual cortex (asymmetry −0.048; positive in 19 of 47 mice; Holm-adjusted $P = 0.10$), nor did midbrain (+0.001; $P = 0.96$; other pairs $P \geq 0.26$).

#### Supplementary Note 19: Tuning of core versus flexible neurons

We asked whether neurons that keep their community partners (core) differ in stimulus tuning from those that exchange them (flexible). For each neuron, stability was its mean excess partner retention over all task-window pairs. From responses to the image presentations of the task windows we computed four features: a visual response index (early minus late response after image onset, relative to their sum), image selectivity (lifetime sparseness across the eight images), tuning reliability (correlation of image tuning between odd and even presentations) and the change response (log ratio of the response to image changes and to repeated images). Responses to omitted images could not be assessed because omitted presentations were not part of the prepared data. Within each session, stability was related to each feature by partial Spearman correlation after log firing rate, depth and area; mouse means were tested with sign-flip tests and Holm adjustment over the four features (52 mice).

Core neurons responded more to image changes than flexible neurons (+0.077; 44 of 52 mice; Holm-adjusted $P < 0.001$; median change ratio 0.122 versus 0.095; Fig. 5g). They were not more image-selective (−0.017; 18 of 52 mice; Holm-adjusted $P = 0.059$) or more reliable in their image tuning (Holm-adjusted $P = 0.20$), and their visual response index did not differ clearly (+0.026; 30 of 52 mice; Holm-adjusted $P = 0.054$). When communities were defined on the first task block only, core neurons again responded more to image changes in the remaining task data (+0.157; 48 of 52 mice; Holm-adjusted $P < 0.001$; Fig. 6g), slightly more to licks (+0.039; 34 of 52 mice; Holm-adjusted $P = 0.035$) and not more to reward (+0.015; Holm-adjusted $P = 0.39$). The stable core therefore carries the task-relevant change signal beyond firing rate, without being a more sharply or reliably tuned population. Stability was measured over all task windows, including those in which responses were evaluated, so these stability–response associations are descriptive.

#### Supplementary Note 20: Removal of activity shared with interneurons

**Allen optotagged interneurons.** In the sessions with at least five optotagged neurons (40 sessions from 22 Sst-Cre mice; 9 sessions from 8 Vip-Cre mice), we removed from every other neuron the activity it shared with the tagged population. In each sub-window of 160 presentations, each analysed neuron’s stimulus-residual activity was regressed on the leading principal components of the tagged neurons’ residual activity (at most five) and the fit was subtracted; coupling, multiplex Leiden communities and the running model were then computed as in the main analysis. As a control, the same procedure removed the activity shared with a pseudo-tagged set, made of the untagged neuron on the same probe with the closest firing rate to each tagged neuron. The same neurons were analysed in the intact, tag-removed and pseudo-removed conditions. Removing SST activity weakened the running coefficient slightly relative to intact data (−0.0139 to −0.0111), but removing the matched neurons did the same (−0.0107). The prespecified contrast, tag-removed minus pseudo-removed running coefficient, was not different from zero for SST (−0.0004; $P = 0.74$; 95% CI −0.0027 to 0.0019) or VIP neurons (−0.0014; $P = 0.62$; −0.0065 to 0.0035, against an intact effect of −0.0249), and the intervals excluded a weakening larger than about 14% of the intact effect (Extended Data Fig. 5b). The learned detector gave the same result (SST −0.0007, $P = 0.66$; VIP −0.0002, $P = 0.95$), and the running effect remained negative after SST or VIP removal in 16 of 22 and 7 of 8 mice. VIP sessions had few tagged neurons (median 7.5 per session, against 48 for SST), so the VIP null is weaker evidence than the SST null.

**Fast time scales.** Because interneurons act within milliseconds to tens of milliseconds, we repeated the test with spikes rebinned from the raw recordings. Shared activity was removed at 10-ms resolution and the residuals were summed back into the 100-ms bins of the main estimator, so that the network definition was unchanged. The contrast remained null (SST +0.0002, 11 of 22 mice weaker, $P = 0.85$; VIP +0.0031, 5 of 8 mice, $P = 0.27$; Holm-adjusted $P = 0.85$ and 0.53), as it did with removal and coupling both at 20 ms (SST +0.0020, $P = 0.16$; VIP −0.0001, $P = 0.98$; Extended Data Fig. 5b).

**Transcriptomic subclasses (exploratory).** In the two-photon recordings with transcriptomic subclasses [3] (17 sessions, 4 mice), which contain more Vip neurons per session than the Allen recordings and also Pvalb neurons, we applied the same procedure post hoc to each subclass, with pseudo-sets matched in activity. Running reduced agreement in the intact data (−0.0365; 17 of 17 sessions). Removing Vip (−0.0016; 1 of 4 mice weaker; $P = 0.20$), Pvalb (+0.0008; 2 of 4 mice; $P = 0.57$) or Sst activity (+0.0005; 3 of 4 mice; $P = 0.68$) did not weaken the running effect more than removing matched neurons, and the intervals excluded a weakening larger than 2%, 9% and 7% of the effect. These $P$ values are from sign-flip tests across sessions and describe these sessions; with four mice, consistency across animals cannot be tested. The running reorganization therefore did not depend on activity shared with any single sampled interneuron class beyond what matched neurons carry.

#### Supplementary Note 21: Optogenetic activation of SST or VIP interneurons

**Primary test.** Every Allen session ended with an optotagging block of 150 one-second raised-cosine light pulses and 150 10-ms pulses at three light levels, delivered to Sst-Cre;Ai32 (22 mice), Vip-Cre;Ai32 (11 mice) and wild-type mice (19 mice), which received the same light without opsin and controlled for light artefacts. We fitted communities to light-on epochs (0.25–0.75 s after pulse onset) and light-off epochs (0.5 s before onset) and compared them by excess AMI, with the agreement of rate tertiles of the same epochs as a covariate. Light lowered community agreement in ChR2 mice (SST 0.120, VIP 0.133, wild type 0.194), but rate-tertile agreement fell more (0.32, 0.41 and 0.65). Adjusted for rate agreement and the number of neurons, ChR2 mice did not differ from wild type (+0.003; $P = 0.91$; SST −0.004, $P = 0.93$; VIP −0.002, $P = 0.93$; rate-stable half −0.030, $P = 0.24$). Because the rate covariate is itself changed by the light, this adjustment is conservative, and the test cannot separate an organizational effect from the rate change. With whole pulses and all light-off periods (about 150 s each), agreement roughly doubled (SST 0.24, VIP 0.21, wild type 0.28) and the adjusted contrast remained null (+0.002; $P = 0.94$; rate-stable half +0.006, $P = 0.86$; see also Supplementary Note 6).

**Light level.** Agreement fell with light level in all groups and more in ChR2 mice (SST 0.170 to 0.134, VIP 0.139 to 0.100, wild type 0.174 to 0.161), as did rate agreement (0.56 to 0.44, 0.61 to 0.46, 0.73 to 0.65). Beyond rate, the level-by-genotype interaction was not significant (−0.0074; $P = 0.11$; learned detector $P = 0.57$). In rate-stable neurons the learned detector gave a steeper slope in VIP mice (−0.022; $P < 0.001$), but only 5 of 11 VIP mice were steeper than the wild-type median and one mouse had an extreme slope, so we do not interpret it. Light did not change the number of communities (ChR2 minus wild type +0.21; $P = 0.37$). VIP activation reduced the fraction of partners a neuron kept (−0.081 relative to wild type; $P = 0.006$), but this measure was not adjusted for rate, and VIP mice changed rate more than wild-type mice (median |log rate change| 0.18 versus 0.085).

**Synchrony and Granger coupling.** With synchrony coupling (spike time tiling coefficient, 10 ms), light lowered agreement in ChR2 mice beyond rate (−0.087; $P = 0.003$), which did not meet the threshold fixed in advance (Holm-adjusted $P < 0.01$ over the five optogenetic tests; observed Holm-adjusted $P = 0.016$); Granger coupling showed no effect (−0.012; $P = 0.70$). Because light drives tagged neurons together on every pulse, we repeated the synchrony test with a null that shifted spike trains by whole epochs and so preserved light-locked co-firing. Wild-type agreement was unchanged (+0.003), whereas agreement rose in every ChR2 mouse (22 of 22 SST,

11 of 11 VIP), and the contrast halved and was no longer significant (−0.040; $P = 0.20$). The synchrony result therefore largely reflected light-evoked co-firing.

**Segregation and coupling of the tagged neurons (exploratory).** Light did not change system segregation (+0.007; $P = 0.85$), modularity ($P = 0.30$), path length within the largest community ($P = 0.21$) or participation ($P = 0.44$) relative to wild type (Holm-adjusted $P \geq 0.82$), and no segregation measure changed with light level beyond rate (smallest $P = 0.025$). Tagged SST neurons lost coupling to each other (−0.083; 18 of 22 mice) and to untagged neurons (−0.018; 20 of 22 mice) relative to pseudo-tagged neurons, but untagged neurons matched in light-induced rate change decoupled at least as much (−0.169 and −0.046, against −0.117 and −0.036 for tagged neurons; tagged minus matched $P = 0.092$ and 0.049), so the decoupling follows strong drive rather than SST identity. In 8 VIP mice, tagged neurons kept their coupling to the rest of the network while rate-matched neurons lost it (+0.054; $P = 0.008$), an isolated observation that we do not claim.

**Running direction.** VIP activation did not move pairwise coupling in the direction that running moves it more than light alone did (alignment VIP +0.004, wild type +0.005; difference −0.001, $P = 0.91$); SST activation did not either (+0.008 relative to wild type; $P = 0.11$). We therefore did not detect an additional change in community organization after adjustment for rate-order agreement.

#### Supplementary Note 22: Circuit model

To ask which form of running-related input could reorganize communities beyond firing rate, we simulated a stabilized supralinear rate network [8] of 500 neurons (400 excitatory, 40 PV, 30 SST and 30 VIP) with connection probabilities between classes from measured cortical connectivity [9]. Excitatory neurons were wired in eight assemblies and received input noise partly shared within their assembly, so that the network had communities that recurred between windows (excess AMI 0.22, against 0.27 in the recordings). Images were flashed in the format of the Allen Visual Behavior task, Poisson spikes were generated from the rates, and running alternated between bouts and rest with a probability that varied across nine windows. Running added input to VIP, SST, PV or excitatory neurons, or uniformly to all neurons; in a control, it multiplied every neuron’s output rate by the same gain without changing the dynamics. The amplitude of each mechanism was calibrated so that running changed excitatory firing rates by the same amount (mean |log rate change| 0.20); input to VIP neurons alone could reach only 0.161. Each mechanism was run in 20 simulated mice and analysed with the pipeline used for the recordings.

No input mechanism reproduced the reorganization: with rate-tertile agreement as a covariate, the running coefficient was positive or near zero (VIP +0.021, uniform +0.020, excitatory +0.003, PV −0.002, SST −0.008), whereas it was negative in the recordings (Extended Data Fig. 5c). The gain-only control, in contrast, produced a negative coefficient with the rate-tertile covariate (−0.012; $P = 0.001$) and in the rate-stable third of neurons (−0.013; $P = 0.002$), although it did not reproduce the return of communities after running. A uniform gain leaves the rank order of firing rates unchanged, so rate tertiles cannot detect it, and no neuron is rate-stable; it changes the signal-to-noise ratio of spike counts and therefore the measured coupling. Because the control was required to fail these tests, the model could not, as specified in advance, be used to select a mechanism.

We then applied spike thinning, which equalizes each neuron’s rate across windows. After thinning, the gain-only coefficient was zero (0.000; 8 of 20 simulated mice negative; $P = 1.00$), and no input mechanism reached $P < 0.01$ (uniform input −0.004, $P = 0.03$; others between −0.002 and +0.001; Extended Data Fig. 5c). Thinning therefore removes the gain-only artefact that the rate-tertile and rate-stable controls do not, and because the running effect in the recordings survived thinning (Fig. 3f), a uniform change in gain does not explain it. The model validates the thinning control; it does not identify the mechanism of the reorganization.

#### Supplementary Note 23: Transfer to calcium imaging and smaller recordings

**Calcium imaging.** In an exploratory analysis added after these data had been examined with multiplex Leiden, we applied the learned detector, pretrained on Neuropixels coupling and not retrained, to one-photon calcium imaging of nucleus accumbens shell neurons during appetitive Pavlovian conditioning [10]. Cells were extracted with CNMF-E and accepted with the authors’ thresholds; denoised activity was binned at 5 Hz, the cue-locked mean response was removed, and coupling was the correlation $z$ against 20 circular shifts, excluding pairs whose centroids were closer than 15 pixels. Each half of a session was divided into three consecutive layers, and multiplex Leiden and the learned detector were fitted to the same layers (density 0.20). Sessions with at least 15 cells were used, and mice with at least three such days were included (24 mice). Communities of the learned detector agreed between the two halves of a session (excess AMI 0.145; positive in 24 of 24 mice) as much as those of multiplex Leiden (0.147; 24 of 24 mice; paired difference −0.002, 11 of 24 mice, $P = 0.75$), and the two methods’ partitions of the same half agreed closely (excess AMI 0.80). With CaImAn’s default, less strict cell thresholds (25 mice), stability was 0.150 and 0.155 ($P = 0.23$). Training the encoder on these data, by fine-tuning or from scratch with held-out mice, did not change stability (fine-tuned 0.144, from scratch 0.150, frozen 0.145; fine-tuned minus frozen −0.001, $P = 0.84$). On the first conditioning day, communities were not aligned with position in the field of view (excess AMI −0.000), and coupling was nearly unrelated to distance ($r = 0.03$), so optical crosstalk did not account for them.

**Fewer neurons.** In the 98 Allen discovery sessions (52 mice), we drew random subsets of 30, 60, 120 or 240 neurons (three draws per size and session, the same neurons in every window of a draw) and fitted both methods to the restricted coupling layers. The learned detector was as reliable as multiplex Leiden at every size (difference in agreement between adjacent windows 0.000, −0.0003, −0.0016 and −0.0017; Holm-adjusted $P \geq 0.29$), so it offered no advantage in small recordings. Windows that differed more in running had less similar communities already with 30 neurons (multiplex Leiden −0.008, 44 of 52 mice; learned detector −0.008, 39 of 52 mice; both $P < 0.001$), and the effect grew with the number of neurons (−0.017 with 240 neurons; 49 and 47 of 52 mice). The learned detector is therefore a transferable equivalent of multiplex Leiden, and the running effect does not require large recordings.

#### Supplementary Note 24: Communities and task events

**Design.** Communities were fitted to the first task window only (480 image presentations), and neuronal responses were measured in the remaining eight task windows (Fig. 6a). Each neuron’s activity was $z$-scored over the evaluation period, and a group’s response to an event was the mean of its members, from 0 to 0.4 s after the event minus −0.5 to −0.1 s before. Events were image changes on hit trials, lick-bout onsets (first lick after at least 1 s without licking, outside the 2 s after reward) and earned reward. Running onsets were too rare in this task to test (40 in total; no session with 10). Groups with fewer than three neurons were excluded.

**Concentration and reproducibility.** The spread of responses across communities exceeded that of random groups matched in size, probe and depth for image changes, licks and reward ($z = 9.1$, 8.1 and 8.2; all 52 mice; Holm-adjusted $P < 0.001$; Fig. 6c), with random groups matched in brain area instead ($z = 8.9$, 8.5 and 8.4), in the held-out mice ($z = 7.95$, 5.52 and 5.43; 24, 25 and 24 of the 25 mice had enough events and all were positive; $P < 0.001$) and with the learned detector (discovery 9.2, 7.8 and 8.1; held-out 8.1, 5.6 and 5.4). Response clusters with the same number of groups were also concentrated ($z = 9.4$, 7.2 and 6.6 against the same probe- and depth-matched random groups; 8.5, 7.3 and 6.8 against area-matched random groups). Community event profiles were nearly identical in odd and even occurrences ($r = 0.99$) and more reproducible than those of random groups (discovery $z = 0.30$–$0.47$, positive in 44–50 of 52 mice, $P < 0.001$; held-out $z = 0.36$–$0.47$, 21–22 of 24–25 mice, $P \leq 0.003$; Fig. 6f).

**Communities versus response clusters (post hoc).** After the primary analysis, we noted that communities concentrated lick and reward responses more than response clusters did in the discovery mice. With area-matched random groups, the paired difference in $z$ was +1.18 for licks (34 of 52 mice, $P = 0.004$), +1.62 for reward (39 of 52 mice, $P < 0.001$) and +0.41 for image changes ($P = 0.29$). Because the held-out recordings lacked area labels, the discovery mice were reanalysed with the probe- and depth-matched random groups used for the held-out test, which are also those of Fig. 6c: licks +0.90 (33 of 52 mice, $P = 0.016$), reward +1.57 (41 of 52 mice, $P < 0.001$) and image changes −0.24 ($P = 0.45$). A confirmation test specified before analysing the held-out mice, with this matching, did not replicate the lick and reward differences (licks +0.34, 15 of 25 mice, $P = 0.58$; reward +0.10, 14 of 24 mice, $P = 0.87$; Holm-adjusted $P = 1.0$; learned detector $P = 0.62$ and 0.99), and we do not claim them. Communities and response clusters therefore concentrated event responses to a similar degree.

**Core and flexible neurons.** Beyond firing rate, depth and brain structure, neuronal stability (Fig. 5) was associated with the response to image changes (+0.157; 48 of 52 mice; Holm-adjusted $P < 0.001$), slightly with the response to licks (+0.039; 34 of 52 mice; Holm-adjusted $P = 0.035$) and not with the response to reward (+0.015; Holm-adjusted $P = 0.39$; Fig. 6g).

**Decoding hits and misses.** Hits and misses on go trials were decoded from activity 0–200 ms after the image change, after removing hits with a lick within 250 ms, with L2-regularized logistic regression, five-fold cross-validation blocked in time and the same number of features for every grouping (sessions with at least 10 hits and 10 misses). Communities (area under the curve 0.709) did not decode better than response clusters (0.694; +0.015; 32 of 52 mice; $P = 0.28$), so the prespecified test was not met. They decoded better than random groups (0.647; $P < 0.001$), as well as CEBRA groups of the same number (0.703; +0.006; 29 of 52 mice; $P = 0.46$) and less well than the same number of principal components of single neurons (0.742; −0.034; 14 of 52 mice; $P = 0.002$; Fig. 6h). Within-community coordination added nothing (−0.005; $P = 0.18$). In held-out mice (24 of 25 with enough hits and misses) the pattern was the same (communities 0.707; random groups 0.629, $P < 0.001$; response clusters 0.676, $P = 0.17$; CEBRA 0.697, $P = 0.55$; principal components 0.759, $P = 0.046$), and the learned detector matched multiplex Leiden in both the discovery and the held-out mice (discovery 0.705, held-out 0.704). Concentration did not differ between communities and CEBRA groups ($P \geq 0.23$). Communities defined from coupling alone therefore partitioned the encoding of task events reproducibly and carried the behavioural outcome, as did other groupings built from coupling, but they were not better decoders than the neurons they contain.

#### Supplementary Note 25: What kind of network is a neural population?

We compared the coupling networks with the classic network types: random, modular [11], small-world [12, 13], hub-dominated [14] and spatially embedded (measures as in ref. [15]). For every window of the 11 datasets with saved coupling, we used the first layer graph (density 0.10, the graph partitioned by Leiden) and two null graphs: an Erdős–Rényi graph with the same nodes and links, and a degree-preserving rewired graph (10 swaps per link). Community structure was the modularity of single-layer Leiden on the real graph divided by that on the rewired graph; small-worldness was $\sigma = (C/C_{\mathrm{ER}})/(L/L_{\mathrm{ER}})$, with clustering $C$ and characteristic path length $L$ in the largest component; hub structure was the coefficient of variation of degree relative to the random expectation and the rich-club coefficient of the top 10% of degrees normalized by the rewired graph; spatial embedding was the link probability of within-probe pairs closer than the median depth separation relative to farther pairs. Values are subject medians.

All 11 datasets were modular: modularity was 1.1–2.9 times that of rewired graphs (Allen 2.87; IBL 1.39; human recordings 1.10–1.24) and above 1 in 91–100% of windows. The networks were small-world ($\sigma$ 1.6–2.8; Allen 2.51; above 1 in 89–100% of windows), with path lengths close to random (1.00–1.14 times) and 1.7–3.5 times more clustering, and spatially embedded, nearby pairs being 1.2–1.6 times more often linked (Allen 1.58; 85–100% of windows; not measurable in auditory cortex, which lacks depth). In mice and macaques, degree varied 1.3–3.1 times more than in random graphs (Allen 3.12; 94–100% of windows), and hubs were preferentially linked to each other (normalized rich club 1.2–1.7). In the human recordings, degree spread was close to random (0.91–1.05; 25–68% of windows) and the rich club about 1, but these recordings had few neurons (median 39–68, against 117–680 in the other datasets), which limits estimates of the degree tail and rich club. Neural populations were therefore modular and small-world networks in all 11 datasets, spatially embedded wherever this could be measured, and in mice and macaques also had interconnected hubs. These comparisons are descriptive.

Supplementary Table 7 gives, for the ten datasets in which these descriptive measures were computed (all of the above except the serotonin-stimulation recordings), the number of communities, modularity, system segregation, participation coefficient and fraction of links between communities. The table is descriptive; the corresponding tests are those of Supplementary Note 16.

#### Supplementary Note 26: Community function across membership change

Communities of each task window (multiplex Leiden, windows 1–9) were matched between windows by member overlap (Hungarian assignment on the Jaccard index). For each matched pair, the response profile of the community to image changes, licks and reward was computed in each window from that window’s own members, activity and events. Neurons that joined a community matched the response the continuing members (stayers) had shown in the earlier window more closely than neurons that left it (+0.188, 0.155–0.221; 47 of 52 mice; Holm-adjusted $P < 0.001$; held-out +0.180, 24 of 25 mice, Holm-adjusted $P < 0.001$). The difference was present at a lag of one window (+0.137; 52 of 52 mice) and at lags of four or more windows (+0.221; 45 of 52 mice), but its prespecified increase with lag was not significant (discovery $P = 0.13$; held-out $P = 0.068$). Before joining, joiners’ responses were less similar to the community’s later response than were those of the neurons that were still members and later left (size-matched; −0.339, −0.376 to −0.303; 0 of 52 mice; $\mathrm{P} < 0.001$; held-out −0.286, −0.348 to −0.230; 0 of 25 mice; $\mathrm{P} < 0.001$), so the similarity was acquired on joining. Because membership is defined by shared fluctuations, which include event responses, some similarity between a neuron and its current community is expected by construction; the comparison is therefore with the community’s response in the earlier window, measured from other neurons and other data. Neurons that switched community changed their own response profile ($1 - r$ between windows) more than neurons that stayed, beyond firing rate, rate change, reliability, location and time gap (+0.035, 0.032–0.038; 52 of 52 mice; held-out +0.031, 25 of 25; Holm-adjusted $P < 0.001$), and their preference shifted towards the new community (+0.309; 52 of 52 mice; held-out +0.306, 25 of 25). To test whether this shift was specific to the new community, the change in each switcher’s similarity to the earlier response of the stayers of its new community (B) was compared with that for a control community (C) whose earlier response had initially been equally similar to the neuron (difference $\leq 0.1$). Switchers moved towards B (+0.133; held-out +0.136) but not towards C (+0.001, $P = 0.80$; held-out +0.005, $P = 0.48$), and away from their old community (−0.120; 0 of 52 mice; held-out −0.117, 0 of 25), so that B − C was +0.132 (0.120–0.143; 52 of 52 mice; Holm-adjusted $P < 0.001$; held-out +0.131, 0.112–0.150, 25 of 25, Holm-adjusted $P < 0.001$; Fig. 7e). Within the same neuron and at the same lag, response change was larger when the neuron switched than when it stayed (+0.040, 0.034–0.047; 52 of 52 mice; Holm-adjusted $P < 0.001$; held-out +0.044, 25 of 25, Holm-adjusted $P < 0.001$). The shift was present at a lag of one window (+0.110; 52 of 52 mice) and at lags of four or more windows (+0.145; 51 of 52 mice), with communities and responses computed from separate halves of the presentations (+0.079; 52 of 52 mice; held-out +0.079, 25 of 25) and with PCA and k-means groups of matched number (+0.142; held-out +0.132). It remained with the neuron’s rate change and mean rate as covariates (+0.101, 0.091–0.110; 51 of 52 mice; held-out +0.090, 25 of 25) and in neurons whose rate changed by less than 20% (+0.113, 0.103–0.123; 51 of 52 mice; held-out +0.110, 25 of 25; all Holm-adjusted $P < 0.001$), so changes in firing rate accounted for only part of the shift. Matched community profiles were more similar across windows than those of turnover-matched random groups (stayers plus stratum-matched random replacements for the joiners), but only slightly (+0.005, 0.003–0.008; 37 of 52 mice; Holm-adjusted $P < 0.001$; held-out +0.007, 17 of 25, Holm-adjusted $P = 0.016$), and the earlier members followed as a fixed set remained more similar than the current community (−0.059; 0 of 52 mice; held-out −0.058, 0 of 25). The response of a community is therefore carried mainly by its stable core, and neurons that join take on the response of the community they join (Fig. 7).

#### Supplementary Note 27: Encoding model of licking and reward

In the task, every reward followed a lick, so raw reward responses partly reflect licking. A ridge-regularized linear encoding model was fitted to each neuron’s $z$-scored spike counts in 100-ms bins over the evaluation windows (task windows 2–9), with kernels for image presentations, image changes (all and hits), licking (lick-bout onset and lick rate) and reward, and running speed, pupil size and window as nuisance terms. Licking kernels were concentrated in communities ($z = 9.34$, 8.53–10.16; 52 of 52 mice; held-out 8.12, 25 of 25), as were reward kernels beyond licking ($z = 3.69$, 3.19–4.21; 52 of 52 mice; held-out 1.97, 22 of 24; Holm-adjusted $P < 0.001$ in both the discovery and the held-out mice) and image-change kernels ($z = 6.07$; held-out 5.65). Odd–even community profiles of the two kernels were separated (within- minus cross-signal Fisher $z$, $D = 0.96$, 0.76–1.18; 47 of 52 mice; held-out 1.02, 24 of 25; both $P < 0.001$), more than raw lick and reward responses ($D = 0.26$; difference +0.71, 43 of 52 mice; held-out +0.49, 18 of 25), so licking and reward beyond licking are carried by partly different communities. Licking explained more unique variance than reward ($\Delta R^2$ 0.0054 versus 0.0023; 48 of 52 mice), and 43% of neurons had both kernels significant, 20% licking only and 13% reward only. Because no reward was delivered without a lick in these sessions, a reward signal independent of licking cannot be isolated (Fig. 6d,e).

#### Supplementary Note 28: Coupling within and between structures

In each task window of the discovery dataset, mean coupling $z$ was computed over all neuron pairs within the same structure and between structures (visual cortex, hippocampus, thalamus and midbrain) and related to running within sessions, adjusting for reward rate, time and firing rate (96 sessions, 50 mice). Running weakened coupling within structures (−0.0103 per standard deviation of running, −0.0145 to −0.0066; 39 of 50 mice) and strengthened it between structures (+0.0082, 0.0055–0.0111; 38 of 50 mice; Holm-adjusted $P < 0.001$ for both; difference +0.0185, 41 of 50 mice). Among pairs of structures, coupling decreased within hippocampus (−0.0195; 43 of 50 mice) and within visual cortex (−0.0096; 34 of 50) and increased between hippocampus and visual cortex (+0.0138; 42 of 50), hippocampus and thalamus (+0.0040; 33 of 47) and visual cortex and midbrain (+0.0068; 34 of 46; Holm-adjusted $P \leq 0.022$ over 10 cells; Fig. 4i,j). The fraction of the strongest links that connected different structures rose with running in 46 of 50 mice. In plain spike-count correlations, which include the shared rate fluctuations removed from coupling, running weakened all pairs, within structures about 4.5 times more than between them (−0.0012 versus −0.0003; difference 45 of 50 mice), so the increase between structures is specific to coupling beyond shared rate. Partner loss with running was compared across all four structures within mice (Fig. 4k). In the discovery dataset, all four structures lost partners (visual cortex −0.0049, hippocampus −0.0086, thalamus −0.0079, midbrain −0.0072), and visual cortex lost fewer than thalamus (difference +0.0030; 29 of 47 mice; Holm-adjusted $P = 0.011$ over six pairs); other pairs did not differ after correction. In Visual Coding, hippocampus lost more partners than visual cortex (+0.0044; 19 of 25 mice; Holm-adjusted $P = 0.012$) and than thalamus (−0.0036; 19 of 25 mice; Holm-adjusted $P = 0.029$). Visual cortex therefore lost the fewest partners in the task (significantly fewer than thalamus), and hippocampus the most in passive viewing, rather than hippocampus alone standing out.

#### Supplementary Note 29: Probe motion

Visual Coding recordings do not provide a direct drift estimate, so probe motion was measured with an amplitude-change proxy: the median over units of the absolute change in each unit's mean log spike amplitude between two sets of spikes. In IBL recordings, which include the direct drift estimate of spike sorting, the proxy tracked direct drift between pairs of task windows (within-session Spearman $\rho = 0.72$; 117 of 118 mice; partial $\rho = 0.48$ given the distance between windows, 113 of 118). In Visual Coding, amplitude changed slightly more between running and still flashes than between shuffled sets (excess 0.023 log units, about 2%; 27 of 27 mice). Adding the proxy as a covariate to the community model moved the running coefficient from −0.0087 to −0.0082 per cm $s^{-1}$ (6%; still negative in 27 of 31 mice; $P < 0.001$), and restricting communities to the half of units with the most stable amplitudes gave −0.0080. In mice with below-median running-related amplitude change, configurations still returned after running (return index +0.125; 9 of 9 mice; Holm-adjusted $P = 0.008$) and running configurations were still reproducible (+0.056; 7 of 7 mice; Holm-adjusted $P = 0.016$). Relative to their mean agreement, communities changed more with running than response-profile clusters with the same number of groups (−5.1% versus −2.6% per cm $s^{-1}$; $P = 0.056$ in Visual Coding; in the discovery dataset −2.1% versus −0.9%, $P < 0.001$). Probe motion, which would affect both, therefore does not explain the running-related reorganization of communities (Extended Data Fig. 4).

#### Supplementary Note 30: Cell identity and network roles

**Optotagged interneurons at matched depth.** The cohesion of optotagged SST neurons (Supplementary Note 11) was measured against untagged neurons in strata of about 1 mm (probe and depth tertile). To test whether it holds at fine depth, we compared, in the discovery dataset, pairs of two tagged neurons with pairs of a tagged neuron and an untagged neighbour recorded on the same probe, in the same structure and at most

100 $\mu$m apart in depth, matched in 20-$\mu$m bins of depth difference. Co-membership was the fraction of the nine task windows in which the two neurons shared a multiplex Leiden community. Six tests were Holm-adjusted together: SST and VIP pairs, two contrasts of narrow-spiking units and two network roles (below). Two tagged SST neurons shared a community more often than a tagged neuron and an untagged neighbour (+0.046, 95% CI 0.021–0.072; 16 of 21 mice; 39 sessions, 2,672 tagged pairs; Holm-adjusted $P = 0.006$; Extended Data Fig. 3). The difference held for depth differences up to 40 $\mu$m (+0.046; $P = 0.010$), with untagged partners also matched in firing-rate tertile (+0.038; $P = 0.011$), with the learned detector (+0.050; $P = 0.004$), over all 18 task and replay windows (+0.061; $P < 0.001$) and, post hoc, after excluding pairs less than 20 $\mu$m apart (+0.050; $P = 0.003$). Within visual cortex alone it was smaller and not significant (+0.028, −0.008 to 0.064; 13 of 21 mice; $P = 0.15$), as was the stratified cohesion of Supplementary Note 11 in visual cortex ($z = 0.68$; 15 of 22 mice; $P = 0.053$). VIP neurons could not be tested: only 4 of the 8 VIP mice had depth-matched pairs of tagged neurons (8 pairs in total; +0.020; Holm-adjusted $P = 1.0$), so the absence of an effect is uninformative.

**Fast- and regular-spiking units.** In the 52 discovery mice (99 sessions), units with a trough-to-peak waveform duration below 0.4 ms were classed as narrow-spiking (putatively fast-spiking; 32% of 63,134 units) and the others as regular-spiking. Pairs of two narrow-spiking units shared a community more often than depth-matched pairs of a narrow- and a regular-spiking unit (+0.048, 0.034–0.062; 44 of 52 mice) and than depth-matched pairs of two regular-spiking units (+0.062, 0.045–0.080; 43 of 52 mice; Holm-adjusted $P < 0.001$ for both). Beyond firing rate, narrow-spiking units had a higher within-community degree $z$ (difference in rate-adjusted within-session percentile +0.147, 0.136–0.157; 52 of 52 mice) and a lower participation coefficient (−0.106, −0.118 to −0.094; 50 of 52 mice; Holm-adjusted $P < 0.001$ for both), so that, like SST and inhibitory neurons (Supplementary Note 13), they were provincial hubs. The results were similar with partners matched in firing-rate tertile (+0.044 and +0.053), for depth differences up to 40 $\mu$m (+0.059 and +0.060), with the learned detector (+0.048 and +0.061) and for roles compared within strata of structure and firing rate (+0.136 and −0.080; all $P < 0.001$). A narrow waveform identifies fast-spiking interneurons mainly in cortex: narrow units made up 16% of units in visual cortex, 22% in hippocampus, 37% in thalamus and 85% in midbrain, where narrow waveforms are not specific to interneurons. Restricted to visual cortex, where the classification is most specific, all four effects remained, and the co-membership contrasts were larger (narrow–narrow minus narrow–regular +0.088, 47 of 52 mice; minus regular–regular +0.119, 48 of 52 mice; within-community degree $z$ +0.155, 52 of 52 mice; participation −0.086, 50 of 52 mice; each $P < 0.001$; Extended Data Fig. 3). These waveform analyses were added after the main analyses and are exploratory. Narrow-spiking units also fired about twice as fast as regular-spiking units, which the rate adjustment and the rate-matched partners address only in part.

**Transcriptomic subclasses.** In the two-photon recordings with transcriptomic labels [3] (17 sessions, 4 mice; tests across sessions, with consistency across animals given as the number of mice), the co-membership of pairs of the same interneuron subclass (mean over windows, multiplex Leiden) was compared with its expectation when subclass labels were permuted within depth tertile and field quadrant (1,000 permutations; sessions with at least three neurons of the subclass; Holm over five subclasses). Pvalb neurons shared communities with each other more than expected from depth and position (+0.068, 0.044–0.093; 13 of 15 sessions; 4 of 4 mice; Holm-adjusted $P = 0.002$). Estimates were also positive for Sst (+0.088), Vip (+0.065), Lamp5 (+0.027) and Sncg (+0.214; 10 sessions), but none was significant after correction (Holm-adjusted $P$ 0.076–0.10). For network roles, the activity-adjusted within-session percentiles of within-community degree $z$ and participation coefficient of each subclass were compared with those of excitatory neurons of the same session (Holm over ten tests). Pvalb, Sst, Lamp5 and Sncg neurons had a higher within-community degree $z$ than excitatory neurons (Pvalb +0.123, 14 of 15 sessions; Sst +0.144, 14 of 15; Lamp5 +0.079, 15 of 16; Sncg +0.188, 9 of 10; 4 of 4 mice each; Holm-adjusted $P \leq 0.025$), and Pvalb, Lamp5 and Sncg neurons a lower participation coefficient (−0.092, −0.124 and −0.328; Holm-adjusted $P \leq 0.025$; Sst −0.067, Holm-adjusted $P = 0.092$). These four subclasses were therefore local hubs, connected mainly within their own community. Vip neurons were not: their within-community degree $z$ did not differ from that of excitatory neurons (−0.014; 8 of 16 sessions; Holm-adjusted $P = 0.59$), although their participation coefficient was lower (−0.065; Holm-adjusted $P = 0.025$). With four mice the smallest attainable $P$ across animals is 0.125, so no claim is made at the level of mice. These analyses are exploratory (Extended Data Fig. 3).

**Cell type and wiring in the MICrONS mouse.** In the MICrONS mouse [16], we used the pairs of Fig. 1j (each neuron with a proofread axon paired with every other coregistered neuron of the same imaging field) and the cell types of the dataset’s automated classification at three levels: morphological type, subclass and excitatory or inhibitory class. Of 2.51 million pairs, 2.45 million had both neurons typed (30,185 connected; 1,397 presynaptic neurons). Co-membership was regressed, with presynaptic-neuron fixed effects, on whether the two neurons were of the same type, whether they were connected, distance in the field and between somata and differences in orientation and receptive-field position, as in Fig. 1j; intervals and $P$ values are from 2,000 bootstrap resamples of presynaptic neurons (Holm over the three levels). Pairs of the same morphological type shared communities slightly more often than pairs of different types (0.313 versus 0.296), but not beyond distance, tuning and connection (+0.0011, −0.0014 to 0.0037; Holm-adjusted $P = 0.76$). Nor did pairs of the same subclass (−0.0021, −0.0051 to 0.0008; Holm-adjusted $P = 0.47$) or of the same excitatory or inhibitory class (+0.0000, −0.0025 to 0.0026; Holm-adjusted $P = 0.98$). The same-type estimates were unchanged with the difference in soma depth added and within excitatory pairs alone (+0.0013; $P = 0.31$). The excess co-membership of connected pairs (+0.018 over all pairs; Fig. 1j) was carried by connections between excitatory neurons (+0.0171, 0.0122–0.0221; 24,020 connected pairs; 5.7% of the co-membership of unconnected pairs; bootstrap $P$ at its lower bound of 0.0005, Holm-adjusted $P = 0.002$ over four connection classes). Connections involving inhibitory neurons could not be resolved: only 74 presynaptic neurons were inhibitory, and the estimates were imprecise (excitatory to inhibitory +0.0038, −0.0109 to 0.0187, 1,456 connected pairs; inhibitory to excitatory +0.0165, −0.0064 to 0.0399, 4,505; inhibitory to inhibitory +0.0208, −0.0311 to 0.0711, 204; Holm-adjusted $P \geq 0.47$). Inhibitory and excitatory presynaptic neurons did not differ (+0.0006; Holm-adjusted $P = 0.97$). Within this one animal, communities therefore followed synaptic wiring, mainly among excitatory neurons, but not cell type beyond distance and tuning. These analyses are exploratory (Extended Data Fig. 3).

#### Supplementary Note 31: Drift with all behavioural variables

Community agreement declined with time within a session (Fig. 2f), but behaviour also changed over a session, so part of this drift could reflect behaviour. We therefore extended the within-session model of community agreement, which included the log time gap and the task–replay transition, by adding the absolute differences between the two windows in running speed, engagement (reward rate) and pupil area. The model was fitted by least squares in each session (discovery dataset, 15,147 window pairs, 99 sessions, 52 mice), and coefficients were averaged within each mouse. Predictors were not standardized: log time was the natural logarithm of the time gap in minutes, so the log-time coefficients with and without behaviour are on the same scale and can be compared directly.

Adding also the agreement of the two windows’ firing-rate tertile partitions reduced the log-time coefficient further, to −0.027 (−0.034 to −0.020; 41 of 52 mice; $P < 0.001$), 58% below the model without behaviour (46–69%); rate-tertile agreement alone, without behaviour, gave a similar reduction (62%, 49–75%). This further reduction cannot be attributed to firing rate rather than to time, because rate-tertile agreement itself declines with time and was strongly correlated with log time gap across window pairs ($r = -0.86$; with the engagement difference, $r = -0.67$): the two terms share most of their variance, and the model cannot separate them. We therefore take the 28% reduction by behaviour as the estimate of how much drift behaviour explains, and the remaining reduction as an upper bound on what slow changes in firing rate could add.

The task–replay transition term (−0.021, −0.032 to −0.010; $P < 0.001$, without behaviour) was smaller and not significant with the three behavioural differences (−0.012, −0.030 to 0.004; $P = 0.16$). This reflects overlap between predictors rather than an effect of behaviour on the transition: engagement is zero during passive replay, so for task–replay pairs the engagement difference equals the task reward rate and partly duplicates the transition term. With rate-tertile agreement also in the model, the engagement coefficient fell to zero (−0.0002; $P = 0.93$) and the transition term returned to its original size (−0.022, −0.037 to −0.007; $P = 0.005$). This analysis was added after the main analyses. Further analyses of drift and behavioural state are shown in Supplementary Fig. 11a–f.

#### Supplementary Note 32: Stable core, recording quality, cell type and encoded signals

**Recording quality and probe drift.** A neuron could appear flexible because its spikes were poorly isolated or because the probe moved relative to it. In the discovery dataset (99 sessions, 52 mice), we related each neuron’s stability (mean excess partner retention over all pairs of task windows, multiplex Leiden; Fig. 5) to five unit quality metrics, the maximum drift reported for each unit in the data release and an amplitude-drift measure (the standard deviation over the nine task windows of the unit's mean log spike amplitude), with partial Spearman correlations beyond log firing rate, depth and brain structure (Holm over seven tests). Better-isolated units were slightly more stable (signal-to-noise ratio $r = +0.022$, 0.012–0.032, 37 of 52 mice positive; isolation distance +0.034, 0.024–0.044, 43 of 52 mice; both Holm-adjusted $P < 0.001$; spike amplitude +0.017, Holm-adjusted $P = 0.017$; presence ratio +0.014, Holm-adjusted $P = 0.010$), and units with more drift slightly less stable (maximum drift −0.016, −0.026 to −0.005, 34 of 52 mice negative, Holm-adjusted $P = 0.017$; amplitude drift −0.025, −0.035 to −0.015, 36 of 52 mice negative, Holm-adjusted $P < 0.001$); interspike-interval violations were unrelated (−0.004; Holm-adjusted $P = 0.46$). All seven correlations were below 0.035 in absolute value, so that each metric shared at most about 0.1% of its rank variance with stability.

The stable core did not depend on unit quality. Within each session, units were divided at the median of a composite rank of signal-to-noise ratio, isolation distance, presence ratio and interspike-interval violations, and the odd–even consistency of stability (partial Spearman $r$ between stability in odd and even windows beyond firing rate, area and depth; Supplementary Note 12) was computed in each half. It was 0.635 (0.616–0.654) in the best-quality half and 0.589 (0.573–0.605) in the worst-quality half (both positive in 52 of 52 mice; difference +0.046, 0.031–0.060; 43 of 52 mice; $P < 0.001$), against 0.615 for all units. Within neurons, partner retention was slightly lower for window pairs between which the unit's mean log amplitude changed more (two-way demeaned correlation $r = −0.015$, −0.017 to −0.013; negative in 50 of 52 mice; $P < 0.001$; slope −0.040 per log-amplitude unit). With a median absolute amplitude change of 0.05 log units between windows, this corresponds to a change in retention of about 0.002. Poorer isolation and probe motion therefore add a little noise to stability, but the stable core is present in the best-isolated units. These quality and drift analyses are secondary (Supplementary Fig. 13b,c; probe motion and the running effect, Supplementary Note 29).

**Transcriptomic cell type.** In the two-photon recordings with transcriptomic labels [3] (17 sessions, 4 mice; tests across sessions), stability was computed in the same way over all pairs of windows. It was consistent between odd and even windows beyond activity (partial Spearman $r = 0.669$, 0.623–0.716; 17 of 17 sessions; 4 of 4 mice). On the activity-adjusted within-session stability percentile, inhibitory neurons were more stable than excitatory neurons (+0.051, 0.028–0.073; 15 of 17 sessions; 4 of 4 mice; Holm-adjusted $P = 0.005$ over five tests), as were Lamp5 (+0.077, 0.030–0.134; 12 of 16 sessions; 4 of 4 mice; Holm-adjusted $P = 0.020$) and Pvalb neurons (+0.053, 0.021–0.089; 13 of 15 sessions; 4 of 4 mice; Holm-adjusted $P = 0.025$). Sst (+0.034, −0.026 to 0.093; 2 of 4 mice) and Vip neurons (+0.053, −0.011 to 0.119; 3 of 4 mice) did not differ significantly from excitatory neurons (Holm-adjusted $P = 0.30$ for both). Stability differed among the four subclasses (summed within-session Kruskal–Wallis statistic with within-session label permutation, $P < 0.001$). The inhibitory–excitatory difference held when stability was computed only from pairs of windows with the same stimulus (+0.038; 12 of 17 sessions; 3 of 4 mice; $P = 0.006$) and without activity adjustment (+0.015 in excess retention; 15 of 17 sessions; $P < 0.001$). Sncg neurons were too few to test (10 sessions with at least three neurons; 53 neurons in total). Inhibitory neurons, in particular Lamp5 and Pvalb neurons, therefore belong more often to the stable core than excitatory neurons of similar activity, consistent with their role as local hubs (Supplementary Note 30). These analyses are exploratory (Supplementary Fig. 13a).

**Sensory and behaviour-related signals.** We tested the prespecified hypothesis that stable neurons encode sensory cues and flexible neurons behaviour. Each neuron's activity in task windows 2–9 (100-ms bins) was fitted with a ridge encoding model with kernels for image flash, image change, hit, reward, licking (bout onset and lick rate), running speed, pupil and window, and the unique variance of a set was the cross-validated $R^2$ of the full model minus that of the model without the set (penalty fixed at the full-model value). The sensory set comprised flash, image change and hit kernels; the behaviour set licking, running speed and pupil; the preference was the within-session percentile of the sensory minus that of the behaviour unique variance. Partial Spearman correlations with stability beyond log firing rate, area and depth tertile were averaged within mouse and tested across mice (Holm over three tests). The hypothesis predicted a positive correlation for sensory variance (E1), a negative one for behaviour variance (E2) and a positive one for the preference (E3). E1 was positive (+0.089, 0.072–0.105; 49 of 52 mice), but E2 was also positive (+0.271, 0.233–0.308; 49 of 52 mice) and E3 negative (−0.182, −0.213 to −0.148; 46 of 52 mice; all Holm-adjusted $P < 0.001$), the opposite of the hypothesis. The 25 held-out mice showed the same pattern (E1 +0.088, 23 of 25; E2 +0.184, 22 of 25; E3 −0.100, 17 of 25

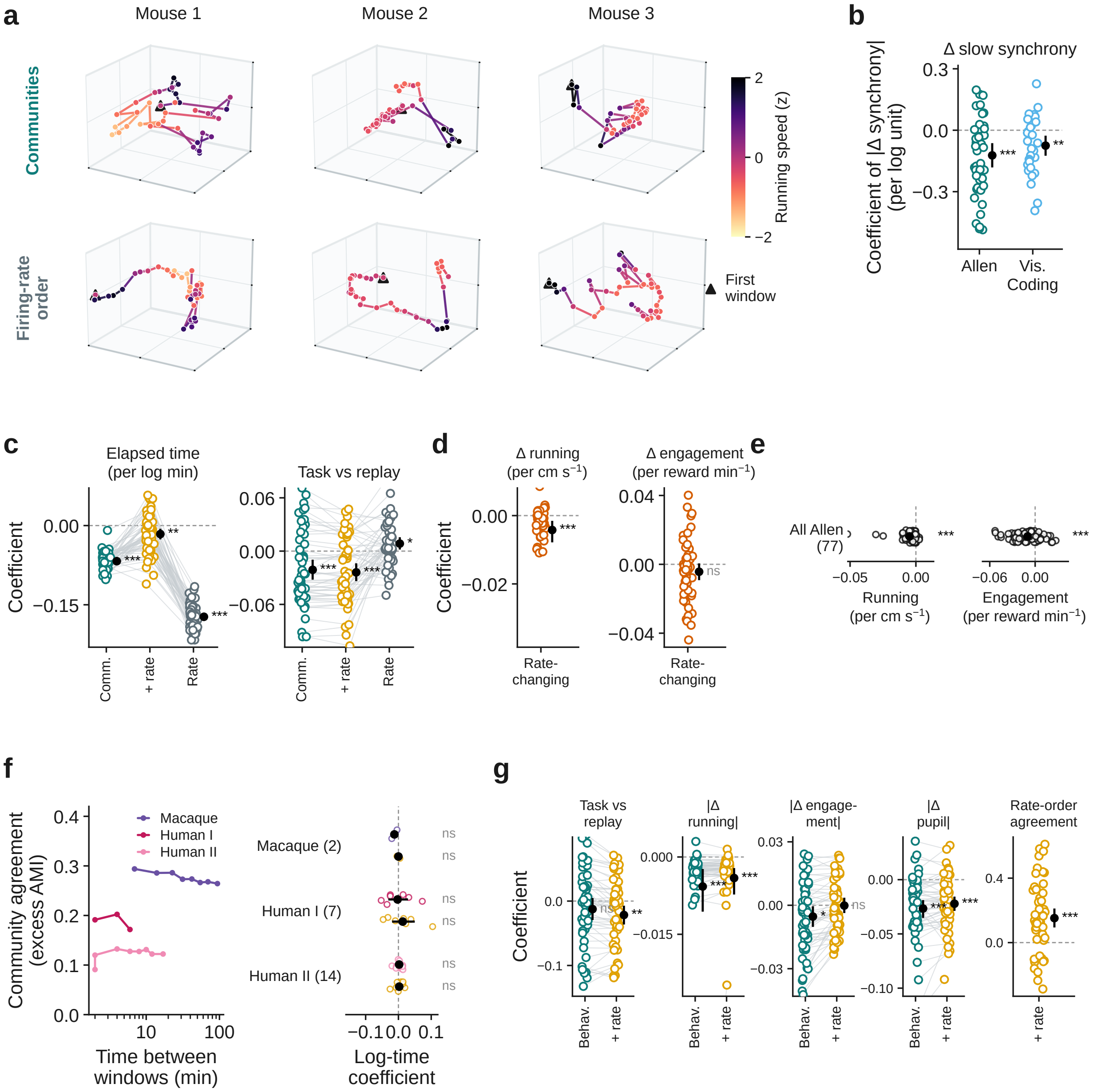


**Supplementary Figure 11 | Additional analyses of drift and behavioural state.** **a,** Communities (top) and firing-rate order (bottom) across 36 task sub-windows of about 90 s in three sessions, by multidimensional scaling of $1 - \mathrm{AMI}$; colour, running speed; triangles, first window. **b,** Coefficient of the difference in slow (1–4 Hz) population synchrony on community agreement, beyond time, running and rate order (Allen, 52 mice; Visual Coding, 31 mice). **c,** Within-session coefficients of elapsed time (task windows) and of the task–replay transition (all windows) for communities (teal), communities adjusted for rate-tertile agreement (gold) and rate-tertile partitions (grey). **d,** Running and engagement coefficients in the third of neurons whose firing rate changed most (Allen). **e,** Rate-adjusted running and engagement coefficients in all 77 Allen mice (discovery and held-out pooled). **f,** Agreement against temporal separation in macaque premotor cortex and two human medial temporal lobe datasets, and coefficients of log time before (species colour) and after (gold) adjustment for rate-tertile agreement; numbers, subjects. Small samples preclude conclusions about species. **g,** Coefficients of the model in which community agreement depends on log time, the task–replay transition and the differences in running speed, engagement (reward rate) and pupil area of the two windows (teal), with rate-tertile agreement added (gold). Engagement is zero during replay, so for task–replay pairs the engagement difference equals the task reward rate and partly overlaps with the transition term. Log-time coefficients are in Fig. 3f. **c–e,g,** Allen, 99 sessions from 52 mice. Points, mice or subjects; lines, paired observations; black points and error bars, means and 95% bootstrap CIs. Two-sided sign-flip tests (exact up to 16 subjects, otherwise 10,000 flips; uncorrected): *$P < 0.05$, **$P < 0.01$, ***$P < 0.001$; ns, not significant. Abbreviations: AMI, adjusted mutual information; CI, confidence interval; a.u., arbitrary units.

negative; all $P < 0.01$). Among single sets (exploratory), unique variance correlated with stability most for running (+0.237; 50 of 52 mice), licking (+0.168), image change and hit (+0.141) and reward (+0.138), less for flash (+0.050) and slightly negatively for pupil (−0.024). In neurons whose full-model $R^2$ exceeded the session median, E2 (+0.244) and E3 (−0.180) were unchanged and E1 became slightly negative (−0.041; 16 of 52 mice positive), and the core had a lower preference than the flexible third (−0.140; 44 of 52 mice). Stable neurons therefore follow behaviour, in particular running and licking, more closely from moment to moment, whereas the change in their mean firing rate with running is slightly smaller (running modulation −0.034; 45 of 52 mice negative). Because stability and encoding were measured in the same windows, and running and licking covary with task events, these associations are descriptive (Fig. 5j,k).

**Raw event responses.** Correlations of stability with raw event responses (mean $z$-scored response 0–0.4 s minus −0.5 to −0.1 s; Holm over seven tests) were positive for image change on hits (+0.156; 48 of 52 mice; Holm-adjusted $P < 0.001$) and negative for running modulation of firing rate (−0.034; Holm-adjusted $P < 0.001$), and not significant for flash (−0.006), image selectivity (−0.017), lick-bout onset (+0.041; Holm-adjusted $P = 0.053$), reward (+0.017) and the mean sensory minus mean behaviour-related correlation (+0.038; Holm-adjusted $P = 0.088$). Because the pre-event baseline of a flash contains the response to the preceding flash, we added, after computing, a within-cycle flash response (0–0.2 s minus 0.4–0.6 s after the flash), which was positively related to stability (+0.041; 39 of 52 mice; not adjusted). The change response held beyond the lick response (+0.164; 47 of 52 mice) and the lick response beyond the change response (+0.073; 37 of 52 mice) (Supplementary Fig. 13d,e).

#### Supplementary Note 33: Practical comparison of detection methods and further benchmark columns

**Which method when.** To guide the choice of method, we compared multiplex Leiden with Leiden on the mean coupling graph, Infomap, the learned detector (pretrained encoder initializing multiplex Leiden) and the encoder–Infomap hybrid of Supplementary Note 7 under four practical conditions (Supplementary Fig. 12). This comparison is exploratory; each method was compared with multiplex Leiden by two-sided sign-flip tests across mice, Holm-adjusted over the four comparisons within each condition.

*Window length.* In the 13 held-out Allen mice (25 sessions), windows were truncated to their first 120, 240 or 480 image presentations. Shorter windows could not be analysed: with 60 presentations, each of the three coupling layers would contain 20 presentations, too few for the circular-shift null of the coupling estimator to be defined. At 120 presentations, all methods except Infomap returned more than one group in every window, and reliability was similar to that of multiplex Leiden (0.135); Leiden was slightly more reliable (+0.008, 0.005–0.011; 12 of 13 mice; Holm-adjusted $P = 0.002$), and the learned detector (−0.004; Holm-adjusted $P = 0.061$) and the hybrid (+0.002; Holm-adjusted $P = 0.92$) did not differ. At 240 presentations no method differed from multiplex Leiden (Holm-adjusted $P \geq 0.11$). In full windows (480 presentations; multiplex Leiden 0.313), the learned detector (−0.008, −0.013 to −0.004; 2 of 13 mice higher; Holm-adjusted $P = 0.016$) and the hybrid (−0.021, −0.026 to −0.015; 1 of 13 mice higher; Holm-adjusted $P = 0.002$) were slightly less reliable. Infomap returned a single group in 81%, 74% and 54% of windows at 120, 240 and 480 presentations; in the remaining windows its reliability was higher (480 presentations +0.032, 12 mice; Holm-adjusted $P = 0.016$), but because it fails in most short windows it is not a practical choice for them.

*Number of neurons.* In random subsets of 30, 60, 120 or 240 neurons of the 98 Allen discovery sessions (52 mice; Supplementary Note 23), Leiden (+0.017) and Infomap (+0.028) were more reliable than multiplex Leiden with 30 neurons (both Holm-adjusted $P < 0.001$), whereas with 120 and 240 neurons Leiden (−0.012 and −0.011) and the hybrid (−0.021 and −0.020) were less reliable (each Holm-adjusted $P < 0.001$); the learned detector did not differ from multiplex Leiden at any size (−0.002 to +0.000; Holm-adjusted $P \geq 0.14$). The running coefficient was negative with every method at every size (multiplex Leiden −0.008 with 30 neurons to −0.017 with 240), and only one of 16 comparisons differed from multiplex Leiden (learned detector with 60 neurons, −0.002, a slightly stronger effect; Holm-adjusted $P = 0.005$; all other Holm-adjusted $P \geq 0.050$).

*Computation time.* The median time per window fit on one CPU core, including the encoder step for both learned methods, was 0.09 s for Infomap, 0.16 s for the hybrid, 0.55 s for Leiden, 1.7 s for the learned detector and 2.0 s for multiplex Leiden, so all methods are fast enough for routine use.

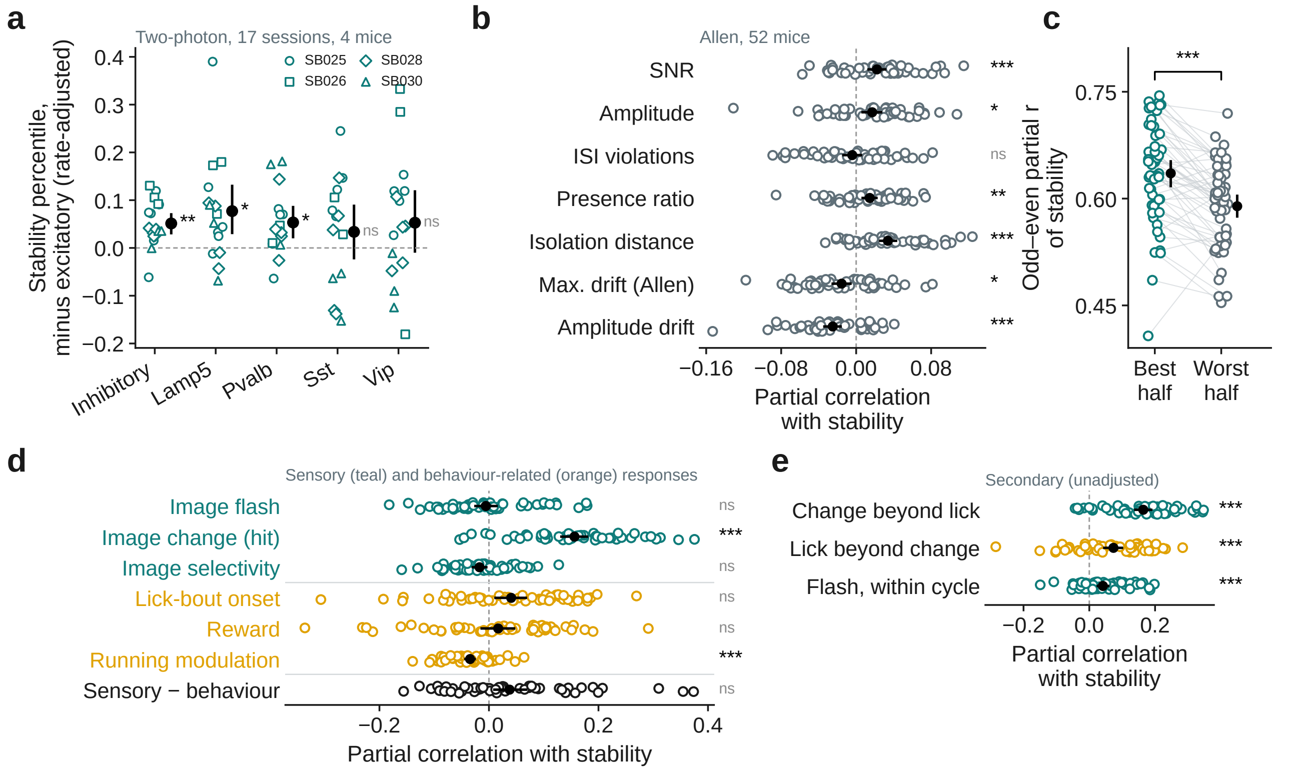


**Supplementary Figure 13 | Stable core: cell type, recording quality and raw responses.** **a,** Activity-adjusted stability percentile (stability ranked within session after regressing out log activity) of inhibitory neurons and of four transcriptomic interneuron subclasses, minus that of excitatory neurons, in two-photon recordings of mouse visual cortex [3] (17 sessions, 4 mice; points, sessions; symbols, mice). Sign-flip tests across sessions, Holm-adjusted over five tests. **b,** Partial Spearman correlation between stability and unit quality metrics, the maximum drift of each unit reported in the Allen data release and amplitude drift (standard deviation over the nine task windows of the unit's mean log spike amplitude), beyond log firing rate, depth and brain structure (discovery dataset, 99 sessions, 52 mice; points, mice). Holm-adjusted over seven tests. **c,** Odd–even consistency of stability (partial Spearman $r$, as in Supplementary Note 12) in the best- and worst-quality halves of units of each session, ranked by a composite of SNR, isolation distance, presence ratio and ISI violations (52 mice; lines, mice; not adjusted for multiple comparisons). **d,** Partial Spearman correlation between stability and raw event responses (mean $z$ 0–0.4 s minus −0.5 to −0.1 s) to image flash and image change on hits, image selectivity, lick-bout onset and reward responses, running modulation of firing rate, and the mean sensory minus the mean behaviour-related correlation, beyond log firing rate, depth and brain structure (52 mice; Holm-adjusted over seven tests). **e,** Secondary, not adjusted: image-change response beyond lick-bout response, lick-bout response beyond image-change response, and the within-cycle flash response (0–0.2 s minus 0.4–0.6 s; added after computing because the baseline in **d** contains the response to the preceding flash). Stability is the mean excess partner retention of a neuron over all pairs of windows (multiplex Leiden); it was measured over the same windows as the responses, so **d** and **e** are descriptive. Black points and error bars, means and 95% bootstrap CIs over sessions (**a**) or mice (**b–e**). Two-sided sign-flip tests (exact up to 16 units, otherwise 10,000 flips): $*P < 0.05$, $**P < 0.01$, $***P < 0.001$; ns, not significant. Abbreviations: CI, confidence interval; ISI, interspike interval; SNR, signal-to-noise ratio.

*Calcium imaging.* In one-photon calcium imaging of nucleus accumbens neurons (24 mice; Supplementary Note 23), with the same coupling layers for every method, stability between the two halves of a session was 0.147 for multiplex Leiden and did not differ for Leiden (0.160), Infomap (0.195; scored on the 64% of mouse-days on which it returned more than one group), the learned detector (0.145) or the hybrid (0.152; 92% of mouse-days) (Holm-adjusted $P \geq 0.26$).

In practice, multiplex Leiden and the learned detector behaved equivalently in every condition; Leiden on a single graph is a reasonable choice for small recordings; and Infomap, despite high reliability when it splits the network, often returns a single group in short windows and calcium recordings.

**Return and reproducibility for every method.** Two columns were added to the method comparison of Fig. 8h, using the Visual Coding sets of Supplementary Note 15. Because partitions of these sets had not been saved, every method was refitted on the same sets with the same seeds; multiplex Leiden reproduced the reported values exactly. The return index (agreement between the still periods before and after running minus their mean agreement with the running period) was positive for multiplex Leiden (+0.108, 0.090–0.126; 19 of 19 mice) and for all 12 other methods that could be scored (each $P \leq 0.006$). It was lower than with multiplex Leiden for the graph encoder trained per window (+0.051) and ICA assemblies (+0.041; both Holm-adjusted $P < 0.001$ over the 12 methods), and did not differ after correction for the other methods (Holm-adjusted $P \geq 0.061$), including the learned detector (+0.090) and PCA with $k$-means (+0.160). The reproducibility index of running configurations (agreement between running periods of the two halves of a session minus their agreement with still periods of the other half) was +0.061 for multiplex Leiden (0.033–0.091; 14 of 15 mice); it was lower only for the graph encoder trained per window (+0.008; Holm-adjusted $P = 0.032$), and did not differ for the other methods (Holm-adjusted $P \geq 0.14$). Infomap returned a single group in every set used for the return index and in all but one mouse for the reproducibility index, and is shown as missing. Return after running and reproducibility of running configurations were therefore captured by most grouping methods.

**Number of groups.** Methods differed in how many groups they found per window of the discovery dataset (median: four for multiplex Leiden, Leiden, Louvain, Infomap, the learned detector, CEBRA and the graph encoder; two for PCA with $k$-means, spectral clustering, NMF, UMAP and t-SNE; nine for Laplacian eigenmaps; 34 for ICA assemblies). Because a partition into two groups can appear more stable simply because it is coarse, we specified two controls before scoring, with stability (mean excess AMI between adjacent task windows) and the stable core (odd–even partial correlation, Supplementary Note 12) as measures (52 mice; Holm over 21 comparisons with multiplex Leiden per measure). First, the embeddings of the seven embedding methods were re-clustered with the number of groups set to that of multiplex Leiden in the same window. The stability of spectral clustering (0.397, against 0.349 for multiplex Leiden), NMF (0.380) and UMAP (0.353) then fell to or below that of multiplex Leiden (spectral clustering 0.359, Holm-adjusted $P = 0.20$; NMF 0.339 and UMAP 0.338, lower, Holm-adjusted $P \leq 0.018$), so their advantage in Fig. 8h reflects coarseness. PCA with $k$-means remained more stable with four groups (0.370; +0.021, 0.015–0.027; 42 of 52 mice; Holm-adjusted $P < 0.001$), and its stable core rose to slightly above that of multiplex Leiden (partial $r$ 0.640 versus 0.615; +0.025, 0.008–0.041; 38 of 52 mice; Holm-adjusted $P = 0.029$); the stable core of every other re-clustered method remained below that of multiplex Leiden (Holm-adjusted $P \leq 0.004$). Second, multiplex Leiden was coarsened to two groups per window by merging its communities along the leading eigenvector of the community-level coupling. This lowered both stability (0.332; −0.017, −0.028 to −0.007; Holm-adjusted $P = 0.014$) and the stable core (0.543; −0.073, −0.094 to −0.053; Holm-adjusted $P < 0.001$). Coarser partitions are therefore not more stable in themselves, and the finer communities of multiplex Leiden carry information that a two-way split loses. With the same number of groups, PCA with $k$-means captured neuronal stability as well as or slightly better than multiplex Leiden, consistent with both reflecting the same stable core (Supplementary Note 12). Group numbers, group sizes and these controls are given for every method in Supplementary Data 1.

#### Supplementary Note 34: Stability is a continuum, and core–periphery differences do not depend on the cut-off

To ask whether stable and flexible neurons form distinct populations, we examined the distribution of stability (mean excess partner retention over pairs of task windows) in each session (Supplementary Fig. 14a). The Hartigan dip test rejected unimodality in all 99 discovery sessions and all 34 held-out sessions, and Gaussian mixtures preferred two or three separated components in 50 of 52 discovery mice. In a post hoc check, many neurons had identical stability values: a median of 43% of the neurons of a session belonged to blocks of five or more neurons with the same partners in every window, that is, groups that moved between communities as a unit (largest block per session, median 88 neurons, near the 83rd stability percentile). When each block contributed a single value, unimodality was rejected in only 1 of 52 discovery mice and 1 of 25 held-out mice (Supplementary Fig. 14b). The peaks of the distribution therefore reflect co-moving blocks of neurons, and across blocks stability varies along a continuum without a natural cut-off.

We therefore tested whether the differences between core and periphery depend on where the cut-off is placed. Within each session, the ranks of each feature were residualized on log firing rate, depth tertile and area, and the most stable q of neurons was compared with the least stable q, for q = 20, 25, 33 and 50% (Holm correction over 16 tests in the discovery dataset and 8 in held-out mice). At every cut-off, core neurons had more unique behaviour-related variance (+0.177 to +0.108 in residual rank as q increased from 20 to 50%; 48–50 of 52 mice; held-out +0.115 to +0.072), more unique sensory variance (+0.045 to +0.027; held-out +0.041 to +0.021), stronger image-change responses (+0.149 to +0.050) and higher within-community hub scores (+0.336 to +0.213; all 52 mice) (each Holm-adjusted $P < 0.001$; Supplementary Fig. 14c–f), in the direction of the continuous correlations (behaviour-related +0.271, sensory +0.089). Differences became smaller as the groups became larger, as expected when a continuous property is divided at a less extreme point.

The share of stable neurons differed between animals and regions. With a single cut-off (the top third of all discovery neurons), the fraction of a mouse's neurons above it had a median of 0.34 (interquartile range 0.24–0.42; range 0–0.55; held-out 0.33), and was highest in the midbrain (0.48) and about 0.30 in visual cortex, thalamus and hippocampus. Session explained 13% of the variance in stability, mouse 8% and area 2%. Thirds are therefore a within-session summary, not a fixed proportion of neurons. Stability was measured over task windows, so its proportion was not compared between behavioural conditions.

#### Supplementary Note 35: Community switching is structured

We asked whether neurons switch communities at random or along preferred routes (three prespecified primary tests, Holm-adjusted; held-out confirmation with the same code). Communities of consecutive task windows were matched by membership and chained into tracks, and a neuron switched when its track changed between consecutive windows (27.6% of tracked transitions in the discovery dataset and 28.4% in held-out mice). First, neurons that left a community were back in it in the next window more often than other neurons of their new community that had come from elsewhere (difference in probability +0.224, 0.213–0.234; all 52 mice; held-out +0.247, all 25; Supplementary Fig. 15a), and the difference was larger when a return at any later window was counted (+0.283; held-out +0.318). Second, neurons leaving a community concentrated on particular destinations beyond destination size ($z = +11.7$, all 52 mice; held-out +10.9, all 25; Supplementary Fig. 15b), also when newly formed communities were excluded (+8.4; held-out +7.6). Third, a neuron that left the same community more than once tended to take the same route again, beyond the preference of the population (+0.188, all 52 mice; held-out +0.184, all 25; Supplementary Fig. 15c). All three tests had Holm-adjusted $P < 0.001$ in both cohorts and held within firing-rate tertiles (return +0.222 and +0.240; individual route +0.181 and +0.175). Stable neurons switched less: with stability and switching measured in separate windows, the most stable third switched in 11% of transitions and the least stable third in 50% (held-out 13% and 48%; Supplementary Fig. 15d), partly by construction, because both measures derive from community membership. Transition patterns did not detectably depend on changes in running or engagement (running $P = 0.55$, held-out 0.76; engagement $P = 0.89$ and 0.46), although with eight transitions per session this test had little power. Returns can include neurons at community borders that alternate between two communities, which these measures do not separate from structured revisits.

#### Supplementary Note 36: Task and replay windows with the identical image sequence

Each task window and the replay window with the same index contained the same 480 images and omissions in the same order. We compared the agreement of task window $k$ with replay window $k$ with its agreement with replay windows $k \pm 1$, which have the same mean time gap (86.5 min) (two prespecified primary tests, Holm-adjusted). Matched and neighbouring pairs agreed almost equally (excess AMI 0.151 and 0.150; difference

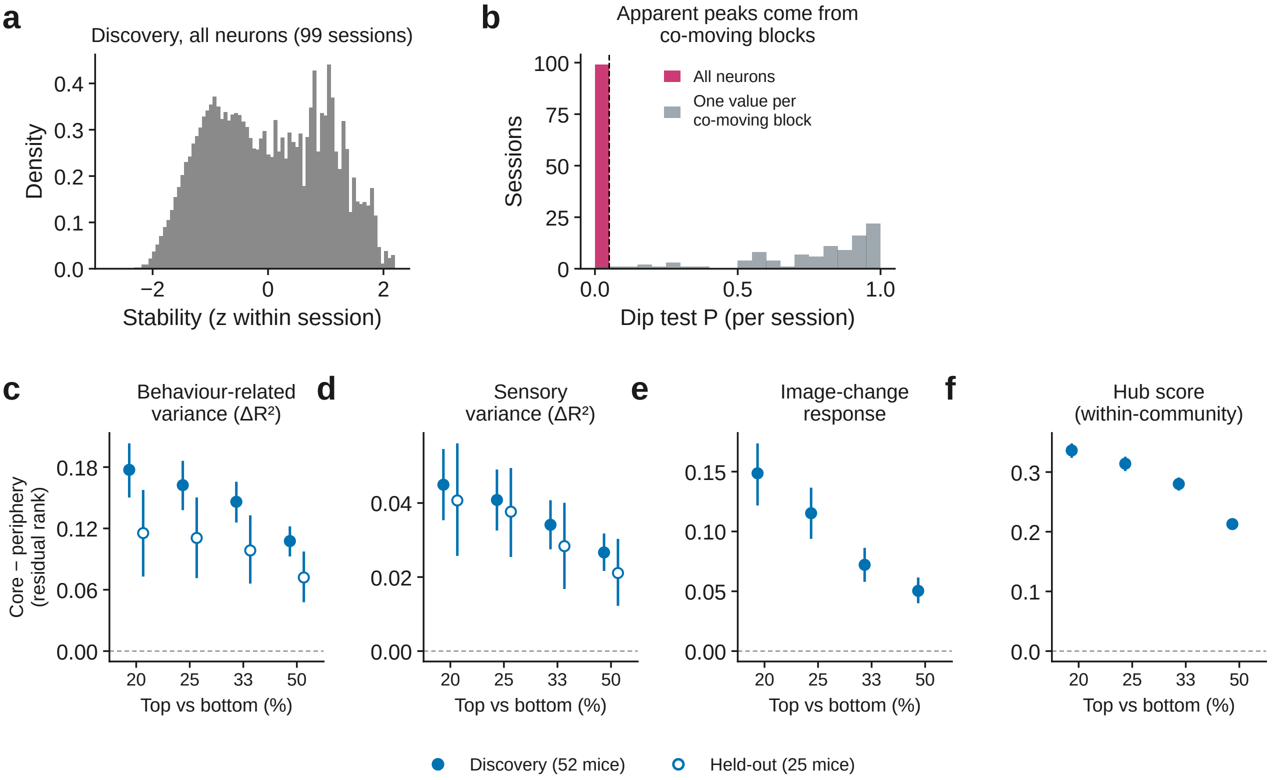


**Supplementary Figure 14 | Stability is a continuum, and core–periphery differences do not depend on the cut-off.** **a,** Distribution of neuronal stability (mean excess partner retention over pairs of task windows, $z$-scored within session) in all neurons of the discovery dataset (99 sessions, 52 mice). **b,** Hartigan dip test $P$ per session, for all neurons and with one value per block of neurons with identical stability (co-moving blocks; post hoc); dashed line, $P = 0.05$. **c–f,** Core minus periphery, in within-session residual ranks after regressing out log firing rate, depth tertile and area, when core and periphery are the top and bottom 20, 25, 33 or 50% of neurons by stability: unique behaviour-related (**c**) and sensory (**d**) variance from the joint encoding model, image-change response (**e**) and within-community hub score (**f**); **e** and **f**, discovery dataset only. Filled, discovery (52 mice); open, held-out (25 mice). Points and lines, means and 95% mouse-bootstrap CIs. Every cut-off: Holm-adjusted $P < 0.001$ (two-sided sign-flip tests across mice; 16 tests in discovery, 8 in held-out). Abbreviations: CI, confidence interval.

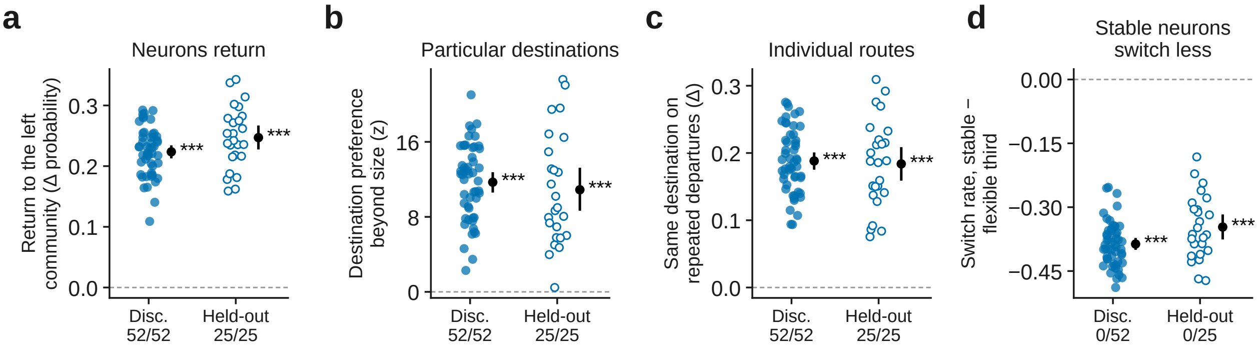


**Supplementary Figure 15 | Community switching is structured.** **a,** Return index: probability that a neuron that left a community is back in it in the next window, minus the same probability for other neurons of its new community that came from elsewhere. **b,** Concentration of the destinations of neurons leaving a community beyond destination size ($z$ against size-proportional multinomial draws). **c,** Same destination on repeated departures from the same community, beyond the population preference. **d,** Switch rate of the most stable minus the least stable third of neurons, with stability and switching measured in separate windows. Points, mice (filled, discovery, 52 mice; open, held-out, 25 mice); black, means and 95% mouse-bootstrap CIs; numbers below the axes, mice with a positive value. Two-sided sign-flip tests across mice; **a–c,** prespecified primary tests, Holm-adjusted over three; **d,** uncorrected: ***$P < 0.001$. Abbreviations: CI, confidence interval.

+0.0014, 0.0002–0.0026; 33 of 52 mice; Holm-adjusted $P = 0.023$), and the difference was not significant after adjustment for the agreement of firing-rate-tertile partitions (+0.0006; $P = 0.34$; Supplementary Fig. 16a,b), so the prespecified criterion was not met. In held-out mice the difference was +0.0041 (0.0015–0.0069; 19 of 25 mice; Holm-adjusted $P = 0.010$; rate-adjusted +0.0035, $P = 0.014$). An identical image sequence therefore makes task and replay communities at most slightly more alike (1–3% of the agreement), and differences between task windows are not mainly due to their different images. In a model with log time gap, rate agreement, the task–replay transition and the matched-sequence term, the change from task to replay with identical images was −0.023 (−0.033 to −0.013; 37 of 52 mice negative; Holm-adjusted $P < 0.001$; Supplementary Fig. 16c), consistent with the transition effect in Fig. 2f (−0.021). In held-out mice it had the same size but was not significant (−0.020, −0.041 to 0.001; 17 of 25 mice negative; Holm-adjusted $P = 0.081$). For comparison, task windows agreed with each other at 0.276.

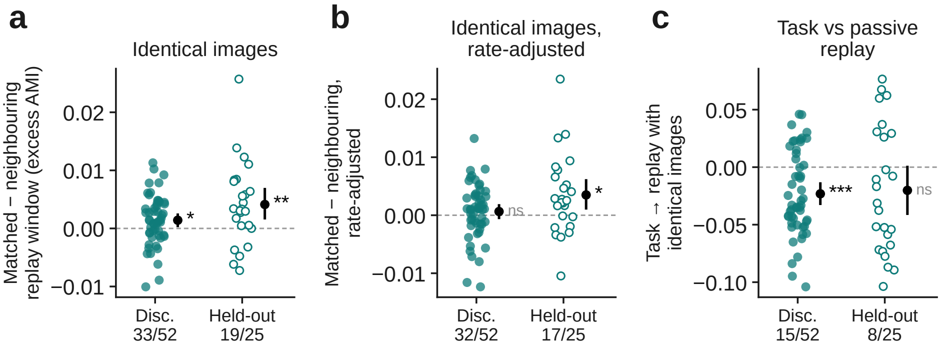


**Supplementary Figure 16 | Task and replay windows with the identical image sequence.** **a,** Agreement (excess AMI) of task window $k$ with replay window $k$, which contains the same images in the same order, minus its agreement with replay windows $k \pm 1$ (same mean time gap). **b,** The same after adjustment for the agreement of firing-rate-tertile partitions. **c,** Change in agreement from task to replay with identical images (transition plus matched-sequence coefficients of a model with log time gap and rate agreement). Points, mice (filled, discovery, 52 mice; open, held-out, 25 mice); black, means and 95% mouse-bootstrap CIs; numbers below the axes, mice with a positive value. Two-sided sign-flip tests across mice; **a,c,** prespecified primary tests, Holm-adjusted over two; **b,** uncorrected: $*P < 0.05$, $**P < 0.01$, $***P < 0.001$; ns, not significant. Abbreviations: AMI, adjusted mutual information; CI, confidence interval.

#### Supplementary Note 37: Communities at intermediate running speeds

Fig. 3 compares still (<2 cm $s^{-1}$) and running (>10 cm $s^{-1}$) presentations. To ask how communities look at intermediate speeds, we formed in each session three sets of equal size, matched in time and stimulus block: intermediate (2–10 cm $s^{-1}$), still and running, and fitted communities in each (prespecified; Visual Coding natural scenes as the primary cohort, 23 mice with at least 240 presentations per set; the discovery dataset as replication, 16 mice). Intermediate communities agreed much more with still than with running communities (Visual Coding 0.201 versus 0.115; discovery dataset 0.211 versus 0.150), and with both more than still and running communities agreed with each other (0.098 and 0.103; Supplementary Fig. 17a,b). The primary test, the smaller of the two agreements minus the still–running agreement, was positive in both cohorts (Visual Coding +0.017, 0.007–0.028; 16 of 23 mice; $P = 0.004$; discovery dataset +0.039, 0.027–0.052; 15 of 16 mice; $P < 0.001$). In Visual Coding this excess was not robust to firing-rate control (rate-stable third +0.003, $P = 0.64$; spike thinning +0.006, $P = 0.19$), whereas in the discovery dataset it was (+0.026, $P = 0.011$; +0.046, $P < 0.001$). Dividing intermediate speeds into 2–5 and 5–10 cm $s^{-1}$ showed a graded change: communities were close to still communities at 2–5 cm $s^{-1}$ and equally close to still and running communities at 5–10 cm $s^{-1}$ (difference in the preference for still communities, Visual Coding +0.114, 0.082–0.152, 13 of 13 mice, $P < 0.001$; discovery dataset +0.139, 0.107–0.171, 9 of 9 mice, $P = 0.004$; Supplementary Fig. 17c), also in rate-stable neurons (+0.115 and +0.101) and after spike thinning (+0.092 and +0.112). Intermediate communities were more reorganized than expected if reorganization were proportional to speed (observed minus expected position −0.365 and −0.267; both $P < 0.001$). Community reorganization is therefore graded with running speed and begins at low speeds, rather than switching at running onset.

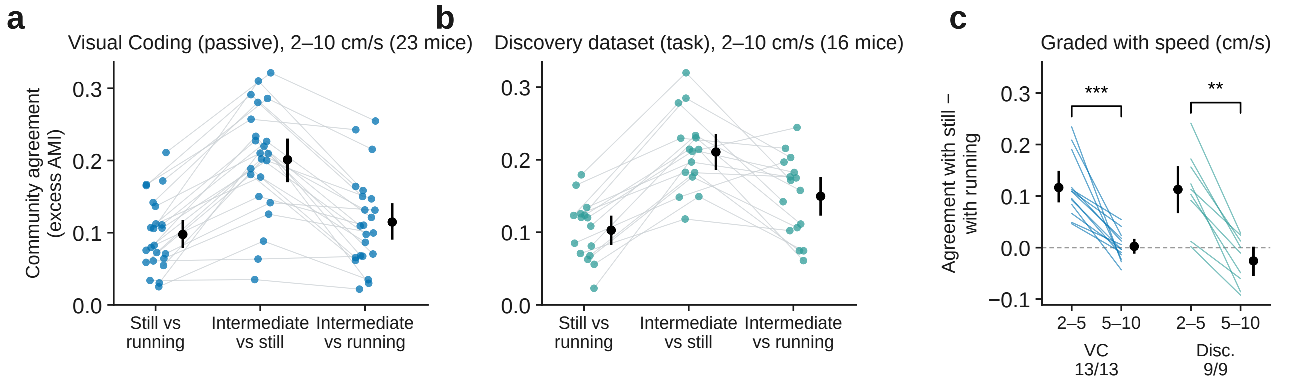


**Supplementary Figure 17 | Communities at intermediate running speeds.** **a,b,** Agreement (excess AMI) between communities of still ($<2$ cm $s^{-1}$), intermediate (2–10 cm $s^{-1}$) and running ($>10$ cm $s^{-1}$) presentation sets, matched in time, stimulus block and size, in Visual Coding (passive viewing of natural scenes; **a**, 23 mice) and in the discovery dataset (task; **b**, 16 mice); grey lines, mice. **c,** Agreement with still minus agreement with running communities at 2–5 and 5–10 cm $s^{-1}$ (Visual Coding, 13 mice; discovery dataset, 9 mice with enough presentations in both ranges); lines, mice; numbers below the axis, mice with a larger value at 2–5 cm $s^{-1}$. Black points and lines, means and 95% mouse-bootstrap CIs. Two-sided sign-flip tests across mice: $**P < 0.01$, $***P < 0.001$. Abbreviations: AMI, adjusted mutual information; CI, confidence interval.

### Supplementary Note 38: Detailed methods

#### Allen Visual Behavior Neuropixels

We used the Allen Brain Observatory Visual Behavior Neuropixels release [17], accessed through the public release (Supplementary Table 4). Sessions were included if they contained a single natural-image presentation table in which the active task sequence and the passive replay sequence had identical images and omissions. We excluded the first 120 s of the task, omitted flashes, flashes overlapping intervals marked invalid on any probe, and flashes whose following presentation began less than 700 ms later. Ninety-nine sessions from 52 mice met these criteria. The comparison of window pairs matched for elapsed time (Fig. 2e) requires the last task window to be closer in time to the first replay window than to the first task window; in one session replay began 91 min after the last task window, 41 min later than the interval between its first and last task windows, so this comparison used 98 sessions. Other analyses of the discovery dataset used all 99 sessions unless a further criterion is stated with the analysis.

Units were included if they had good sorting quality, a valid peak channel, presence ratio of at least 0.9, amplitude cutoff of at most 0.1 and inter-spike-interval violations of at most 0.5, and a mean firing rate of at least 0.2 Hz in the first analysis window. Pairs on the same probe separated by less than 80 $\mu$m were excluded from all graphs.

#### Pairwise coupling

Spikes were counted in 100-ms bins, seven bins per flash. Within each window, we subtracted from each neuron’s counts its mean count for each image and within-flash bin. Each neuron’s residual series was then regressed on the summed residual counts of all other included neurons, and coupling was the Pearson correlation of the resulting residuals. The correlation was standardized by the mean and standard deviation of 20 surrogate correlations obtained after circularly shifting each neuron’s series by a random whole number of flashes, with a minimum shift of 14 flashes.

#### Community detection and comparison

Each window was divided into three consecutive sub-windows (layers). In each layer, a graph retained the strongest positive standardized couplings among eligible pairs, up to 5%, 10% (primary) or 20% of eligible

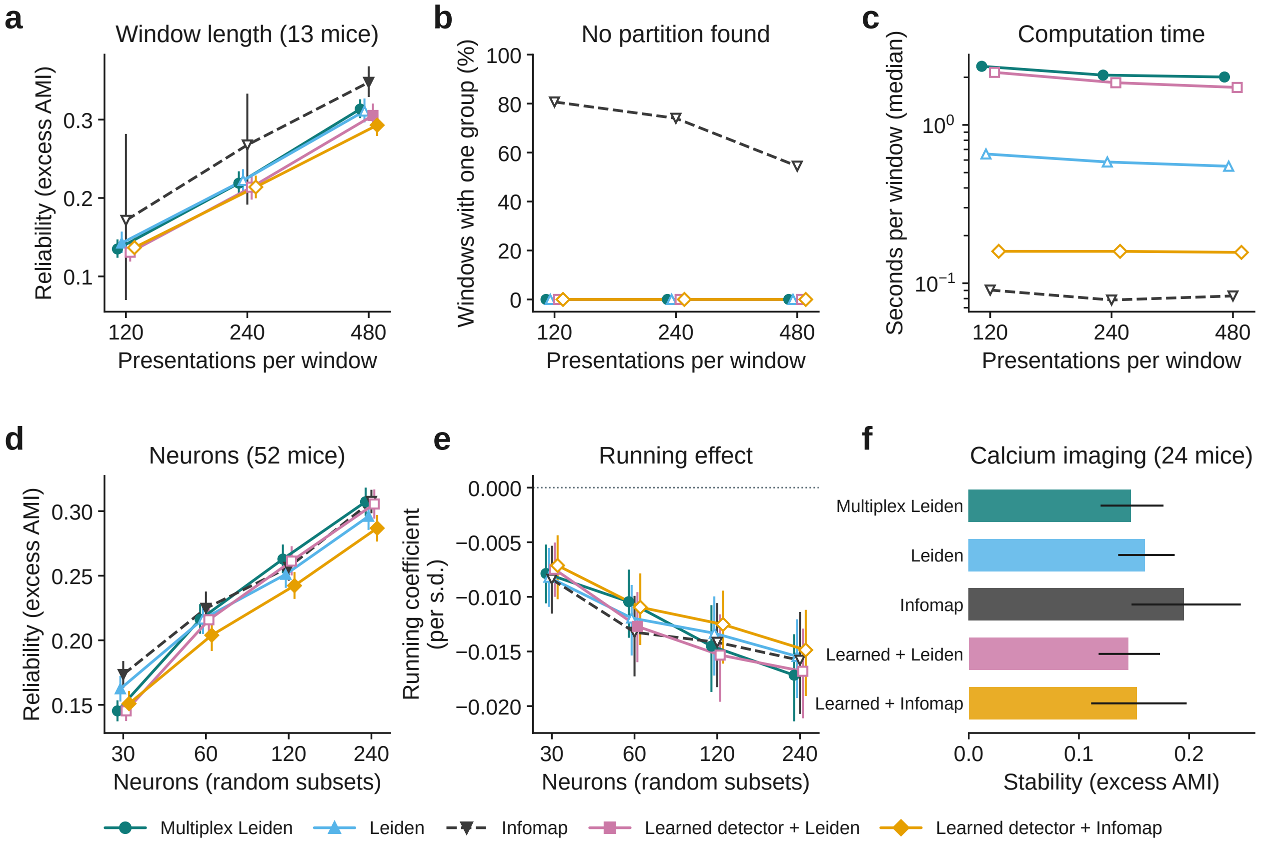


**Supplementary Figure 12 | Which method when: window length, number of neurons, computation time and transfer to calcium imaging.** Multiplex Leiden, Leiden on the mean coupling graph, Infomap, the learned detector (pretrained encoder initializing multiplex Leiden; learned detector + Leiden) and the encoder–Infomap hybrid (Infomap with edges weighted by the similarity of frozen encoder memberships; learned detector + Infomap). **a,** Reliability (excess AMI between adjacent windows) when the windows of 13 held-out Allen mice (25 sessions; not used to train either encoder) were truncated to their first 120, 240 or 480 image presentations. Shorter windows could not be analysed: at 60 presentations (20 per coupling layer) the circular-shift null of the coupling estimator is undefined. Infomap is scored only in windows in which it returned more than one group (10–12 mice). **b,** Percentage of windows in which a method returned a single group. **c,** Median time per window fit (one CPU core), including the encoder step for both learned methods. **d,** Reliability in random subsets of 30–240 neurons (98 Allen sessions, 52 mice; three draws per size, the same neurons in every window). **e,** Running coefficient (agreement change per s.d. of the running difference between windows, with log time gap as covariate) in the same subsets; negative values indicate reorganization with running. **f,** Stability between the two halves of each session in one-photon calcium imaging of nucleus accumbens neurons (24 mice; same coupling layers for every method; Infomap scored on the 64% of mouse-days with more than one group). Points and bars, means across mice; lines, 95% mouse-bootstrap CIs; filled markers in **a**,**d**,**e** and asterisks in **f**, different from multiplex Leiden (two-sided sign-flip tests across mice, Holm-adjusted over the four comparisons at each condition, $P < 0.05$). Abbreviations: AMI, adjusted mutual information; CI, confidence interval.

pairs. A single partition per window was obtained by maximizing the sum of modularity across the three layers with the Leiden algorithm [18, 19], taking the best of five random starts. Partitions of the same neurons were compared with adjusted mutual information [20]. The chance expectation was the mean over 200 permutations of the second partition’s labels within strata defined by probe and depth tertile on that probe; excess AMI was the observed value minus this expectation.

For the block analysis (Fig. 2), the first 960 eligible task flashes formed an early and a later task block of 480 flashes, and the replay of the later block’s flashes formed the replay block. For the reliability analysis (Fig. 2d), 240-flash blocks were fitted with three 80-flash layers. For the time analysis (Figs. 2e,f and 3d,e), all eligible task flashes were divided into consecutive 480-flash windows (nine per session) and the same flashes in replay into nine matched windows, each fitted with three 160-flash layers, with the neuron set fixed in the first task window. Window times were the centres of each window on the session clock.

#### Time, context and behavioural state models

Within each session, excess AMI of all pairs of windows was regressed on the logarithm of the time between window centres (minutes) and an indicator for pairs that crossed task and replay. The primary time-versus-context contrast compared the last task window with the first replay window against the first with the last task window, in sessions where the cross-context gap was shorter than the within-task gap. For the state test, per-window engagement was the rate of earned rewards and running speed the mean wheel speed, both from the session NWB files; the absolute differences between the two windows of a pair entered the model alongside log time and context. Coefficients were averaged within the mouse.

#### Firing-rate controls

For the firing-rate reference, neurons were assigned to tertiles of their mean firing rate in each window, and these partitions were compared between windows with the same excess AMI and shuffles as the communities. In the rate-adjusted model, the excess AMI of the rate-tertile partitions for the same pair of windows was added as a covariate. Because no rewards are earned during replay, the state model was also fitted to pairs of task windows only, without the context term; the context model was fitted to all pairs without behavioural terms. The same models were fitted for six further methods from the benchmark. For the familiar and novel comparison, sessions were split by the experience level of the image set in the Allen metadata.

For the rate-matched analysis, each neuron’s rate in a window was its mean count per bin, floored at half a spike over the window. For each pair of windows, neurons were ranked by the absolute log ratio of their rates in the two windows; the third with the smallest change and the third with the largest change were each scored with excess AMI, with labels and depth strata restricted to those neurons. The continuous rate-drift covariates were the Spearman correlation of log rates between the two windows and the median absolute log-rate ratio (in the rate-stable model, the median within the rate-stable third). These analyses used multiplex Leiden, Leiden, Infomap, spectral clustering and PCA with $k$-means.

#### Partner retention and group structure

For single-neuron analyses, partner retention of neuron $i$ between partitions $A$ and $B$ was $|A_{\mathrm{i}} \cap B_{\mathrm{i}} \setminus \{i\}|/|(A_{\mathrm{i}} \cup B_{\mathrm{i}}) \setminus \{i\}|$, where $A_{\mathrm{i}}$ and $B_{\mathrm{i}}$ are the groups containing $i$, minus the same quantity with the overlap replaced by its expectation under random relabelling, $(|A_{\mathrm{i}}| - 1)(|B_{\mathrm{i}}| - 1)/(N - 1)$. For each neuron, retention across pairs of windows in the same context was regressed on log time, the absolute difference in running speed and, in the discovery dataset, the absolute difference in engagement; the running coefficient was averaged within session and then within the mouse. Regions were taken from the Allen unit annotations and grouped into visual cortex, hippocampus (CA fields, dentate gyrus, subiculum and related areas), thalamus and midbrain. The rate slope of a neuron was the regression slope of its log rate on window running speed. For each pair of windows, ordered by running speed, the merge index was $H(\text{slow} \mid \text{fast}) - H(\text{fast} \mid \text{slow})$, each normalized by the logarithm of the number of groups in the partition being predicted; positive values mean that groups of the faster window each contain several groups of the slower one.

#### Arousal, performance and brain areas

Pupil area was the mean area of the fitted pupil ellipse in each window, from the eye-tracking data of the session NWB files. In the joint model of arousal and locomotion, the absolute differences in engagement, running speed and pupil area, and log time, were $z$-scored within session, with rate-order agreement as a covariate for all neurons and without it among the rate-stable third of neurons.

For performance, the reference window of each session was the task window with the highest hit rate; for every other task window, hit rate (fraction of go trials) was regressed on its excess AMI with the reference window, log time from it, its running speed and the rate-order agreement with it. Agreement, log time and running speed were z-scored within session, so the coefficient is the change in hit rate per standard deviation of agreement. In the

90-s and 3-min sub-windows, pupil area (z-scored) was added as a covariate. For the order in time, community change between consecutive task windows (−excess AMI) was correlated (Spearman) with the absolute change in hit rate over the same, the next and the previous transition.

For brain areas, the neurons of each window in visual cortex, hippocampus, thalamus and midbrain were used; area alignment was the AMI between community labels and area labels, and hippocampus–cortex mixing the fraction of hippocampal–visual cortical neuron pairs in the same group divided by $\sum_g n_g(n_g - 1)/(N(N - 1))$, the fraction expected for random pairs given the group sizes $n_g$ (sessions with at least 20 neurons in each). Each measure was regressed across windows of a session on running speed, engagement, pupil area (discovery dataset), window time and the log number of groups, all $z$-scored.

In the International Brain Laboratory (IBL) recordings, pupil diameter was the mean smoothed pupil diameter from the left-camera pose estimates and body movement the mean left-camera motion energy over each benchmark task window; 13 of 368 sessions had no pupil estimates. Wheel movement was not used, because it reports the choice. The model was that of the Allen Visual Behavior task with accuracy as engagement and body movement in place of running, in sessions with at least ten pairs of task windows.

#### Time course and temporal order

For the time-course and order analyses, each task window was divided into four consecutive sub-windows of 120 image presentations, coupling was estimated in three layers of 40 presentations with the main estimator, and communities were fitted with the hybrid method (all-data encoder) and with multiplex Leiden, with rate tertiles as the rate reference; the encoder was pretrained without behavioural information, so its training sessions were included. Reward rate, hit rate, running speed and pupil area (blinks removed) were computed for each sub-window. Excess AMI of all pairs of task sub-windows of a session was regressed on log time, the absolute differences in engagement, running speed and pupil area between the two sub-windows and between the sub-windows that preceded each of them, and rate-tertile agreement, with predictors $z$-scored within session; the difference in decay was $({\beta_{\text{earlier}}}^{\text{pupil}} - {\beta_{\text{current}}}^{\text{pupil}}) - ({\beta_{\text{earlier}}}^{\text{run}} - {\beta_{\text{current}}}^{\text{run}})$, negative when the pupil effect persists relative to the running effect. For the order analysis, community change between consecutive sub-windows (−excess AMI) was correlated (Spearman) with the absolute change in hit rate over the following and the preceding transition, and cross-lagged regressions predicted each change from the other at the previous transition, its own previous value and the changes in running speed and pupil area. For display (Fig. 3e), the sub-windows of a session were embedded by classical multidimensional scaling of the matrix of 1−AMI between all pairs of sub-windows, separately for multiplex Leiden and rate-tertile partitions; this visualization was not used for inference. After this first analysis, a second model was specified that used signed rather than absolute changes and adjusted for the current hit rate. The change in hit rate from sub-window k to k+1 was regressed on community change into k (−excess AMI with k−1), the hit rate in k and the changes in running speed, pupil area and rate-order agreement, with variables z-scored within session, session intercepts and inference by mouse-cluster bootstrap; the reverse model regressed community change into k+1 on the preceding change in hit rate with the same covariates. In an exploratory sensitivity analysis, the hit rate in k was instrumented by that in k−1.

#### Optotagged interneurons and stimulus decoding

For optotagging, the Allen sessions from Sst-IRES-Cre and Vip-IRES-Cre mice crossed with a channelrhodopsin reporter were used. Light levels were calibrated per session, and the 10-ms pulses at each session’s highest level (50 per session) were analysed. A neuron was tagged if its rate 1–9 ms after pulse onset was at least twice its rate in the 20 ms before onset and at least 10 Hz, and exceeded the baseline rate across pulses (one-sided Wilcoxon signed-rank test, $P < 0.01$). Prepared neurons were matched to the Allen unit table by probe and depth. Tagged and untagged neurons were compared on the running coefficient of partner retention, as a difference of session means averaged within mouse; untagged neurons within 100 $\mu$m of a tagged neuron on the same probe were compared with the remaining untagged neurons.

For decoding, for each ordered pair of task windows ($A$, $B$) of a session, the spike counts 0–300 ms after each image onset in window $B$ were averaged over the neurons of each multiplex Leiden community of window

$A$, and these community responses, $z$-scored within $B$, were used to decode image identity by multinomial logistic regression ($C = 1$; five-fold stratified cross-validation; images shown fewer than five times omitted). Excess accuracy was the accuracy minus the mean accuracy of 20 random relabellings of $A$'s partition with the same group sizes. Within session, excess accuracy was regressed on log time between windows, the absolute differences in engagement and running speed and the log number of groups in $A$, all standardized; coefficients were averaged within mouse.

#### Spike thinning, noise ceiling and prediction

For spike thinning, the rate of each neuron in each within-context window was its mean count per bin; each count was replaced by a binomial draw with probability equal to the neuron's lowest rate across those windows divided by its rate in the window, neurons whose lowest rate was below 0.1 Hz were removed from all windows of the session, and coupling, communities and agreement were recomputed with the benchmark settings. The state models were then fitted as in the main analysis (unstandardized) and in the joint model of engagement, running and pupil area ($z$-scored).

For the noise ceiling, every within-context window was split into its odd and even presentations, multiplex Leiden communities were fitted in each half (three layers each), the ceiling was the excess AMI between the two halves of a window, and between-window agreement at the same amount of data was the mean of the two cross-half comparisons of each pair of windows. The share of the ceiling-to-between gap removed by a state variable was $2|\beta|/(\text{ceiling} - \text{between})$, with $\beta$ the coefficient per standard deviation from the half-data model.

For prediction, the absolute difference in running speed, engagement or pupil area of each pair of task windows was predicted by linear regression from log time between the windows, rate-tertile agreement, the Spearman correlation of rates and the median absolute log-rate ratio (baseline), with or without community excess AMI (all variables $z$-scored within session), trained on all mice but one and evaluated on the held-out mouse; the gain was the difference in out-of-sample $R^2$, averaged over mice.

#### Held-out Allen mice

Held-out sessions were the Allen Visual Behavior Neuropixels sessions without abnormal activity, with at least one visual cortical area, not from pilot mice and from mice not in the main analysis, whose histology was flagged in the hippocampus, thalamus or midbrain (34 sessions, 25 mice; four sessions with flagged cortex were excluded). Units in the flagged structure were removed using the Allen region annotations; all other steps, including quality criteria, windows, methods and behaviour, were those of the main analysis. The two primary hypotheses (negative running and engagement coefficients in the rate-adjusted task model) were tested with exact or 10,000-draw sign-flip tests across mice with Holm correction. A comparison of running and still presentations at matched times was not feasible (Supplementary Note 8).

#### Generative rate-only model

For the generative rate-only model, the counts of neuron $i$ in each presentation and bin of window $w$ were drawn as Poisson with mean $m_{w,i}\exp(z_i - s_{ii}/2)$, where $m_{w,i}$ is the neuron's mean count in that window for the same image and bin, and $z \sim \mathcal{N}(0,S)$ is shared across neurons and independent across presentations and bins. $S$ was obtained by moment matching from the image-adjusted residual covariance $C$ and variance $V$: $S_{ij} = \log(1 + C_{ij}/\langle m_i m_j \rangle)$ and $S_{ii} = \log(1 + (V_i - \langle m_i \rangle)/\langle m_i^2 \rangle)$, with $|S_{ij}|$ bounded by $\sqrt{(S_{ii}S_{jj})}$ and approximated by its 20 strongest eigenmodes plus a private variance per neuron. In the rate-only model, $S$ was estimated once from all task windows of the session; in the full model, which served as a positive control, it was estimated in each window. On synthetic data with known structure and rates as in the Allen data (median 0.43 spikes per 100-ms bin), the generator reproduced the latent covariance and the residual correlations. One simulation per window was passed through the unchanged pipeline, and the state model without the rate covariate was fitted to observed and simulated agreement; the two prespecified hypotheses (observed minus rate-only coefficient negative for running and for engagement) were tested with 10,000-draw sign-flip tests across mice with Holm correction, and the full model was required to reproduce a negative running coefficient.

#### Additional datasets

International Brain Laboratory recordings [21] (368 sessions from 124 mice with at least 30 good units after spike sorting) were divided into windows of 87 consecutive task trials and two windows of passive grating presentations, with counts 0–500 ms after stimulus onset in 100-ms bins and conditions defined by stimulus side and contrast. Per-window behaviour was accuracy, the fraction of trials without a response and median reaction time. The Steinmetz et al. recordings [22] (30 sessions from 10 mice) were divided into windows of 90 consecutive task trials or passive presentations, with counts 0–500 ms after stimulus onset in 100-ms bins and conditions defined by the left–right contrast pair. Macaque recordings (12 sessions from 2 animals) were divided into windows of 300 trials aligned to target onset (0–600 ms), with conditions defined by target position. Navigation recordings (217 sessions from 12 mice) were divided into consecutive 1-s segments grouped into 4-min windows. Sleep recordings (15 sessions from 4 mice) were divided into 4-min windows of 1-s segments within wake or within non-REM sleep; REM sleep was excluded because it lasted about 2 min per session. Human recordings (19 sessions from 7 participants; 17 sessions from 14 participants) were divided into consecutive 1-s segments grouped into 2-min windows, with conditions defined by task stage. Sessions required at least 30 units active at 0.2 Hz in the first window.

Allen Visual Coding recordings [23] (sessions of the Brain Observatory stimulus set, which includes natural scenes) were divided into windows of 480 consecutive natural-scene flashes within each of the three natural-scene blocks, excluding flashes overlapping invalid intervals, with counts 0–250 ms after flash onset in 50-ms bins and conditions defined by the image; units met the same quality criteria as for the Visual Behavior data, and per-window running speed was the mean wheel speed.

OpenScope Vision2Hippocampus recordings (25 sessions from 25 mice; one file without units was not used) were divided into 1-s segments locked to the looped stimulus (60 frames from a frame whose index within the loop was a multiple of 60), with counts in ten 100-ms bins and conditions defined by the stimulus block and segment position within the loop; windows were 120 consecutive segments within a block or, for loops longer than 30 s, four complete loops, so that every condition repeated within a window; units met the Visual Coding quality criteria, segments overlapping invalid intervals were excluded, regions were those of each unit's peak channel and per-window running speed was the mean wheel speed.

For the navigation recordings, speed was computed from the tracked position (60 Hz; gaps interpolated, Gaussian smoothing with s.d. 0.2 s, speeds above 150 cm $s^{-1}$ removed) and averaged within each window, and spatial occupancy was the histogram of positions in 5-cm bins; the difference in occupancy between two windows was the total-variation distance of their histograms.

Visual Coding functional-connectivity recordings (26 sessions from 26 mice distinct from the natural-scenes release) used the repeated natural movie (30 s, 900 frames, 60 repeats in two blocks): each repeat was cut into 100 consecutive segments of nine frames (about 300 ms), with counts in six 50-ms bins from segment onset and conditions defined by segment position; windows were six consecutive repeats within a block (600 segments, about 3 min), excluding segments overlapping invalid intervals, with at least 50 neurons active at 0.2 Hz in the first window and per-window running speed and pupil area.

For the human working-memory recordings, per-window performance was the response accuracy and median probe-to-response time of trials whose probe fell in the window. Each window was fitted with three equal layers. Coupling was computed as for the Allen data, with circular shifts by whole trials or segments of at least 10 units.

#### Serotonin stimulation recordings

We used the public IBL-format recordings of Meijer et al. [2], in which SERT-Cre mice expressing channelrhodopsin in dorsal raphe serotonin neurons, and Cre-negative control mice, performed the IBL decision task while blocks of trials alternated between a high (0.75) and a low (0.25) probability of 25-Hz light stimulation.

Sessions were included if the probe insertions passed session quality control and histological alignment, the mouse was in the authors’ subject list and trial-wise stimulation was recorded (31 sessions from 10 SERT-Cre mice with confirmed expression, 18 sessions from 6 Cre-negative mice). Units were those labelled good in the latest revision of the IBL quality table, minus the units the authors identified as light artefacts. Stimulated and unstimulated task trials were kept in time order and divided separately into windows of 87 trials (three 29-trial layers), with counts 0–500 ms after stimulus onset in 100-ms bins and conditions defined by stimulus side and contrast; sessions required two windows of each kind and at least 30 units active at 0.2 Hz in the first window (18 sessions from 6 serotonin transporter Cre-driver (SERT-Cre) mice; 2 sessions from 1 Cre-negative mouse; most control sessions were short). In each session, excess AMI of all window pairs was regressed on log time (gaps below 1 min set to 1 min), an indicator for pairs of a stimulated and an unstimulated window, and rate-tertile agreement. The prespecified test was that the indicator is negative in SERT-Cre mice (exact one-sided sign-flip test over mice); a serotonin-specific effect additionally required a more negative indicator than in Cre-negative mice (permutation of group labels). Communities had to be reliable enough to interpret (median agreement between windows of the same kind at least 0.02; observed 0.094). Trial labels were checked against the laser pulses in the Neuropixels synchronization record, available for 16 of the 20 included sessions: every stimulated trial, and no unstimulated trial, contained a pulse train, which began at stimulus onset (median $-0.001$ s; 5th–95th percentiles $-0.02$ to 0.02 s) and ended about 40 ms after the response (median duration 0.40 s).

#### Auditory cortex and psilocybin recordings

Auditory cortex recordings were made during passive presentation of 25-ms tones of five frequencies about 0.8 s apart, in 30-min blocks separated by 5-min silent periods, with pupil diameter and running speed recorded throughout. Windows of 480 consecutive tones were formed within each block, with counts in seven 100-ms bins from tone onset and conditions defined by tone frequency, and coupling was computed as for the other additional datasets. Units carried no probe or depth information, so no pairs were excluded as neighbours and shuffles permuted labels across all neurons. Sessions required at least 50 units active at 0.2 Hz in the first window and four windows (10 of 15 sessions, 4 of 5 mice; 66–210 neurons). Excess AMI of all window pairs was regressed on log time, the absolute differences in running speed and pupil diameter ($z$-scored within session) and rate-tertile agreement, and on the same predictors without rate agreement among rate-stable neurons.

The psilocybin recordings (Allen Institute OpenScope; Sst-Cre;Ai32 mice) used the change-detection task of the Visual Behavior data. Each mouse was recorded on two consecutive days and injected with saline or psilocybin (as recorded in the session files) midway through the task. Of the 19 sessions from 10 mice in the release (Extended Data Table 1), one session with synchronization problems reported in the data release, the only session of its mouse, was excluded in advance, leaving 18 sessions from nine mice: seven mice with a saline and a psilocybin session and two mice with saline on both days. Units met the quality criteria of the Visual Behavior data (default quality control, not classified as noise, presence ratio $\geq 0.9$, amplitude cutoff $\leq 0.1$, ISI violation ratio $\leq 0.5$) and fired at least 0.2 Hz in the first window (1,550–2,310 neurons per session). Windows of 480 image presentations were formed from 120 s after the start of the task to 30 s before the injection (the last three whole windows) and from 120 s after the injection (the first three whole windows), and analysed exactly as the Allen Visual Behavior task windows. In each session, excess AMI of all window pairs was regressed on log time ($z$-scored), an indicator for pairs on opposite sides of the injection and rate-tertile agreement; the coefficient of the indicator was compared between the psilocybin and saline sessions of each mouse, with a mouse bootstrap interval and an exact sign-flip test. Secondary analyses used the rate-stable third of neurons as outcome, added the absolute differences in running speed, pupil area and earned reward rate, and repeated the test with the other benchmark methods.

To replicate the engagement effect, the saline sessions (12 sessions from 10 mice not in the Allen Visual Behavior data) were analysed with the Allen Visual Behavior task model, with crossing the injection as the context term: in each session, excess AMI of all window pairs was regressed on log time, crossing, the absolute differences in reward rate and running speed and rate-tertile agreement. One session without rewards and one without running data could not be fitted (10 sessions, 8 mice). The prespecified hypothesis was a negative engagement coefficient (mouse bootstrap interval and exact sign-flip test); running, the model without rate agreement, rate-stable neurons and spectral clustering were secondary.

#### Cross-validated synchrony

In each Vision2Hippocampus window, every presentation of a condition was assigned to one of two halves by the parity of its occurrence number, so that both halves contained the same stimuli. In each half, condition means were removed over the half, coupling was estimated in three layers as in the benchmark (minimum circular shift of the null, the smaller of 10 presentations and a quarter of a layer) and communities were fitted with multiplex Leiden and spectral clustering; co-fluctuation was the Pearson correlation of the condition-residual counts over all 100-ms bins of the half. For every pair of windows, oriented from the slower to the faster, the partitions of one half classed each valid neuron pair as retained (same group in both windows), lost (same group in the slower window only), gained (faster window only) or never, and the correlations of the other half gave the change $\Delta r = r_{\text{fast}} - r_{\text{slow}}$. The gain contrast was the mean $\Delta r$ of gained minus never pairs, the loss contrast that of lost minus retained pairs, and the synchrony index their difference; halves were then swapped and the two values averaged, classes with fewer than 50 pairs were skipped, and indices were averaged over window pairs within session and over sessions within mouse. The prespecified hypothesis was a positive synchrony index for multiplex Leiden. Split-half reliability was the excess AMI between the two halves’ partitions of a window, regressed within session on the window’s running speed. In a post hoc control, the running model was refitted with the split-half reliability of both windows, or with their mean running speed, as additional covariates.

#### Method benchmark

All methods received the three layer coupling matrices of each window and were fitted independently in every window. Graph methods used the 10% graph of the mean coupling across layers, except multiplex Leiden, which used the three layer graphs. Spectral clustering and non-negative matrix factorization used positive mean coupling as affinity and chose the number of groups by the eigengap (2–12). PCA (eight components of L2-normalized coupling profiles), Laplacian eigenmaps (eight components), UMAP [24] (three components, cosine metric, 15 neighbours) and t-SNE [25] (three components, perplexity 30) were followed by $k$-means with the number of clusters chosen by silhouette (2–12). CEBRA [26], usually applied to time points, was applied here to neurons: it learned an eight-dimensional embedding of each neuron’s coupling profile, with the same neuron in different layers as positive pairs, and the embedding was grouped by $k$-means with the number of clusters chosen by silhouette (2–12). The graph encoders, in contrast, output group memberships directly, without a separate clustering step. The graph encoder learned four soft groups with a self-supervised cross-layer objective. The pretrained encoder took as input for each neuron four node statistics and a random projection of its coupling profile to 32 dimensions, redrawn at every training step so that the model could not memorize neurons, followed by two rounds of message passing (64 hidden units) over the 10% positive graph of the mean of two layers and a softmax over 4 or 12 groups. It was trained to maximize the modularity of the held-out layer’s 10% positive graph, with a collapse penalty as in DMoN [27] (weight 0.1), using AdamW (learning rate $10^{-3}$, weight decay 0.01) for 15 epochs over the windows of the training sessions. Mice were split at random, 75% for training and 25% held out. On held-out windows the encoder was applied unchanged, fine-tuned for 100 steps on the window, or trained from random initialization for 100 steps on the window, and its partitions were scored exactly as for the other methods. A second encoder was pretrained with the same architecture, objective and number of gradient steps (19,980) on the windows of the Allen training sessions and of all sessions of the seven other benchmark datasets, sampled uniformly across sessions; the Visual Coding recordings were not used. In the hybrid, the 10% positive graph of the mean coupling used by Infomap was kept, each edge was weighted by the cosine similarity of the two neurons’ soft memberships from the frozen twelve-group encoder, and Infomap (five trials) was run on the weighted graph. For the short-window test, each held-out window was truncated to its first 240 or 120 image presentations, coupling was re-estimated in three equal layers with the same estimator and seeds, and the five graph and embedding methods with the highest benchmark ranks, the frozen encoders and the hybrids were fitted and scored as in the benchmark. ICA assemblies [28] were the Marchenko–Pastur significant components of condition-adjusted activity, with each neuron assigned to its largest-weight assembly. Reliability was the mean excess AMI of adjacent windows in the same context; gap-adjusted agreement was the excess AMI predicted by the within-session time model at the median between-window gap. Methods were ranked within each dataset on both and the ranks averaged. For the comparison with synaptic wiring, every method, together with the learned detector applied unchanged, was fitted in each six-minute MICrONS window from the three layer coupling matrices used for the communities, with the same seeds. Co-membership of each pair was the fraction of windows in which both neurons shared a group. The connected coefficient came from a linear model with presynaptic-neuron fixed effects, in-field and soma distance in 20 quantile bins and orientation and receptive-field differences in 10 bins (missing values as a separate bin); enrichment was this coefficient divided by the mean co-membership of unconnected pairs. Intervals and tests used 2,000 bootstrap resamples of presynaptic neurons, the same resamples for all methods, and differences from multiplex Leiden were Holm-adjusted across the other 13 methods.

#### Learned community detector

The encoder had the architecture of the pretrained encoder (12 groups) and was pretrained on the same 74 sessions from 39 Allen mice, with the same steps, seed and optimizer, but with a collapse-penalty weight of 1.0 instead of 0.1. For each window, its soft memberships were averaged over ten random projections of the input, and the most probable group of each neuron was used as the initial partition of multiplex Leiden, which was then optimized exactly as in the main analysis (unweighted 10% graphs of the three layers, five starts, best total modularity). Five candidates were compared on non-behavioural criteria: recovery of planted groups in simulated windows (400 neurons; 4 or 8 groups, in the manner of planted-partition benchmarks [29]; within-group coupling added to symmetric Gaussian noise at signal 0.1–1.0; 10 replicates; mean AMI with the planted partition over signals 0.2–1.0) and reliability (excess AMI of adjacent windows in the same context) in 20 sessions from the encoder’s training mice. A candidate was eligible if both were within 0.02 of multiplex Leiden, and the eligible candidate with the highest reliability was selected: the encoder initializing multiplex Leiden. The other candidates were the consensus partitions of the original and retrained encoders alone, multiplex Leiden or Leiden on graphs weighted by the similarity of encoder memberships, and multiplex Leiden initialized from the original encoder. The selected method was then applied once, unchanged, to the 25 passive-viewing sessions with hippocampus and scored with the model of that dataset (log time, crossing a block boundary, difference in running speed and rate-tertile agreement).

#### Statistics

Estimates were averaged across comparisons within session and then across sessions within subject, so that each subject contributed equally; neurons, pairs and windows were not treated as independent observations. Values in the text are subject means with 95% confidence intervals from 10,000 bootstrap resamples of subjects. $P$ values are from exact or 10,000-draw sign-flip tests across subjects, with Holm correction where two primary hypotheses were tested together. Confirmatory analyses were specified in written plans before the corresponding data were analysed (Supplementary Table 1); analyses added afterwards, including the firing-rate covariate, are labelled exploratory or post hoc.

**Supplementary Table 1 | Confirmatory tests and outcomes.** Each hypothesis and its decision rule were specified before the corresponding data were analysed. Estimates are coefficients from within-session models with rate-order agreement as a covariate unless stated, averaged over mice, with 95% mouse-bootstrap intervals; Mice gives the number with a coefficient in the predicted direction.

| Hypothesis | Cohort | Estimate | Mice | $P$ | Outcome |
|---|---|---|---|---|---|
| Agreement falls with the difference in running | Discovery dataset (without rate covariate) | −0.007 (−0.013 to −0.003) | 48/52 | – | Supported |
| Agreement falls with the difference in engagement | Discovery dataset (without rate covariate) | −0.009 (−0.014 to −0.004) | – | – | Supported |
| Observed running effect exceeds rate-only simulation | Discovery dataset | −0.006 (−0.013 to −0.002) | 44/52 | <0.001[a] | Supported |
| Observed engagement effect exceeds rate-only simulation | Discovery dataset | −0.015 (−0.022 to −0.008) | – | <0.001[a] | Supported |
| Running and engagement effects in new mice | Held-out mice | running −0.003 (−0.008 to 0.003); engagement −0.006 (−0.013 to 0.002) | 21/25 | 0.34[a] | Not supported |
| Running effect in an independent dataset | Visual Coding natural movie | −0.012 (−0.021 to −0.004) | 24/26 | 0.006 | Supported |
| Running effect with hippocampus recorded | Vision2Hippocampus | −0.021 (−0.036 to −0.010) | 25/25 | <0.001 | Supported |
| Larger partner loss in hippocampus than visual cortex | Vision2Hippocampus | −0.011 (−0.025 to −0.003) | 20/24 | 0.003 | Supported |
| Running effect in freely moving mice | Navigation | −0.0032 (−0.0053 to −0.0011) | 9/12 | 0.019 | Supported[b] |
| Engagement effect in independent mice | Saline sessions | +0.012 (0.002 to 0.024) | 2/8 | 0.055 | Not supported |
| Psilocybin reorganizes communities more than saline | Psilocybin study | −0.061 (−0.179 to 0.056) | 4/7 | – | Not supported |
| Serotonin stimulation reorganizes communities | IBL serotonin, SERT-Cre | −0.014 (−0.028 to 0.002) | 4/6 | 0.094[c] | Not supported |
| Communities follow running ($D_1$) | Vision2Hippocampus | −0.001 (−0.005 to 0.002) | – | 1.0[a] | Not supported |
| Running leads community change ($D_2$) | Vision2Hippocampus | −0.014 (−0.075 to 0.048) | – | 1.0[a] | Not supported |
| Partner changes confirmed in held-out spikes | Vision2Hippocampus | +0.015 (0.012 to 0.018) | 25/25 | <0.001 | Supported |
| Running versus still at matched times | Allen Visual Behavior task | – | – | – | Not evaluable[d] |

[a]Holm-adjusted over the two hypotheses of the test. [b]Not robust to spectral clustering or to the difference in spatial occupancy (Supplementary Note 3). [c]Exact one-sided. [d]Too few still presentations (Supplementary Note 8). Running coefficients are per cm $s^{-1}$ and engagement coefficients per reward $min^{-1}$; $D_1$ and $D_2$ are per standard deviation.

**Supplementary Table 2 | Method benchmark ranks.** Rank of each method within each dataset, the mean of its ranks for reliability (agreement between adjacent windows) and for gap-adjusted agreement between distant windows (1, most reproducible), and the mean across datasets. Infomap returned a single group in nearly all Steinmetz windows and was not ranked there. With the two triangle methods added (Supplementary Note 2), triangle multiplex Leiden and triangle spectral clustering had mean ranks of 7.2 and 7.8 among 15 methods.

| Method | Allen | IBL | Steinmetz | Navigation | Sleep | Macaque | Human 1 | Human 2 | Mean |
|---|---|---|---|---|---|---|---|---|---|
| PCA + $k$-means | 6.5 | 5.5 | 3.5 | 1.0 | 2.0 | 3.0 | 2.0 | 2.5 | 3.2 |
| Infomap | 1.5 | 1.0 | – | 2.0 | 2.5 | 2.0 | 8.0 | 6.0 | 3.3 |
| Spectral clustering | 3.5 | 4.5 | 4.0 | 3.0 | 9.0 | 1.0 | 1.0 | 1.0 | 3.4 |
| Leiden | 4.5 | 4.0 | 3.0 | 6.0 | 4.5 | 6.0 | 6.5 | 5.5 | 5.0 |
| UMAP + $k$-means | 6.0 | 5.0 | 7.0 | 4.0 | 2.0 | 9.5 | 3.0 | 4.0 | 5.1 |
| Multiplex Leiden | 4.5 | 6.5 | 4.5 | 5.0 | 6.5 | 5.0 | 8.5 | 9.0 | 6.2 |
| Louvain | 6.0 | 5.0 | 5.5 | 7.0 | 6.0 | 8.0 | 7.5 | 6.5 | 6.4 |
| NMF | 5.5 | 7.5 | 5.5 | 12.0 | 13.0 | 7.0 | 10.0 | 2.5 | 7.9 |
| Laplacian eigenmaps + $k$-means | 7.5 | 6.5 | 6.5 | 8.0 | 11.0 | 4.0 | 12.0 | 9.0 | 8.1 |
| CEBRA + $k$-means | 10.5 | 9.5 | 7.5 | 9.0 | 5.0 | 9.5 | 10.5 | 11.5 | 9.1 |
| ICA assemblies | 12.0 | 11.0 | 8.5 | 10.5 | 8.0 | 11.0 | 4.0 | 9.0 | 9.2 |
| Graph encoder | 13.0 | 12.5 | 11.5 | 13.0 | 11.5 | 12.0 | 5.0 | 11.5 | 11.2 |
| t-SNE + $k$-means | 10.0 | 12.5 | 11.0 | 10.5 | 10.0 | 13.0 | 13.0 | 13.0 | 11.6 |

**Supplementary Table 3 | Selection of the learned community detector.** Recovery of planted groups (mean AMI with the planted partition over signals 0.2–1.0, 4 and 8 groups, 10 simulations each) and reliability (excess AMI of adjacent windows, mean over 19 mice) of the candidates and of multiplex Leiden. Eligible: both within 0.02 of multiplex Leiden.

| Method | Recovery | Reliability | Eligible |
|---|---|---|---|
| Multiplex Leiden (reference) | 0.571 | 0.332 | – |
| Retrained encoder (R1) + multiplex Leiden, selected | 0.562 | 0.332 | yes |
| Retrained encoder (R2) + multiplex Leiden | 0.563 | 0.331 | yes |
| Original encoder + multiplex Leiden | 0.506 | 0.327 | no |
| Retrained encoder R1 alone | 0.300 | 0.317 | no |
| Retrained encoder R2 alone | 0.281 | 0.331 | no |

Weighted-graph combinations with the original encoder (first round, separate simulations): recovery 0.43–0.51 against 0.55 for multiplex Leiden; reliability 0.34–0.38 against 0.33.

**Supplementary Table 4 | Public neurophysiological datasets included in the study.** Publicly available neuronal recordings used to investigate functional community organization across species and experimental conditions. Dataset identifiers refer to the Distributed Archives for Neurophysiology Data Integration (DANDI), unless otherwise indicated. IBL, International Brain Laboratory. Details of dataset selection and preprocessing are provided in the Supplementary Note 38.

| Dataset | Repository and accession |
| --- | --- |
| Allen Brain Observatory Visual Behavior Neuropixels | DANDI: 000713 |
| International Brain Laboratory brain-wide map | IBL public data |
| Steinmetz et al. visual decision-making recordings | DANDI: 000017 |
| Allen Visual Coding Neuropixels (natural scenes) | DANDI: 000021 |
| Allen Visual Coding functional connectivity recordings | DANDI: 000022 |
| OpenScope Vision2Hippocampus recordings | DANDI: 000690 |
| Mouse spatial navigation recordings | DANDI: 001701 |
| Mouse sleep recordings | DANDI: 001695 |
| Macaque premotor cortex recordings | DANDI: 000121 |
| Human medial temporal lobe recordings | DANDI: 000574 |
| Human working-memory recordings | DANDI: 000673 |
| Mouse auditory cortex recordings | DANDI: 000986 |
| OpenScope psilocybin recordings | DANDI: 001417 |
| Serotonergic stimulation recordings | IBL public data |

**Supplementary Table 5 | Properties of every grouping method in the discovery dataset.** Means over 52 mice (22 Sst-Cre mice for the SST column). Groups, mean number of groups per window; area, depth and image, AMI with brain area, depth tertile within probe and preferred image; tuning, excess AMI with response clusters of the same window; running, change in agreement per standard deviation of running difference relative to the method's mean agreement (%); reliability, excess AMI between adjacent same-context windows; SST, excess AMI with the SST tag. Per-mouse values, confidence intervals and Holm-adjusted tests against multiplex Leiden are in Supplementary Data 1 (section 17). [*]Number of clusters matched to the communities of each window; area, depth and image from the paired comparison in Fig. 1g.

| Method | Groups | Area | Depth | Image | Tuning | Running | Reliability | SST |
| --- | --- | --- | --- | --- | --- | --- | --- | --- |
| Multiplex Leiden | 3.9 | 0.165 | 0.098 | 0.028 | 0.058 | −2.1 | 0.326 | 0.0031 |
| Learned detector | 3.8 | 0.160 | 0.096 | 0.028 | 0.057 | −2.1 | 0.322 | 0.0027 |
| Leiden | 4.1 | 0.183 | 0.107 | 0.028 | 0.058 | −1.9 | 0.325 | 0.0034 |
| Louvain | 4.3 | 0.178 | 0.105 | 0.028 | 0.057 | −1.8 | 0.311 | 0.0036 |
| Infomap | 4.4 | 0.151 | 0.080 | 0.025 | 0.045 | −0.4 | 0.361 | 0.0038 |
| Spectral | 2.3 | 0.077 | 0.042 | 0.023 | 0.038 | −3.2 | 0.370 | 0.0028 |
| NMF | 2.3 | 0.074 | 0.042 | 0.023 | 0.037 | −3.2 | 0.356 | 0.0021 |
| Laplacian eigenmaps | 6.6 | 0.160 | 0.079 | 0.025 | 0.044 | −1.3 | 0.279 | 0.0119 |
| PCA | 2.2 | 0.043 | 0.028 | 0.022 | 0.034 | −3.4 | 0.355 | 0.0012 |
| UMAP | 2.7 | 0.102 | 0.055 | 0.022 | 0.040 | −2.3 | 0.329 | 0.0024 |
| t-SNE | 2.5 | 0.088 | 0.052 | 0.021 | 0.039 | −3.3 | 0.296 | 0.0017 |
| CEBRA | 4.5 | 0.105 | 0.066 | 0.025 | 0.050 | −2.2 | 0.275 | 0.0029 |
| Graph encoder, per window | 4.0 | 0.083 | 0.050 | 0.019 | 0.036 | −2.0 | 0.107 | 0.0039 |
| ICA assemblies | 34.4 | 0.157 | 0.089 | 0.036 | 0.044 | −1.1 | 0.165 | 0.0068 |
| Response clusters[*] | 3.9 | 0.074 | 0.042 | 0.164 | – | −0.9 | 0.193 | 0.0018 |

**Supplementary Table 6 | Co-membership of synaptically connected neurons for every grouping method (MICrONS).** One mouse, 72 imaging fields, 2,509,133 pairs of which 30,542 connected, 1,397 presynaptic neurons with proofread axons. Groups, mean number per six-minute window; excess, connected coefficient on co-membership (fraction of windows in which the pair shares a group) beyond in-field and soma distance, orientation and receptive-field differences, with presynaptic-neuron fixed effects; chance, mean co-membership of unconnected pairs; enrichment, excess divided by chance. Intervals are 95% bootstrap intervals over presynaptic neurons; $P$, difference in enrichment from multiplex Leiden, Holm-adjusted across 13 methods.

| Method | Groups | Excess | Chance | Enrichment | $P$ |
|---|---:|---:|---:|---:|---:|
| Multiplex Leiden | 4.9 | 0.0180 (0.0120–0.0243) | 0.301 | 0.060 (0.040–0.081) | – |
| Learned detector | 3.5 | 0.0173 (0.0112–0.0236) | 0.303 | 0.057 (0.037–0.078) | 0.26 |
| Leiden | 5.4 | 0.0193 (0.0137–0.0249) | 0.270 | 0.071 (0.051–0.092) | <0.001 |
| Louvain | 5.6 | 0.0187 (0.0134–0.0242) | 0.261 | 0.071 (0.051–0.092) | <0.001 |
| Infomap | 1.6 | 0.0057 (0.0029–0.0087) | 0.981 | 0.006 (0.003–0.009) | <0.001 |
| Spectral | 2.5 | 0.0109 (0.0065–0.0156) | 0.528 | 0.021 (0.012–0.030) | <0.001 |
| NMF | 2.5 | 0.0068 (0.0025–0.0112) | 0.538 | 0.013 (0.005–0.021) | <0.001 |
| Laplacian eigenmaps | 8.9 | 0.0182 (0.0148–0.0217) | 0.163 | 0.112 (0.090–0.133) | <0.001 |
| PCA | 2.9 | 0.0107 (0.0057–0.0160) | 0.471 | 0.023 (0.012–0.034) | <0.001 |
| UMAP | 3.1 | 0.0131 (0.0087–0.0177) | 0.469 | 0.028 (0.019–0.038) | <0.001 |
| t-SNE | 3.2 | 0.0132 (0.0083–0.0183) | 0.393 | 0.034 (0.021–0.047) | <0.001 |
| CEBRA | 3.8 | 0.0138 (0.0089–0.0188) | 0.271 | 0.051 (0.033–0.069) | 0.20 |
| Graph encoder, per window | 4.0 | 0.0164 (0.0128–0.0200) | 0.303 | 0.054 (0.042–0.066) | 0.47 |
| ICA assemblies | 57.4 | 0.0036 (0.0031–0.0042) | 0.016 | 0.227 (0.191–0.261) | <0.001 |

**Supplementary Table 7 | Descriptive graph measures of the coupling networks in ten datasets.** Medians across subjects of subject-mean values per window (multiplex Leiden communities, 10% graph density); interquartile ranges are given in Supplementary Data 1 (sheet 23a), with values by context (sheet 23e) and, for Visual Coding, by running state (sheet 23d). Groups, communities per window; segregation, system segregation; participation, mean participation coefficient; between, fraction of links between communities. MTL, medial temporal lobe.

| Dataset | Subjects | Windows | Groups | Modularity | Segregation | Participation | Between |
|---|---:|---:|---:|---:|---:|---:|---:|
| Allen Visual Behavior | 52 | 1782 | 3.86 | 0.25 | 1.51 | 0.575 | 0.455 |
| Auditory cortex | 4 | 117 | 4.96 | 0.369 | 1.45 | 0.456 | 0.375 |
| Allen Visual Coding | 31 | 463 | 4.17 | 0.166 | 1.57 | 0.628 | 0.535 |
| Macaque premotor cortex | 2 | 172 | 3.98 | 0.369 | 1.52 | 0.372 | 0.292 |
| Human MTL (task 1) | 7 | 79 | 4.28 | 0.283 | 2.83 | 0.46 | 0.448 |
| Human MTL (task 2) | 14 | 192 | 4.57 | 0.265 | 1.72 | 0.424 | 0.485 |
| Wakefulness and sleep | 4 | 760 | 4.63 | 0.257 | 1.52 | 0.552 | 0.472 |
| Mouse navigation | 12 | 1220 | 4.99 | 0.262 | 1.39 | 0.604 | 0.51 |
| IBL brain-wide | 124 | 3257 | 8.1 | 0.23 | 1.58 | 0.563 | 0.507 |
| Steinmetz et al. | 10 | 105 | 18.2 | 0.118 | 1.61 | 0.681 | 0.611 |

### Supplementary References


[1] Austin R. Benson, David F. Gleich, and Jure Leskovec. Higher-order organization of complex networks. *Science*, 353:163–166, 2016.

[2] Guido T. Meijer et al. Serotonin modulates neural dynamics in a subspace orthogonal to the choice space. Preprint at bioRxiv, 2025.

[3] Stephane Bugeon, Joshua Duffield, Mario Dipoppa, Anne Ritoux, Isabelle Prankerd, Dimitris Nicoloutsopoulos, David Orme, Maxwell Shinn, Han Peng, Hamish Forrest, Aiste Viduolyte, Charu Bai Reddy, Yoh Isogai, Matteo Carandini, and Kenneth D. Harris. A transcriptomic axis predicts state modulation of cortical interneurons. *Nature*, 607:330–338, 2022.

[4] Cameron Condylis, Abed Ghanbari, Nikita Manjrekar, et al. Dense functional and molecular readout of a circuit hub in sensory cortex. *Science*, 375:eabl5981, 2022.

[5] Micaela Y. Chan, Denise C. Park, Neil K. Savalia, Steven E. Petersen, and Gagan S. Wig. Decreased segregation of brain systems across the healthy adult lifespan. *Proceedings of the National Academy of Sciences*, 111(46):E4997–E5006, 2014.

[6] Cristopher M. Niell and Michael P. Stryker. Modulation of visual responses by behavioral state in mouse visual cortex. *Neuron*, 65:472–479, 2010.

[7] Martin Vinck, Renata Batista-Brito, Ulf Knoblich, and Jessica A. Cardin. Arousal and locomotion make distinct contributions to cortical activity patterns and visual encoding. *Neuron*, 86:740–754, 2015.

[8] Daniel B. Rubin, Stephen D. Van Hooser, and Kenneth D. Miller. The stabilized supralinear network: a unifying circuit motif underlying multi-input integration in sensory cortex. *Neuron*, 85:402–417, 2015.

[9] Carsten K. Pfeffer, Mingshan Xue, Miao He, Z. Josh Huang, and Massimo Scanziani. Inhibition of inhibition in visual cortex: the logic of connections between molecularly distinct interneurons. *Nature Neuroscience*, 16:1068–1076, 2013.

[10] Carina Soares-Cunha and Ana João Rodrigues. Appetitive conditioning – days 1 to 3, 2024.

[11] Mark E. J. Newman. Modularity and community structure in networks. *Proceedings of the National Academy of Sciences USA*, 103:8577–8582, 2006.

[12] Duncan J. Watts and Steven H. Strogatz. Collective dynamics of ‘small-world’ networks. *Nature*, 393:440–442, 1998.

[13] Mark D. Humphries. Spike-train communities: finding groups of similar spike trains. *Journal of Neuroscience*, 31:2321–2336, 2011.

[14] Albert-László Barabási and Réka Albert. Emergence of scaling in random networks. *Science*, 286:509–512, 1999.

[15] Mikail Rubinov and Olaf Sporns. Complex network measures of brain connectivity: uses and interpretations. *NeuroImage*, 52:1059–1069, 2010.

[16] MICrONS Consortium. Functional connectomics spanning multiple areas of mouse visual cortex. *Nature*, 640:435–447, 2025.

[17] Corbett Bennett, Samuel D. Gale, Greggory Heller, Tamina K. Ramirez, Hannah Belski, Alex Piet, Omid Zobeiri, Adam Amster, Anton Arkhipov, Alex Cahoon, Shiella Caldejon, Mikayla Carlson, Linzy Casal, Scott F. Daniel, Colin Farrell, Marina Garrett, Ryan Gillis, Conor Grasso, Ben J. Hardcastle, Ross Hytnen, Tye Johnson, Peter Ledochowitsch, Quinn L’Heureux, Dana Mastrovito, Ethan G. McBride, Stefan Mihalas, Chris Mochizuki, Christopher B. Morrison, Chelsea Nayan, Nhan-Kiet Ngo, Kat North, Douglas R. Ollerenshaw, Ben Ouellette, Paul Rhoads, Kara Ronellenfitch, Martin Schroedter, Joshua H.

Siegle, Cliff Slaughterbeck, David Sullivan, Jackie Swapp, Michael Taormina, Wayne Wakeman, Xana Waughman, Allison Williford, John W. Phillips, Peter A. Groblewski, Séverine Durand, Christof Koch, and Shawn R. Olsen. Map of spiking activity underlying change detection in the mouse visual system. *Cell*, 189(15):4775–4791.e13, 2026.

[18] Vincent A. Traag, Ludo Waltman, and Nees Jan van Eck. From Louvain to Leiden: guaranteeing well-connected communities. *Scientific Reports*, 9:5233, 2019.

[19] Peter J. Mucha, Thomas Richardson, Kevin Macon, Mason A. Porter, and Jukka-Pekka Onnela. Community structure in time-dependent, multiscale, and multiplex networks. *Science*, 328:876–878, 2010.

[20] Nguyen Xuan Vinh, Julien Epps, and James Bailey. Information theoretic measures for clusterings comparison: variants, properties, normalization and correction for chance. *Journal of Machine Learning Research*, 11:2837–2854, 2010.

[21] International Brain Laboratory. A brain-wide map of neural activity during complex behaviour. *Nature*, 645(8079):177–191, 2025.

[22] Nicholas A. Steinmetz, Peter Zatka-Haas, Matteo Carandini, and Kenneth D. Harris. Distributed coding of choice, action and engagement across the mouse brain. *Nature*, 576:266–273, 2019.

[23] Joshua H. Siegle et al. Survey of spiking in the mouse visual system reveals functional hierarchy. *Nature*, 592:86–92, 2021.

[24] Leland McInnes, John Healy, and James Melville. UMAP: uniform manifold approximation and projection for dimension reduction. Preprint at arXiv:1802.03426, 2018.

[25] Laurens van der Maaten and Geoffrey Hinton. Visualizing data using t-SNE. *Journal of Machine Learning Research*, 9:2579–2605, 2008.

[26] Steffen Schneider, Jin Hwa Lee, and Mackenzie Weygandt Mathis. Learnable latent embeddings for joint behavioural and neural analysis. *Nature*, 617:360–368, 2023.

[27] Anton Tsitsulin, John Palowitch, Bryan Perozzi, and Emmanuel Müller. Graph clustering with graph neural networks. *Journal of Machine Learning Research*, 24:1–21, 2023.

[28] Vítor Lopes-dos Santos, Sidarta Ribeiro, and Adriano B. L. Tort. Detecting cell assemblies in large neuronal populations. *Journal of Neuroscience Methods*, 220:149–166, 2013.

[29] Andrea Lancichinetti, Santo Fortunato, and Filippo Radicchi. Benchmark graphs for testing community detection algorithms. *Physical Review E*, 78:046110, 2008.
